# Modeling a familial psychosis-associated RBM12 truncation reveals neonatal synaptic RNA dysregulation converging with schizophrenia polygenic risk

**DOI:** 10.64898/2026.12.28.776850

**Authors:** Ryu Enoki, Hirotaka Shoji, Hongyue Jiang, Wen-Chi Leu, Zhen Jie Low, Wen Xing Lee, Masatake Araki, Kimi Araki, Hong-Wen Tang, Tsuyoshi Miyakawa, Jun Nishiyama

## Abstract

Schizophrenia and related psychoses are highly heritable yet often emerge in early adulthood, suggesting that genetic risk confers a developmental vulnerability. Although exceptionally rare in psychosis, large pedigrees with a co-segregating variant shared by affected and unaffected relatives offer a unique opportunity to dissect the biological basis of this vulnerability. C-terminal truncating variants in *RBM12*, encoding a nuclear RNA-binding protein, segregate with psychosis in Icelandic and Finnish families. However, it is unknown whether, and how, this truncation affects RBM12 function in the brain. Here, we introduce the Icelandic truncation and a null allele into mouse *Rbm12*. Both homozygous mutants exhibit severe perinatal lethality, showing postnatal viability requires the RBM12 C-terminus. In vivo eCLIP of neonatal brain shows RBM12 binds synaptic transcripts preferentially at 5′UTRs and near splice sites, with fewer peaks detected for truncated RBM12. Patient-matched heterozygotes show RNA-processing defects at birth and a downregulated synaptic program converging with schizophrenia polygenic risk beyond general synaptic risk. Dendritic and spine deficits appear in young adulthood, and unlike full-length RBM12, truncated RBM12 fails to rescue synaptic plasticity defects in RBM12-depleted neurons. Despite largely preserved baseline behavior, selective abnormalities emerge under social and pharmacological challenge. Together, these findings establish a patient-matched model of a familial psychosis allele, revealing neonatal synaptic RNA dysregulation preceding adult, context-dependent vulnerability.

## Introduction

Schizophrenia and related psychotic disorders are severe psychiatric conditions that impose a substantial global burden of disease.^1^ These disorders are highly heritable, yet concordance between monozygotic twins is incomplete, showing that genetic susceptibility does not invariably lead to illness.^2^ A germline risk allele is present throughout development, whereas psychosis typically emerges in late adolescence or early adulthood.^3–5^ The allele’s effects on the developing brain may therefore manifest not directly as illness, but as an underlying biological vulnerability to psychosis. Because the developing human brain before symptom onset is inaccessible to direct molecular and cellular analysis and postmortem brain tissue is confounded by chronic illness and long-term medication, defining in vivo how a specific risk allele establishes this early vulnerability provides a critical foundation for understanding the biological mechanisms of these disorders.^6,7^

Recent large-scale genetic studies of schizophrenia have identified numerous common risk loci of individually small effect.^8–11^ Rare variants of larger effect have also implicated schizophrenia risk genes,^1^^2,13^ providing defined genetic perturbations whose biological consequences can be examined experimentally.^14–17^ However, because such population-based studies compare unrelated cases and controls to map common loci or aggregate rare variants within genes, they primarily establish locus- or gene-level associations with clinical diagnosis rather than revealing how a specific variant acts across affected and unaffected carriers.^11,12,18^ Extended families in which a specific variant co-segregates with psychosis remain extremely rare.^19,20^ Nevertheless, such families complement case–control association studies by allowing a specific allele to be traced across generations and by enabling its causal contribution to illness to be evaluated through co-segregation.^18^ Moreover, examining carriers irrespective of diagnosis may reveal the biological vulnerability conferred by the allele, even in the absence of overt illness.^21^

Truncating variants in *RBM12*, which encodes nuclear RNA-binding motif protein 12, segregate with psychosis in a large Icelandic kindred (c.2377G>T) and an unrelated Finnish family (c.2532delT).^22^ Unlike familial chromosomal translocations linked to broader psychiatric pleiotropy,^19^ every affected carrier in the Icelandic kindred received a diagnosis within the psychosis category, comprising schizophrenia, schizoaffective disorder and psychotic bipolar disorder. This clinically recognized grouping is supported by the partly shared familial and genetic liability of these diagnoses.^23^ Similarly, in the Finnish family, all carriers of the truncation had a psychotic disorder. These two variants are distinct but closely located, and both are predicted to remove the C-terminal region containing the third RNA-recognition motif (RRM3) while retaining RRM1 and RRM2. Consistent with the predicted effect of the variant, a truncated RBM12 protein was detected in lymphoblastoid cells from carriers of the Icelandic variant. Importantly, Icelandic carriers without psychosis also showed psychiatric and neuropsychological profiles resembling those of individuals with schizophrenia,^22^ providing a clinical rationale for investigating the biological vulnerability conferred by the allele beyond diagnostic status. Although these familial truncations are exceptionally rare, investigating their molecular consequences may provide insight into RNA-regulatory mechanisms relevant to the broader genetic architecture of schizophrenia.

At the molecular level, recent genetic studies of schizophrenia implicate both synaptic proteins and nuclear regulators of gene expression.^10,12,24^ Large-scale postmortem studies identify disease-associated alterations in transcript isoform expression in sporadic schizophrenia,^25–27^ and genetic variants affecting splicing and isoform expression in the human brain are enriched among schizophrenia risk loci.^28–30^ Together with the widely reported synaptic abnormalities in the disorder,^31^ these findings suggest that nuclear RNA-processing factors offer a candidate mechanism linking nuclear gene regulation to synaptic pathology. In vitro studies in non-neuronal human cells have implicated RBM12 in RNA binding, mRNA stabilization and alternative splicing.^32,33^ However, it remains unknown whether, and how, the familial truncation alters the RNA-regulatory function of RBM12 in the brain.

Here, we generated two targeted mouse lines at the endogenous *Rbm12* locus, one carrying the orthologous Icelandic truncation (*Rbm12*^G857X^) and the other a matched null allele, to distinguish C-terminal truncation from complete RBM12 loss and provide a homozygous reference frame for detecting subtle heterozygous changes. Integrating in vivo enhanced crosslinking and immunoprecipitation (eCLIP), neonatal transcriptomic and splicing analyses, neuronal imaging, behavioral phenotyping and human genetic analyses, we show that the RBM12 C-terminus is required for postnatal viability, normal neonatal synaptic RNA regulation and structural synaptic plasticity. In patient-matched heterozygotes, a downregulated synaptic RNA program at birth converges with schizophrenia polygenic risk beyond generic synaptic enrichment, whereas dendritic and spine deficits emerge in young adulthood alongside selective, challenge-sensitive behavioral abnormalities in adult mice. Together, these findings link a rare, psychosis-segregating nuclear RNA-binding protein mutation to an early, schizophrenia-aligned synaptic RNA-regulatory vulnerability with age- and context-dependent manifestations.

## Results

### The psychosis-associated *RBM12* truncation impairs postnatal viability and alters adult behavior in vivo

Human and mouse RBM12 share 87% amino acid identity, with highly conserved RRMs, and in both species the entire coding sequence lies in the last exon (Supplementary Fig. 1a–e). Using CRISPR–Cas9 in C57BL/6N mice, we introduced the nonsense mutation corresponding to the Icelandic truncation (human c.2377G>T, p.Gly793*; mouse *Rbm12* c.2569G>T, G857X), creating the familial truncation allele (hereafter ΔC; Fig. 1a). We also deleted the entire coding sequence in exon 3, the sole coding exon of mouse *Rbm12*, to create a null allele (Fig. 1a). Genotyping and Sanger sequencing confirmed both alleles (Supplementary Fig. 1f). Because the ΔC stop codon (p.Gly857*) lies in this single coding exon, the mutant mRNA is predicted to escape nonsense-mediated decay, as reported for the human variant.^22^ Western blotting confirmed the complete absence of RBM12 protein in the brains of homozygous null mice (homo KO, *Rbm12*^−/−^; Fig. 1b). Importantly, heterozygous ΔC mice (het ΔC, *Rbm12*^G857X/+^) expressed the predicted truncated RBM12-ΔC protein, as observed in human carriers,^22^ alongside full-length RBM12 at a comparable level (Fig. 1b). Thus, het ΔC mice reproduce the heterozygous genotype of patients and provide a patient-matched model for investigating the consequences of the familial truncation.

**Figure 1.**
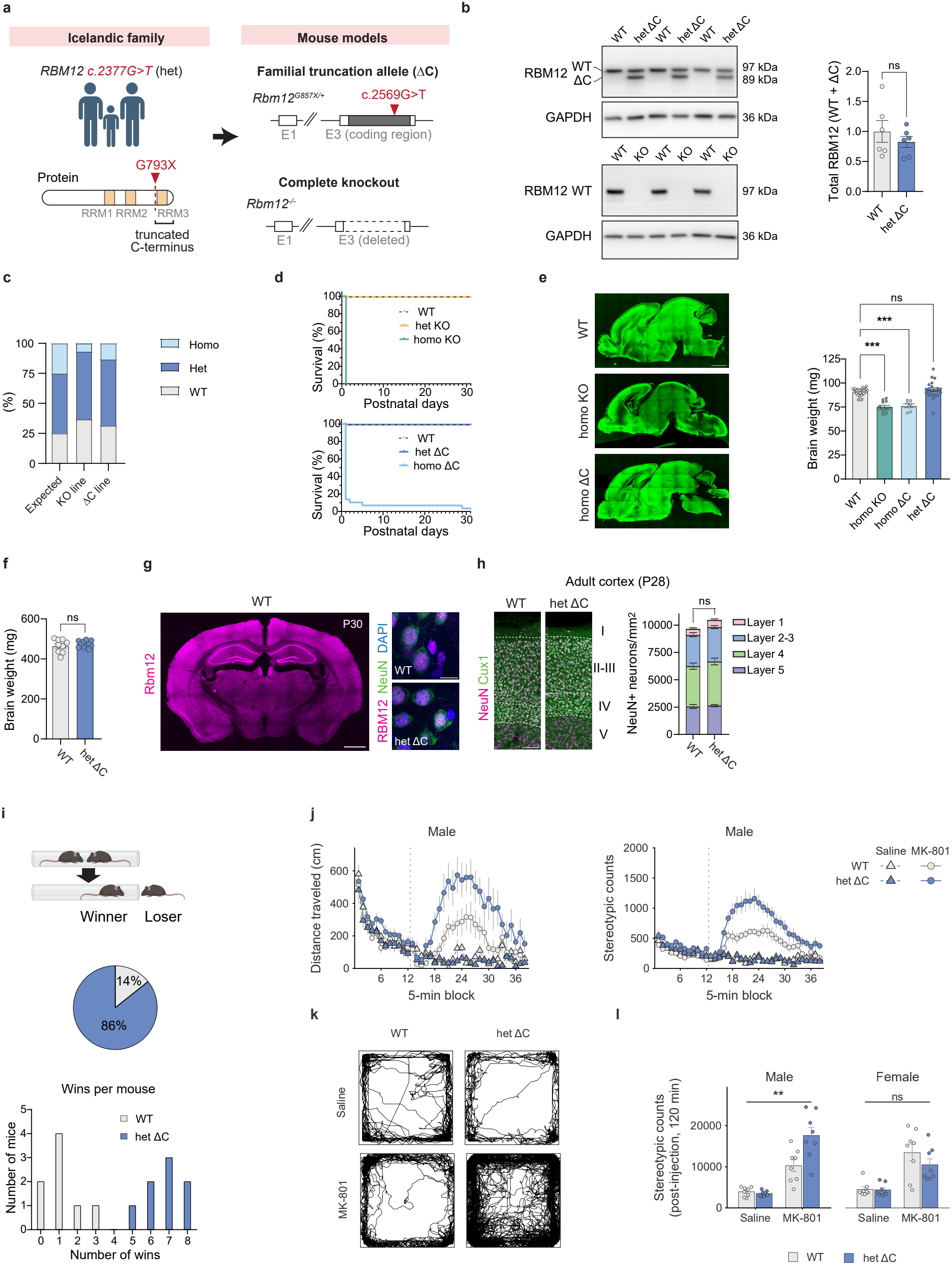
The psychosis-associated *RBM12* truncation impairs postnatal viability and alters adult behavior in vivo. **a**, The Icelandic *RBM12* truncation (c.2377G>T, p.Gly793*) relative to the three RNA-recognition motifs (RRM1–3), and the two mouse alleles: the familial truncation allele (ΔC; *Rbm12* c.2569G>T, G857X, in exon 3) and the complete knockout (deletion of the exon-3 coding sequence). E, exon. **b**, Western blots of P0 brain lysates. Top, WT and het ΔC (*Rbm12*^G857X/+^) littermates showing full-length RBM12 (WT) and truncated RBM12-ΔC (ΔC); bottom, WT and homo KO (*Rbm12*^−/−^) confirming loss of RBM12; GAPDH, loading control; numbers at right, estimated band sizes (kDa). Right, total RBM12 (WT plus ΔC bands) normalized to GAPDH relative to the WT mean (*n* = 6 mice per genotype; two-sided unpaired *t*-test with Welch’s correction, *P* = 0.42). **c**, Genotype distribution at birth in heterozygous intercrosses of the KO and ΔC lines relative to the 25% Mendelian expectation: mean per-litter proportion of homozygotes, 6.8% for homo KO (28 of 400 pups, 53 litters) and 13% for homo ΔC (*Rbm12*^G857X/G857X^; 39 of 280 pups, 36 litters); two-sided one-sample *t*-test of per-litter proportions against 25% (*P* < 0.0001 each). **d**, Kaplan–Meier survival of WT (*n* = 76), het ΔC (*n* = 140), homo ΔC (*n* = 29) and homo KO (*n* = 27) mice from P0 to P30 (log-rank Mantel–Cox test, *P* < 0.0001). **e**, Sagittal P0 brain sections (left; DAPI, green; scale bar, 1 mm) and P0 brain weight (right) of WT (*n* = 34), het ΔC (*n* = 21), homo KO (*n* = 12) and homo ΔC (*n* = 7) mice; one-way ANOVA with Dunnett’s test against WT (homo KO, *P* = 5.1 × 10⁻¹⁰; homo ΔC, *P* = 1.1 × 10⁻⁶; het ΔC, *P* = 0.42). **f**, Brain weight of 9–12-week-old male WT (*n* = 9) and het ΔC (*n* = 11) mice (two-sided unpaired *t*-test with Welch’s correction, *P* = 0.47). **g**, RBM12 immunostaining (magenta) in a P30 WT coronal brain section (left; scale bar, 1 mm) and somatosensory cortex from P30 WT (top) and het ΔC (bottom) mice stained for RBM12 (magenta), NeuN (green) and DAPI (blue) (right; scale bar, 10 µm). **h**, Coronal sections of P28 WT and het ΔC somatosensory cortex labeled for NeuN (magenta) and Cux1 (green; layers II–IV) (left; dashed lines, layer boundaries; scale bar, 100 µm) and NeuN-positive neuron density per layer (right; *n* = 3 mice per genotype; two-sided unpaired *t*-test with Welch’s correction, all layers *P* = 0.25–0.67). **i**, Tube test between unfamiliar 7–10-month-old male het ΔC and WT mice (*n* = 8 per genotype): test schematic (top), fraction of wins across 64 contests (one draw; 54 of 63 decided contests won by het ΔC, middle) and wins per mouse (bottom; two-sided exact Mann–Whitney *U* test on wins per mouse, *U* = 64 for het ΔC versus WT, *P* = 1.6 × 10⁻⁴). **j**–**l**, Open-field activity before and after a single i.p. injection of saline or MK-801 (0.2 mg kg⁻¹) at 60 min (after block 12, dotted line; *n* = 8 mice per genotype, sex and treatment; post-injection analysis window, 60–180 min, blocks 13–36). **j**, Male distance traveled (left) and stereotypic counts (right) in 5-min blocks over 190 min; male-only repeated-measures ANOVA (genotype × drug × time): stereotypic counts genotype × drug *P* = 0.0040, distance *P* = 0.017. **k**, Representative post-injection paths (40 × 40 cm arena) of the male closest to each group’s median post-injection distance. **l**, Total post-injection stereotypic counts per mouse (circles) in males and females. Four-way repeated-measures ANOVA, genotype × sex × drug *P* = 0.0049; Bonferroni-adjusted genotype simple effect in MK-801-treated males, *P* = 0.019; symbols denote sex-specific genotype × drug interactions (males, *P* = 0.0040; females, *P* = 0.29; full ANOVA tables in Supplementary Fig. 5 and Supplementary Data 4). Bars and points represent mean ± s.e.m. \*\**P* < 0.01; \*\*\**P* < 0.001; ns, not significant. Source data are provided as a Source Data file.

Homozygotes of both alleles were found at birth at frequencies far below the expected Mendelian ratio of 25% from heterozygous intercrosses, at 6.8% for homo KO and 13% for homo ΔC (*Rbm12*^G857X/G857X^; *P* < 0.0001 for each; Fig. 1c), suggesting prenatal or perinatal loss. All homo KO pups that were born died on postnatal day 0 (P0), whereas approximately 90% of homo ΔC pups died on P0, with a small fraction surviving for up to one month (Fig. 1d). Both homo KO and homo ΔC pups were smaller at birth, with body and brain weights reduced by 16–20% (*P* < 0.0001; Fig. 1e; Supplementary Fig. 1g). Both homozygous genotypes exhibited enlarged lateral ventricles (Fig. 1e), and homo KO mice also had a thinner cortex, although major brain structures and cortical lamination were preserved (Supplementary Fig. 1h, i). Thus, homo ΔC mice shared the developmental abnormalities of homo KO mice, but with less severe lethality, supporting partial loss of RBM12 function.

In contrast, het ΔC mice developed to adulthood without gross abnormalities. Brain weight at 9–12 weeks and body weight at 6 weeks did not differ significantly from those of WT littermates (Fig. 1f; Supplementary Fig. 1j, k). In P30 brain, RBM12 was broadly expressed across brain regions and localized predominantly to the nucleus of both neuronal and non-neuronal cells in WT and het ΔC mice (Fig. 1g). Laminar organization and the density of NeuN-positive neurons in the somatosensory cortex at P28 showed no apparent abnormalities (Fig. 1h). Thus, gross brain growth and overall cortical architecture are preserved in het ΔC mice.

To define the behavioral consequences of the familial truncation, we first subjected het ΔC mice to a standardized battery of 16 tests covering sensorimotor, cognitive, social, motor and affective domains. Het ΔC mice performed largely comparably to WT mice across these domains (Supplementary Figs. 2–4). Despite this broadly preserved baseline, abnormalities emerged with age and upon social or pharmacological challenge. In the seven-day home-cage social interaction test, pairs of unfamiliar het ΔC males spent less time in contact than WT male pairs during the first three days of co-housing (genotype × sex *P* = 0.010; males *P* = 0.0077; Supplementary Fig. 4f), whereas female pairs showed no such difference. In our colony, we also frequently observed dorsal skin lesions emerging from approximately 3 months of age in group-housed male cages containing het ΔC mice, affecting het ΔC males housed together and WT males co-housed with het ΔC males (while co-housed het ΔC males were spared), whereas lesions were absent in all-WT male cages and group-housed females. This housing- and sex-dependent pattern suggested a social origin rather than a primary skin defect. To test whether social dominance was altered, we used the tube test, in which two mice meet head-on in a narrow tube and the mouse that forces the other to retreat is scored as dominant. Male het ΔC mice won 54 of 63 decided contests against unfamiliar WT males (85.7%), and every het ΔC male won more contests than any WT male (exact Mann–Whitney *U* test on wins per mouse, *P* = 1.6 × 10⁻⁴; Fig. 1i), indicating increased social dominance.

We next examined sensitivity to NMDA-receptor blockade, a well-established pharmacological challenge. NMDA-receptor antagonists can elicit psychosis-like symptoms in healthy humans,^34,35^ and genetic mouse models of schizophrenia often exhibit exaggerated locomotor responses to these drugs.^36^ In the same het ΔC cohort, we recorded open-field activity for 1 h before and 2 h after injection of the NMDA-receptor antagonist MK-801 (0.2 mg kg⁻¹, i.p.) or saline in males and females of both genotypes (*n* = 8 per group). Baseline activity did not differ significantly between genotypes, and saline-injected mice of both genotypes remained at baseline throughout. Intriguingly, however, MK-801 elicited an exaggerated behavioral response in het ΔC males compared with WT males, whereas responses in het ΔC females did not exceed those of WT females (Fig. 1j–l; Supplementary Fig. 5). Specifically, MK-801-treated het ΔC males showed significantly greater stereotypic behavior (genotype × sex × drug, *P* = 0.0049; adjusted *P* = 0.019) and increased center time (genotype × sex × drug, *P* = 0.028; adjusted *P* = 0.011; Fig. 1l; Supplementary Fig. 5b, f), alongside consistent male-specific increases in distance traveled and vertical activity (Fig. 1j, k; Supplementary Fig. 5c, e, f; Supplementary Data 4). These findings indicate enhanced sensitivity to NMDA-receptor blockade in het ΔC males.

In summary, homozygous truncation partially phenocopies complete *Rbm12* loss, whereas patient-matched het ΔC mice develop normally at baseline and exhibit selective behavioral abnormalities in adulthood, including increased social dominance and enhanced sensitivity to NMDA-receptor blockade in males.

### RBM12 binds synaptic transcripts in vivo, and the familial truncation alters its binding profile

Having established that the familial *RBM12* truncation impairs postnatal viability and elicits selective adult behavioral phenotypes, we next investigated its molecular consequences. To identify endogenous RBM12 RNA-binding targets in the brain in vivo and determine how the familial truncation affects its binding profile, we performed enhanced crosslinking and immunoprecipitation (eCLIP)^37,38^ on P0 whole brains from WT mice and from homo ΔC mice, which express only the truncated protein. Each animal had a size-matched input, and an IgG immunoprecipitation served as a negative control (Fig. 2a). eCLIP identified 433 reproducible, input-enriched RBM12-binding peaks across 205 genes in WT brain and 316 peaks across 108 genes in homo ΔC brain (Fig. 2b). Supporting the specificity and biological consistency of these profiles, peaks shared between the two RBM12 immunoprecipitations outnumbered those shared with the IgG control by more than tenfold (Supplementary Fig. 6a), and input-normalized enrichment across transcript regions correlated between biological replicates in both genotypes (Supplementary Fig. 6b). As illustrated at *Pip5k1c*, RBM12 eCLIP read density was enriched relative to the size-matched input and IgG control in both genotypes (Fig. 2c).

**Figure 2.**
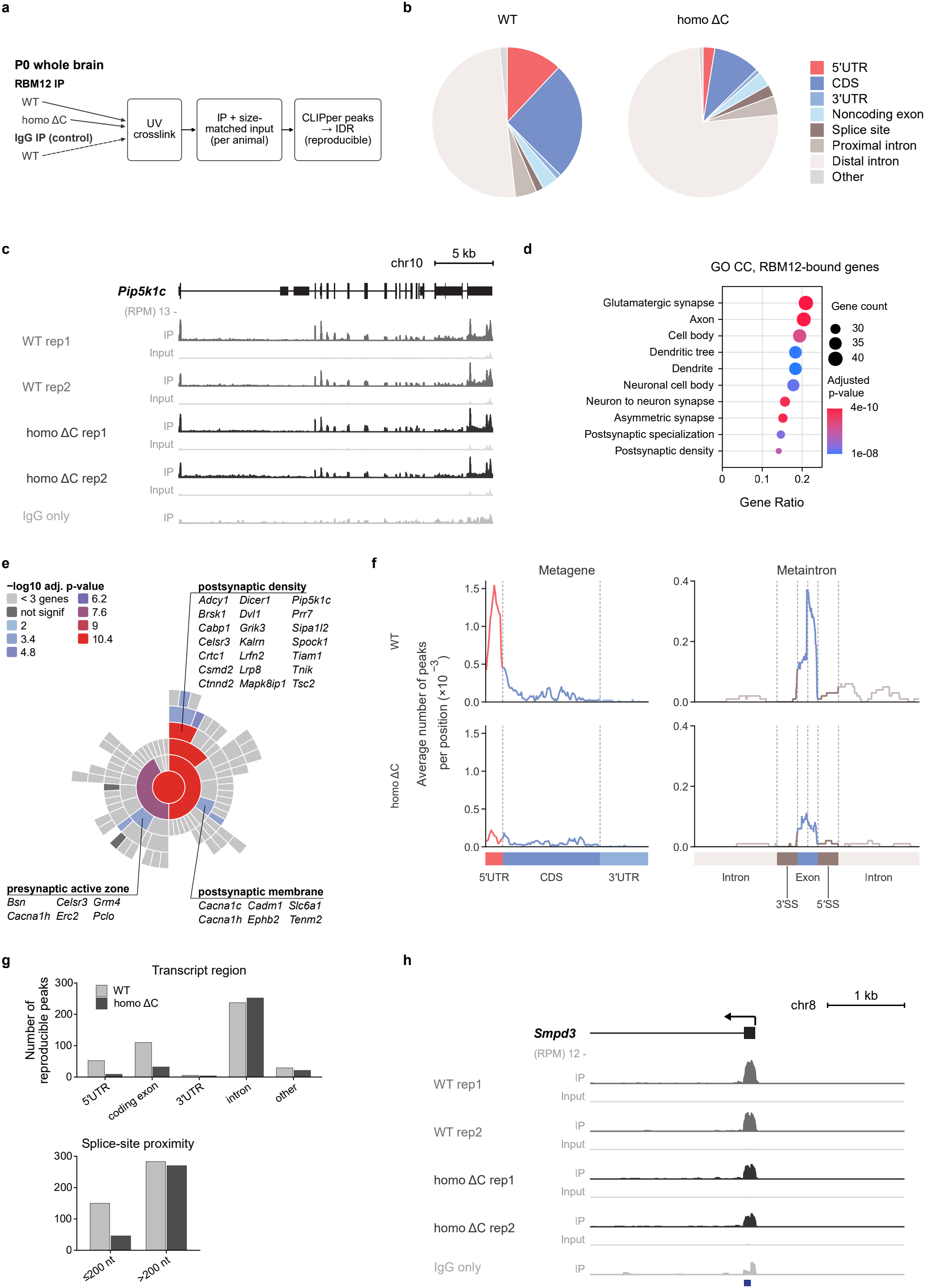
RBM12 binds synaptic transcripts in vivo, and the familial truncation alters its binding profile. **a**, Enhanced crosslinking and immunoprecipitation (eCLIP) of postnatal day 0 (P0) whole brain from WT and homo ΔC (*Rbm12*^G857X/G857X^) mice (*n* = 2 animals per genotype, each with a size-matched input) and an IgG immunoprecipitation from WT brain (*n* = 1). Reproducible peaks, shared by both animals of a genotype by the irreproducible discovery rate (IDR) method after calling against the paired input (Methods). **b**, Transcript-region composition of the IDR-reproducible peaks in WT (433) and homo ΔC (316). UTR, untranslated region; CDS, coding sequence; Other, peaks without a transcript annotation. **c**, Genome-browser tracks at *Pip5k1c* (mm10): RBM12 immunoprecipitation (IP) and size-matched input of each WT and homo ΔC animal (rep1, rep2) and the IgG IP; reads per million mapped reads (RPM), one scale. **d**, Gene Ontology (GO) cellular-component terms over-represented among RBM12-bound genes (198 genes) versus genes expressed in P0 brain; one-sided Fisher’s exact test with false-discovery-rate (FDR) correction (Methods). The ten most significant terms are ordered by gene ratio (fraction of bound genes annotated to the term). Dot size indicates the number of bound genes in the term, and color the FDR-adjusted *P* value. **e**, Synaptic Gene Ontology (SynGO) cellular-component annotation of the same genes, tested as in **d** (Methods). Sectors, SynGO terms (synapse at center); color, −log10 FDR-adjusted *P*; light grey, fewer than three genes; dark grey, not significant. Genes in the three indicated terms are listed. **f**, Metagene (left) and metaintron (right) profiles of the IDR-reproducible peaks in WT (top) and homo ΔC (bottom): average number of peaks per position, each region length-normalized. Bars below, regions (metagene: 5′UTR, CDS, 3′UTR; metaintron: intron, exon, 3′ and 5′ splice sites, 3′SS and 5′SS). Line color, region; dashed lines, boundaries. **g**, IDR-reproducible peaks by transcript region (top) and by distance from peak midpoint to the nearest splice site (bottom; ≤ 200 nucleotides (nt), splice-proximal), WT and homo ΔC. **h**, Genome-browser tracks at *Smpd3* (minus strand, genomic orientation; arrow, transcription start site), as in **c**. Source data are provided as a Source Data file.

Importantly, RBM12-bound genes, defined by a reproducible WT peak, were enriched for neuronal and synaptic cellular components, including glutamatergic synapse, dendrite and postsynaptic density (Fig. 2d). Synaptic Gene Ontology (SynGO) analysis further identified RBM12-bound genes associated with the postsynaptic membrane (*Cacna1c*, *Cacna1h*, *Ephb2*), postsynaptic density (*Grik3*, *Kalrn*, *Tiam1*, *Tsc2*) and presynaptic active zone (*Bsn*, *Grm4*) (Fig. 2e). Moreover, across all WT peaks, binding showed a distinct positional distribution. Peaks were detected in coding sequences, 5′UTRs and distal introns (Fig. 2b). Metagene analysis, which normalizes for transcript-region length, showed the highest average number of peaks per position within 5′UTRs, and metaintron analysis showed that junction-proximal peaks were concentrated predominantly on the exonic side of exon–intron boundaries (Fig. 2f). Overall, 34.6% of WT peaks lay within 200 nt of a splice site (Fig. 2g). These profiles identify 5′UTRs and splice-proximal exonic regions as characteristic positions of WT RBM12 binding.

In homo ΔC brain, the metagene and metaintron profiles showed a markedly lower average number of peaks per position within 5′UTRs and splice-proximal exonic regions, where full-length RBM12 binding was concentrated in WT brain (Fig. 2f). Consistent with these profiles, the homo ΔC peak set contained smaller proportions of peaks in 5′UTRs (2.5% versus 12.0% in WT), coding sequences (10.1% versus 25.4%) and regions within 200 nt of a splice site (14.6% versus 34.6%; Fig. 2b, g). In contrast, the numbers of intronic peaks were similar between genotypes (237 in WT and 252 in homo ΔC; Fig. 2g). At the first exon of *Smpd3*, a WT binding site, eCLIP signal was lower in both homo ΔC animals than in WT, although a localized peak remained detectable (Fig. 2h). Exon-associated signals were also detected at *Akt1* and *Chd5* in both genotypes (Supplementary Fig. 6c), indicating that the truncation alters positional peak representation rather than abolishing RNA association altogether.

Thus, endogenous RBM12 binds synapse-associated transcripts in the neonatal brain in vivo, with a characteristic positional binding profile in 5′UTRs and splice-proximal exonic regions. The familial truncation alters this profile, with both regions less represented among reproducible peaks.

### The familial *Rbm12* truncation reduces synaptic gene expression in patient-matched heterozygotes

Because the familial truncation impairs postnatal viability (Fig. 1) and alters the RBM12 RNA-binding profile (Fig. 2), we next asked how it reshapes the neonatal brain transcriptome relative to complete *Rbm12* loss. We first profiled whole-brain RNA at P0 from WT, homo KO and homo ΔC mice. We then examined whether changes observed in these homozygous mutants extended to the patient-matched heterozygous genotype, using a separate cohort of het ΔC mice and their WT littermates (Fig. 3a; Supplementary Data 2).

**Figure 3.**
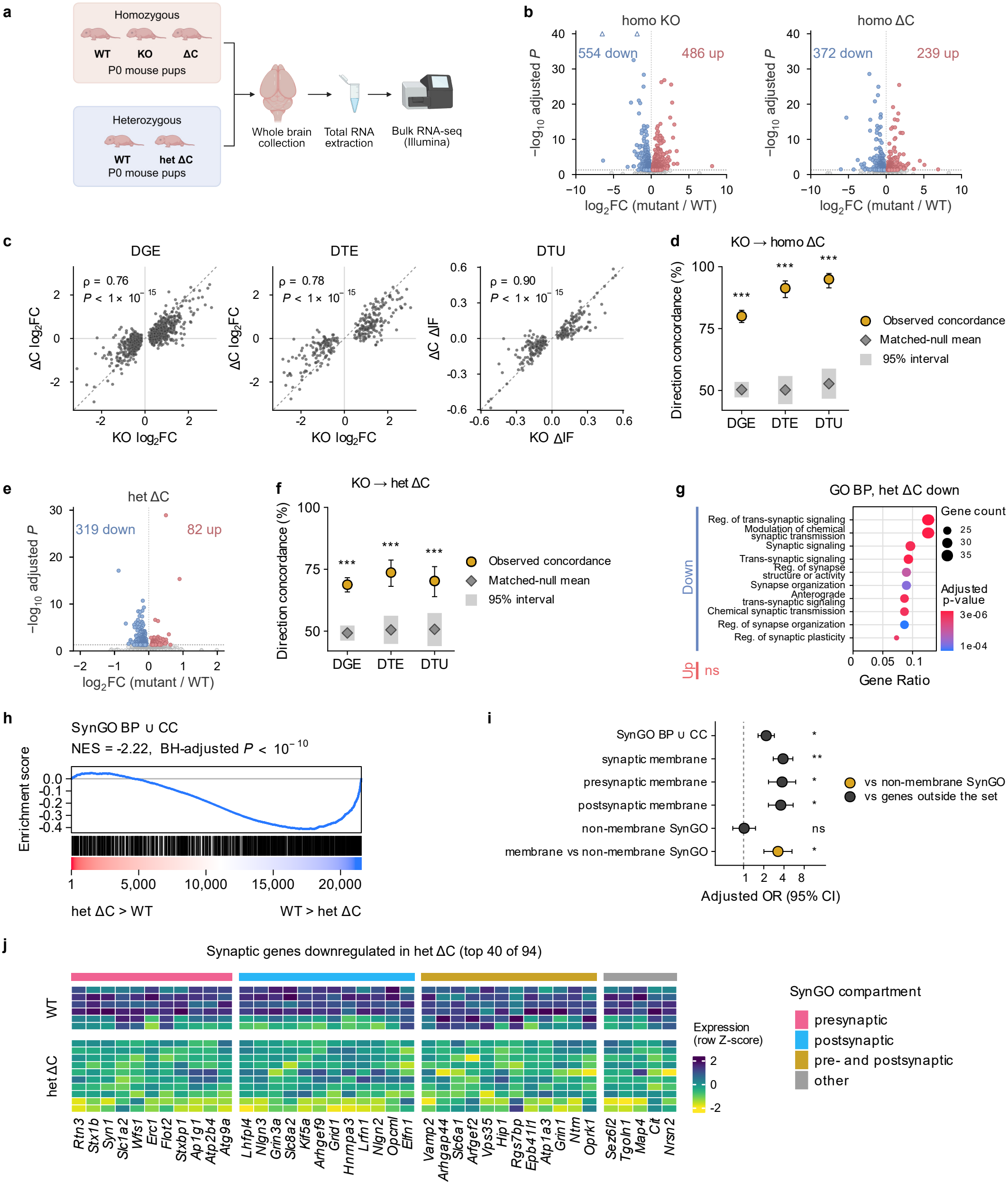
The familial *Rbm12* truncation reduces synaptic gene expression in patient-matched heterozygotes. **a**, Experimental design. Bulk RNA-seq of postnatal day 0 (P0) whole brain from two cohorts: WT, homo KO (*Rbm12*^−/−^) and homo ΔC (*Rbm12*^G857X/G857X^) mice (*n* = 3 per genotype), and WT (*n* = 6) and het ΔC (*Rbm12*^G857X/+^; *n* = 10) mice. **b**, Volcano plots of differential gene expression in homo KO (1,040 genes: 486 up, 554 down) and homo ΔC (611 genes: 239 up, 372 down) versus WT. Blue, downregulated; red, upregulated (DESeq2 two-sided Wald test, Benjamini–Hochberg-adjusted *P* < 0.05); grey, not significant; dashed line, adjusted *P* = 0.05. Open triangles, genes beyond the axis ceiling. **c**, Changes in homo ΔC plotted against changes in homo KO (both relative to shared WT controls) for the genes (1,040), transcripts (299) and transcript-usage events (255) significantly altered in homo KO. Gene expression and transcript abundance, log₂ fold change; transcript usage, change in isoform fraction (ΔIF). Transcript-usage events are KO-significant DTU transcripts measurable (non-zero ΔIF) in both genotypes, after exclusion of the 16 sex-marker genes only (Methods). ρ, Spearman correlation; dashed diagonal, *y* = *x*. Points beyond the axis limits are drawn at the boundary. **d**, Fraction of the features in **c** that changed in the same direction in homo ΔC (832/1,040, 273/299 and 242/255). Circles, observed fraction (exact binomial 95% CI); grey diamonds and bands, fraction expected by chance (mean and 95% interval of 2,000 expression-matched permutations). \*\*\**P* < 0.001, matched-background permutation test (2,000 permutations). **e**, Volcano plot of differential gene expression in het ΔC versus WT (401 genes: 319 down, 82 up). Axes and colors as in **b**. **f**, Fraction of the features significantly altered in homo KO that changed in the same direction in het ΔC (709/1,031 genes, 207/281 transcripts and 163/232 transcript-usage events), presented as in **d**. **g**, Gene Ontology Biological Process terms enriched among het ΔC downregulated genes (PANTHER overrepresentation test, one-sided Fisher’s exact test with FDR correction; Methods). The top ten terms (FDR 3.0 × 10⁻⁶ to 1.3 × 10⁻⁴) are ordered by gene ratio (downregulated genes in the term / downregulated genes analyzed). Dot size indicates the number of downregulated genes in the term, and color the FDR-adjusted *P* value. Up, ns, no term was enriched among upregulated genes. Reg., regulation. **h**, Gene set enrichment analysis (GSEA) of SynGO synaptic genes (*n* = 1,496) in het ΔC. All expressed genes (21,543) were ranked from most increased (left) to most decreased (right) in het ΔC. Top, running enrichment score (blue line); middle, positions of SynGO genes in the ranking (bar code); bottom, each gene’s Wald statistic along the ranking (red, increased; blue, decreased). NES, normalized enrichment score; FDR, Benjamini–Hochberg-adjusted *P* of the GSEA permutation test (Methods). **i**, Odds of downregulation in het ΔC for SynGO gene classes. Points, odds ratios adjusted for gene expression, gene length and transcript number (logistic regression); bars, Wald 95% CI. Black, each class versus all other genes; gold, synaptic-membrane versus non-membrane synaptic genes (odds ratio 3.25, 95% CI 2.01– 5.27). \**P* < 0.05; \*\**P* < 0.01; ns, not significant (one-sided within-litter permutation test, 400 permutations; Methods). **j**, Heatmap of the 40 most significantly downregulated synaptic genes in het ΔC (of 94 downregulated genes annotated to the enriched synaptic GO terms; Supplementary Fig. 7e), grouped by SynGO compartment (presynaptic; postsynaptic; pre- and postsynaptic; other). Rows, individual animals (WT, *n* = 6; het ΔC, *n* = 10); color, row-scaled expression (Z-score of variance-stabilized counts). Source data are provided as a Source Data file.

At the *Rbm12* locus, coding-region reads were virtually absent in homo KO, whereas *Rbm12* mRNA escaped nonsense-mediated decay with equal allelic expression in het ΔC (51% mutant reads) and was increased in homo ΔC and het ΔC (2.2- and 1.4-fold; Supplementary Data 2), although total RBM12 protein abundance in het ΔC brain did not differ significantly from WT (Fig. 1b). Homo KO mice showed widespread changes in gene expression, with 1,040 differentially expressed genes (486 upregulated and 554 downregulated), compared with 611 in homo ΔC mice (239 upregulated and 372 downregulated; adjusted *P* < 0.05; Fig. 3b; Supplementary Data 2). Despite this difference, the transcriptomic changes were closely aligned between genotypes. Among genes, transcripts and transcript-usage events significantly altered in homo KO, the corresponding changes in homo ΔC were positively correlated across gene expression, transcript abundance and relative transcript usage (Spearman ρ = 0.76, 0.78 and 0.90, respectively; Fig. 3c). Directional concordance reached 80%, 91% and 95%, respectively, exceeding the approximately 50% expected from expression-matched background features (permutation *P* < 0.001 at each level; Fig. 3d). Thus, homo KO and homo ΔC mice shared directionally concordant transcriptomic changes at multiple levels.

Het ΔC mice also showed neonatal transcriptomic alterations, with differential expression of 401 genes, nearly 80% of which were downregulated (319 decreased versus 82 increased; Fig. 3e; Supplementary Fig. 7a; Supplementary Data 2). Among features significantly altered in homo KO, directional concordance in het ΔC reached 69% for gene expression, 74% for transcript abundance and 70% for relative transcript usage, exceeding expression-matched background expectations at all three levels (permutation *P* < 0.001 for each; Fig. 3f; Supplementary Fig. 7b–d). This directional concordance with complete RBM12 loss supports a partial loss-of-function transcriptomic signature in het ΔC brain.

Notably, functional enrichment analysis revealed that downregulated genes in het ΔC brain were strongly biased toward synaptic processes. All ten of the most significantly enriched Gene Ontology (GO) Biological Process terms were related to synaptic function, including synaptic signaling, synapse organization and regulation of synaptic plasticity (PANTHER overrepresentation analysis; Fig. 3g; Supplementary Fig. 7e). In contrast, no significant GO enrichment was detected among upregulated genes. Downregulated genes in homo KO brain were also enriched for synaptic cellular components, including postsynaptic density, postsynaptic specialization and asymmetric synapse (Supplementary Fig. 7f). To test whether synaptic downregulation extended transcriptome-wide, we performed pre-ranked GSEA across all tested genes in het ΔC. SynGO-annotated genes were strongly shifted toward downregulation (normalized enrichment score = −2.22, BH-adjusted *P* < 10⁻¹⁰; Fig. 3h). Furthermore, within SynGO-annotated genes, membrane-associated genes had greater odds of downregulation than non-membrane genes (adjusted odds ratio = 3.25; Fig. 3i). The 40 most significantly downregulated synaptic genes spanned presynaptic, postsynaptic and shared compartments (Fig. 3j). Downregulated genes included glutamate receptor genes (*Grin1*, *Grin3a* and *Grid1*) and components of the synaptic-vesicle release machinery (*Vamp2*, *Stx1b*, *Stxbp1*, *Cplx2*, *Syn1*, *Erc1*, *Prrt2* and *Apba1*).

Overall, these results indicate that the het ΔC brain exhibits a neonatal transcriptomic signature directionally aligned with complete RBM12 loss and marked by selective downregulation of synaptic genes.

### RBM12 loss and the familial truncation produce concordant splicing changes

Given that RBM12 binds near splice sites (Fig. 2) and *Rbm12* perturbation alters relative transcript usage (Fig. 3), we next examined local RNA splicing in the neonatal brain RNA-seq data using MAJIQ, which quantifies splice-junction and intron usage as percent spliced in (Ψ).^39^ We first identified 179 local splicing variations (LSVs) across 156 genes meeting our detection criterion (posterior probability P(|ΔΨ| ≥ 0.10) ≥ 0.90) in homo KO brain, approximately half involving unannotated junctions (Fig. 4a; Supplementary Data 3; Methods). Fewer LSVs individually passed this threshold in homo ΔC (95) and het ΔC (20; Supplementary Fig. 8a, b; Supplementary Data 3), consistent with partial loss of function and heterozygous dosage. However, among the 168 homo KO LSVs measurable across all three mutant genotypes, 151 (90%) shifted in the same direction in homo ΔC and 115 (68%) in het ΔC (Fig. 4b), with smaller effect magnitudes in homo ΔC and het ΔC (Supplementary Fig. 8c). Directional concordance exceeded matched-background expectations in both genotypes (66% and 54%, respectively; permutation *P* < 0.001 for each; Fig. 4c). Thus, the ΔC allele recapitulates a component of the splicing alterations caused by complete RBM12 loss.

**Figure 4.**
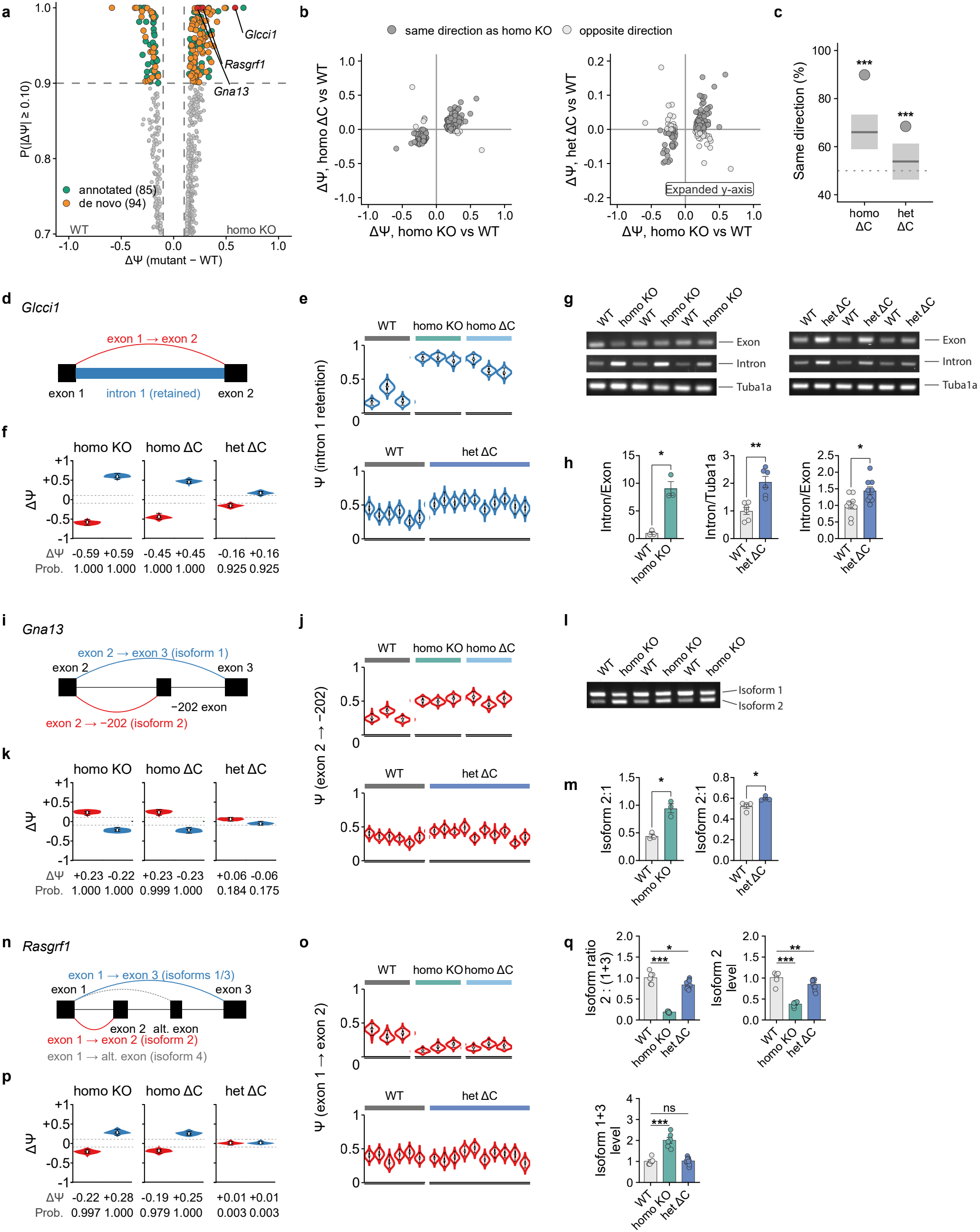
RBM12 loss and the familial truncation produce concordant splicing changes. **a**, Local splicing variations (LSVs) quantified by MAJIQ in homo KO versus WT P0 whole brain. Expected change in junction usage, E(ΔΨ), against the posterior probability of a change of at least 0.10, P(|ΔΨ| ≥ 0.10); one point per LSV (junction with the largest |ΔΨ|). Colored points meet the detection criterion P ≥ 0.90 (dashed line): green, annotated junctions (85); orange, unannotated junctions (94); red, the three validated events (*Glcci1*, *Gna13* and *Rasgrf1*, counted within their respective categories). Grey, LSVs below the criterion. **b**, ΔΨ in homo ΔC (left) and het ΔC (right) plotted against ΔΨ in homo KO for the 168 KO-defined LSVs quantified in all three comparisons. Grey, same direction as in homo KO; light grey, opposite direction. Note the expanded *y* axis in the right panel. **c**, Fraction of the LSVs in **b** that changed in the same direction as in homo KO (151/168 and 115/168). Circles, observed fraction; grey diamonds and bands, fraction expected by chance (mean and 95% interval of 2,000 random sets of non-qualifying LSVs matched on gene expression and WT Ψ). \*\*\**P* < 0.001, matched-background permutation test (2,000 permutations). **d**, *Glcci1* gene structure. Red arc, splicing from exon 1 to exon 2; blue bar, retention of intron 1. **e**, PSI (Ψ) distributions of MAJIQ quantification for intron retention after exon 1 in individual animals (violins, posterior distribution; white circle, posterior mean; box, 25th–75th percentile). Top, homozygous cohort (WT, homo KO and homo ΔC, *n* = 3 each); bottom, heterozygous cohort (WT, *n* = 6; het ΔC, *n* = 10). **f**, Distributions of ΔΨ (mutant − WT) for the two colored junctions in homo KO, homo ΔC and het ΔC versus the respective WT; dashed lines, ±0.10. Beneath each distribution: ΔΨ, E(ΔΨ); Prob., P(|ΔΨ| ≥ 0.10). **g**, **h**, Validation of *Glcci1* intron retention. **g**, Representative RT-PCR gels of the exon 1–intron 1 and exon 1–exon 2 amplicons; the homozygous-cohort gel is a representative image only and its quantification in **h** is by qPCR. **h**, Homozygous cohort, intron-to-exon ratio by qPCR in WT and homo KO (*n* = 3 per genotype; \**P* = 0.019); heterozygous cohort, intron amplicon normalized to *Tuba1a* (RT-PCR; WT, *n* = 6; het ΔC, *n* = 6; \*\**P* = 0.0020) and intron-to-exon ratio by qPCR (*n* = 9 per genotype; \**P* = 0.011). **i**, *Gna13* isoforms 1 and 2, differing in their C termini via alternative splicing after exon 2: blue arc (to exon 3), isoform 1; red arc (to the proximal terminal exon), isoform 2. **j**, **k**, Ψ distributions for the isoform 2 junction (**j**) and ΔΨ distributions for the two colored junctions (**k**), presented as in **e** and **f**. **l**, **m**, RT-PCR validation of the *Gna13* isoform 2 to isoform 1 ratio: representative gel (**l**; upper band, isoform 1; lower band, isoform 2) and bar plots (**m**) in the homozygous cohort (*n* = 3 per genotype; \**P* = 0.014) and heterozygous cohort (*n* = 4 per genotype; \**P* = 0.030). **n**, *Rasgrf1* isoforms: blue arc (exon 1 to exon 3), full-length isoforms 1 and 3; red arc (exon 1 to exon 2), isoform 2 (predicted 178-amino-acid N-terminal fragment); grey, isoform 4. **o**, **p**, Ψ distributions for the exon 1–exon 2 junction (**o**) and ΔΨ distributions for the two colored junctions (**p**), presented as in **e** and **f**. **q**, Isoform-specific qPCR of *Rasgrf1* normalized to *Tuba1a*: ratio of isoform 2 to isoforms 1 and 3 (left), isoform 2 (middle) and isoforms 1 and 3 (right), relative to WT (WT, *n* = 6; homo KO, *n* = 6; het ΔC, *n* = 10; each mutant compared with the same WT animals). Homo KO versus WT: ratio, *P* = 1.0 × 10⁻⁹; isoform 2, *P* = 1.8 × 10⁻⁶; isoforms 1 and 3, *P* = 2.5 × 10⁻⁵. Het ΔC versus WT (linear model with litter as a blocking factor): ratio, *P* = 0.029; isoform 2, *P* = 0.008; isoforms 1 and 3, *P* = 0.59. In **h**, **m** and **q** (P0 whole brain), points represent individual animals, bars represent mean ± s.e.m., and unless stated otherwise comparisons used two-sided unpaired *t*-tests with Welch’s correction. \**P* < 0.05; \*\**P* < 0.01; \*\*\**P* < 0.001; ns, not significant. Colors: WT, grey; homo KO, teal; homo ΔC, light blue; het ΔC, blue. Ψ, fraction of reads supporting the junction within the LSV. Source data are provided as a Source Data file.

To characterize individual splicing events and validate them by targeted RT-PCR and qPCR, we first examined *Glcci1*, a glucocorticoid-responsive gene expressed in the developing brain.^40,41^ *Glcci1* expression was reduced in both homozygous mutants (Supplementary Data 2), and its intron-retention event met the MAJIQ detection criterion in all three mutant genotypes. Retention of the intron downstream of exon 1 increased across all three mutant genotypes (ΔΨ = +0.59 in homo KO, +0.45 in homo ΔC and +0.16 in het ΔC), accompanied by reduced exon 1–exon 2 splicing (Fig. 4d–f). In het ΔC, RT-PCR detected increased levels of the intron-containing amplicon (2.1-fold, *P* = 0.0020; Fig. 4g; Supplementary Fig. 8d), and isoform-specific qPCR confirmed an increased intron/exon ratio in both homo KO (9.1-fold, *P* = 0.019) and het ΔC (1.4-fold, *P* = 0.011; Fig. 4h). Notably, these splicing changes in het ΔC occurred without a detectable change in total *Glcci1* mRNA abundance in the RNA-seq data, showing altered splicing independent of overall transcript levels.

We next examined a terminal-exon switch in *Gna13*, a synaptic gene identified by both transcript-usage analysis (Supplementary Data 2) and MAJIQ. *Gna13* encodes Gα13, which couples G-protein-coupled receptors to RhoA signaling^42^ and contributes to hippocampal inhibitory circuit formation.^43^ Splicing from exon 2 to exon 3 produces isoform 1, whereas use of a proximal alternative terminal exon produces isoform 2, which is predicted to encode a truncated protein (Fig. 4i). Both homo KO and homo ΔC showed increased usage of the isoform 2 junction (ΔΨ = +0.23 in each; Fig. 4j, k). RT-PCR confirmed an increased isoform 2/isoform 1 ratio in homo KO (2.1-fold, *P* = 0.014; Fig. 4l, m). In het ΔC, although the RNA-seq shift was small (ΔΨ = +0.06), RT-PCR detected a modest increase in this ratio (1.14-fold, *P* = 0.030; Fig. 4m).

Finally, we examined *Rasgrf1*, another synaptic gene that showed altered transcript usage in both homozygous mutants (Supplementary Data 2). *Rasgrf1* encodes RasGRF1, a Ras guanine-nucleotide exchange factor implicated in synaptic transmission and long-term memory^44^ that couples NMDA receptors to ERK signaling.^45^ Splicing from exon 1 to exon 2 produces isoform 2, predicted to encode a 178-amino-acid N-terminal fragment, whereas splicing from exon 1 to exon 3 produces the full-length isoforms 1 and 3 (Fig. 4n). Both homo KO and homo ΔC shifted splicing from exon 1–exon 2 toward exon 1–exon 3 (ΔΨ = −0.22/+0.28 in homo KO and −0.19/+0.25 in homo ΔC; Fig. 4o, p). Isoform-specific qPCR confirmed a reduced isoform 2/isoforms 1+3 ratio in homo KO (0.19-fold, *P* = 1.0 × 10⁻⁹; Fig. 4q). In het ΔC, although MAJIQ detected no corresponding shift, qPCR detected modest reductions in this ratio (0.85-fold, *P* = 0.029) and isoform 2 abundance (0.88-fold, *P* = 0.008; Fig. 4q).

Collectively, these findings show substantial concordance in splicing alterations, including intron retention and alternative exon usage, between complete RBM12 loss and the familial truncation. Concordant directional shifts and validated individual events remained detectable in patient-matched heterozygotes, indicating that the ΔC allele alters RNA processing in the developing brain even at the gene dosage carried by patients.

### RBM12 loss disrupts dendritic and spine morphology and sustained spine plasticity

Genes downregulated in het ΔC brain were strongly enriched for synaptic functions (Fig. 3). We therefore examined whether RBM12 loss and the familial truncation alter dendritic and spine morphology and activity-dependent synaptic plasticity. Because complete germline *Rbm12* loss is perinatally lethal (Fig. 1), we first assessed the cell-autonomous effects of RBM12 depletion in postnatal cortical neurons using a sparse mosaic knockdown approach in vivo. To visualize individual dendritic arbors, we labeled cortical neurons with RFP using a transposon-based sparse-labeling system that restricts expression to a subset of cells with genomic integration (Supplementary Fig. 9d).^46^ We co-introduced this labeling system and a CRISPRi-mediated RBM12 knockdown construct into progenitors of layer II/III pyramidal neurons in the somatosensory cortex by in utero electroporation, allowing direct comparison of RBM12-depleted neurons with neighboring non-depleted neurons, identified by RBM12 immunostaining, within the same specimen (Supplementary Fig. 9a, e, f). At 3 weeks, RBM12 knockdown significantly reduced dendritic complexity, as indicated by fewer proximal dendritic intersections in three-dimensional Sholl analysis (*P* = 0.032; Fig. 5a; Supplementary Fig. 9b). We then applied the same labeling strategy, without knockdown, to het ΔC mice and compared labeled neurons with those of WT littermates. Although dendritic complexity did not differ detectably between genotypes at 3 weeks, it was significantly reduced in het ΔC neurons at 12 weeks (*P* = 0.039; Fig. 5b, c), indicating that the dendritic deficit became apparent by young adulthood.

**Figure 5.**
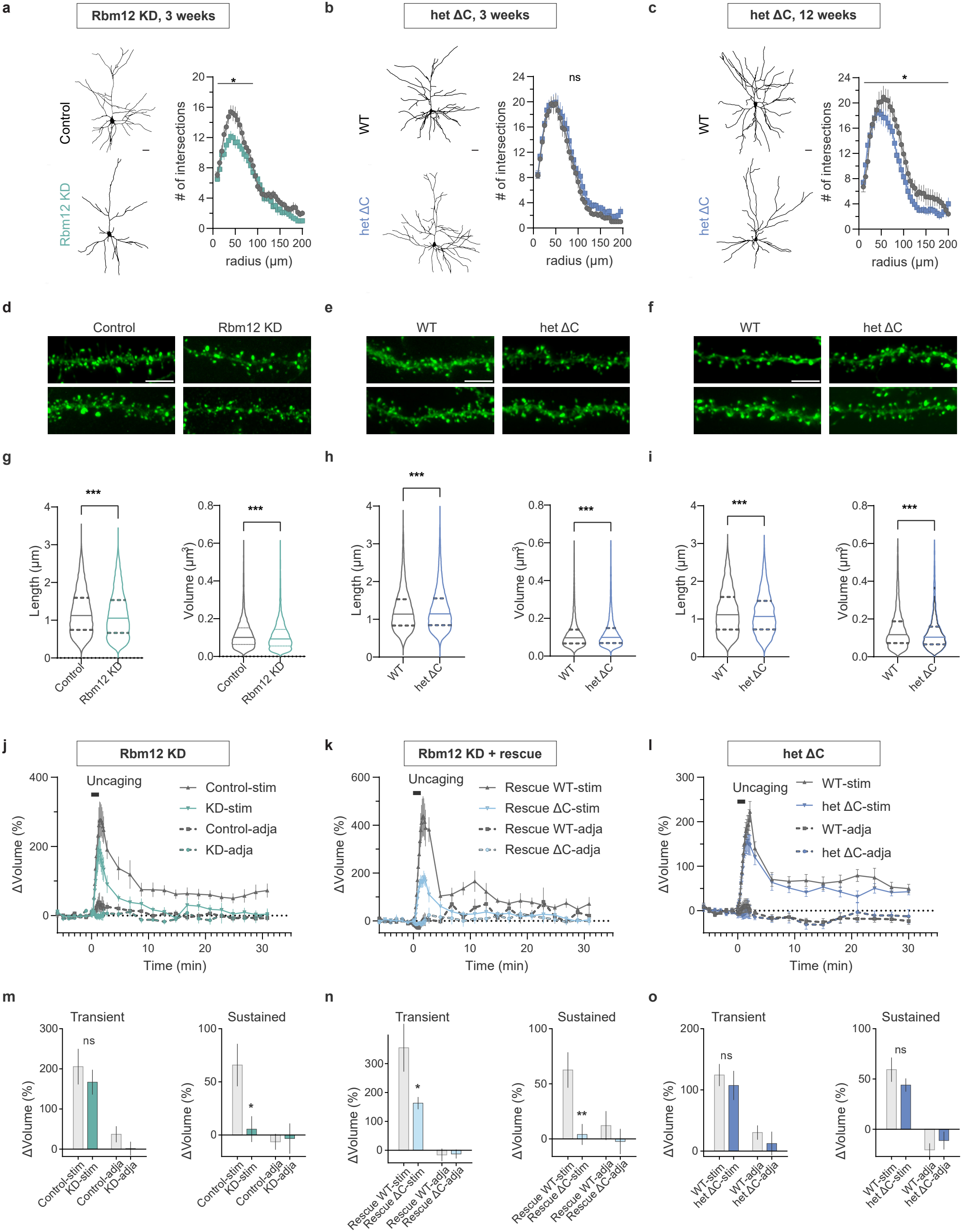
RBM12 loss disrupts dendritic and spine morphology and sustained spine plasticity. **a**–**c**, Dendritic complexity of somatosensory cortical layer II/III pyramidal neurons. Left, reconstructed dendritic arbors (scale bar, 20 µm); right, three-dimensional Sholl analysis, number of dendritic intersections against distance from the soma. **a**, RBM12-knockdown neurons and neighboring non-depleted (control) neurons at 3 weeks (*n* = 15 neurons per condition; condition × distance interaction, *P* = 0.031; bar, 10–90 µm total intersections, *P* = 0.032). **b**, **c**, het ΔC (*Rbm12*^G857X/+^) and WT neurons at 3 weeks (**b**; *n* = 16 neurons per genotype; interaction, *P* = 0.77; whole arbor, *P* = 0.38) and 12 weeks (**c**; *n* = 10 neurons per genotype; interaction, *P* = 0.31; bar, whole arbor, *P* = 0.039). Data are mean ± s.e.m.; linear mixed-effects models for interactions and two-sided unpaired *t*-tests with Welch’s correction for total intersections (Methods). **d**–**f**, Confocal images of dendrites and dendritic spines labeled by HA-tagged endogenous β-actin (scale bar, 5 µm) in the conditions of **a**–**c**: control and RBM12-knockdown neurons at 3 weeks (**d**), and WT and het ΔC neurons at 3 weeks (**e**) and 12 weeks (**f**). **g**–**i**, β-actin skeletal length (left) and volume (right) of the spines in **d**–**f**. Violin plots; solid line, median; dashed lines, quartiles. *n* = 17,320 control and 12,724 knockdown spines (**g**), 24,257 WT and 25,488 het ΔC spines at 3 weeks (**h**), and 7,086 WT and 7,455 het ΔC spines at 12 weeks (**i**); two-sided unpaired *t*-test with Welch’s correction. \*\*\**P* < 0.001 (*P* = 0.0005 for length in **h**; *P* < 0.0001 for all other comparisons). **j**–**l**, Structural LTP (sLTP) induced at single spines by two-photon glutamate uncaging in CA1 pyramidal neurons of organotypic hippocampal slices (DIV14–17). Averaged time course of the volume change of the stimulated spine (stim) and of an adjacent unstimulated spine (adja); bar, uncaging. **j**, RBM12-knockdown and control neurons (*n* = 10 and 24 spines from 5 neurons per condition). **k**, RBM12-knockdown neurons re-expressing full-length RBM12 (Rescue WT) or RBM12-ΔC (Rescue ΔC) (*n* = 15 and 13 spines from 9 and 11 neurons). **l**, Neurons from WT and het ΔC mice (*n* = 17 and 11 spines from 12 and 8 neurons). Data are mean ± s.e.m. of non-transformed values. **m**–**o**, Transient and sustained volume change of the spines in **j**–**l**. Transient, mean of five frames immediately after uncaging (∼1.3–1.9 min) minus the sustained level^78^; sustained, mean of the last three time points (26.8–30.8 min after uncaging onset in **m** and **n**; 24–30 min in **o**). Bars, mean ± s.e.m. of non-transformed values. Stimulated spines were compared between conditions using two-sided unpaired *t*-tests on log-transformed sustained values (ln(*V*/*V*_0_)) and non-transformed transient values (Student’s or Welch’s by *F*-test, confirmed by Wilcoxon rank-sum tests; Methods)^77^: **m**, transient *P* = 0.48 (ns), sustained *P* = 0.047 (*); **n**, transient *P* = 0.040 (*), sustained *P* = 0.0028 (**); **o**, transient *P* = 0.57 and sustained *P* = 0.40 (ns). Within-condition stimulated-versus-adjacent comparisons used two-sided paired *t*-tests on the same scales (**n**, sustained: Rescue WT, *P* = 8.3 × 10⁻⁴; Rescue ΔC, *P* = 0.48; full values in Source Data). \**P* < 0.05; \*\**P* < 0.01; \*\*\**P* < 0.001; ns, not significant. Source data are provided as a Source Data file.

Next, to visualize and quantify dendritic spine morphology in vivo, we combined CRISPRi-mediated RBM12 knockdown with CRISPR-mediated HA knock-in of endogenous β-actin, which sparsely and accurately labels dendritic spines (Supplementary Fig. 9c, g, h).^47^ Three-dimensional structural analysis of spines at 3 weeks showed that RBM12 knockdown significantly reduced spine length and volume (*P* < 0.0001 for both; Fig. 5d, g). We then applied the same HA-β-actin knock-in strategy to het ΔC mice and WT littermates. By contrast, het ΔC neurons showed increased spine dimensions at 3 weeks (*P* = 0.0005 for length and *P* < 0.0001 for volume; Fig. 5e, h), whereas both measures were reduced at 12 weeks (*P* < 0.0001 for both; Fig. 5f, i). Thus, spine morphology in het ΔC mice showed age-dependent changes, converging on the RBM12-knockdown phenotype by young adulthood.

We next tested whether RBM12 is required for activity-dependent structural plasticity at individual synapses. Organotypic hippocampal slice cultures were prepared at P5–P6 and analyzed at DIV14–17. RBM12 was acutely depleted in individual CA1 pyramidal neurons by CRISPRi, introduced together with GFP by biolistic transfection, and structural long-term potentiation (sLTP) was induced at single dendritic spines by two-photon uncaging of MNI-glutamate (30 pulses at 0.5 Hz in Mg²⁺-free solution; Methods).^48^ RBM12 knockdown impaired the sustained phase of sLTP (*P* = 0.047; Fig. 5j, m). Importantly, re-expression of full-length RBM12 rescued sLTP, whereas the truncated RBM12-ΔC protein did not (sustained phase *P* = 0.0028; transient phase *P* = 0.040; Fig. 5k, n). These results indicate that the deficit reflects loss of RBM12, support a cell-autonomous role for RBM12 in sLTP and show that the truncated protein does not rescue this response. By contrast, sLTP was not detectably altered in slices from het ΔC mice analyzed at DIV14–17 (sustained phase *P* = 0.40; Fig. 5l, o), a stage corresponding approximately to 3 weeks of age, when het ΔC cortical neurons in vivo also showed no detectable reductions in dendritic complexity or spine dimensions (Fig. 5b, e, h).

These findings show a role for RBM12 in dendritic and spine morphology and structural synaptic plasticity, with its C-terminal region required for sLTP. In patient-matched het ΔC mice, dendritic and spine morphology showed age-dependent changes, with structural deficits apparent by young adulthood that may parallel the adult behavioral abnormalities in these mice (Fig. 1).

### The molecular consequences of the *Rbm12* truncation converge with schizophrenia genetics

The psychosis-associated *RBM12* truncation altered RNA-binding profiles, RNA processing and synaptic gene expression in mouse brain (Figs. 2–4), alongside changes in dendritic and spine morphology and structural synaptic plasticity (Fig. 5). To test whether this rare familial mutation affects pathways relevant to sporadic disease in humans, we asked whether the human orthologs of the genes identified in mouse brain converge with the common-variant genetic architecture of schizophrenia.

We first examined whether gene-expression changes in het ΔC brain were associated with common-variant schizophrenia risk in the Psychiatric Genomics Consortium phase 3 (PGC3) genome-wide association study (GWAS).^10^ Using MAGMA, which aggregates single-nucleotide polymorphism (SNP)-level association statistics into gene-level scores,^49^ we found that genes with higher het ΔC downregulation scores showed stronger gene-level schizophrenia association (standardized β = 0.036, *P* = 9.4 × 10⁻⁴). This relationship persisted after separate adjustment for coding-sequence length, mean brain expression, loss-of-function constraint (LOEUF) or SynGO synaptic annotation (*P* = 7.4 × 10⁻⁴ to 5.8 × 10⁻³; Fig. 6a). We next applied stratified linkage disequilibrium score regression (S-LDSC) to test whether genomic regions surrounding expression-altered genes contribute to schizophrenia SNP heritability beyond baseline annotations.^50^ Regions surrounding the 500, 1,000 and 2,000 most downregulated genes showed significant positive contributions to schizophrenia SNP heritability (all *q* < 0.05), whereas the corresponding upregulated gene sets did not (Fig. 6b). For the 1,000 most downregulated genes, this signal exceeded that of all 200 gene sets rebuilt after permuting genotype labels within litters (*P* = 0.005) and persisted after joint adjustment for synaptic, excitatory-neuron and brain-elevated gene annotations (coefficient *z* = 3.16; Supplementary Fig. 10). A similar signal was observed in a larger, more recent schizophrenia GWAS incorporating the PGC3 European cohorts (*z* = 3.79 versus 3.75 in PGC3).^51^ These complementary analyses thus link gene-expression reductions in het ΔC brain to common-variant schizophrenia association and SNP heritability.

**Figure 6.**
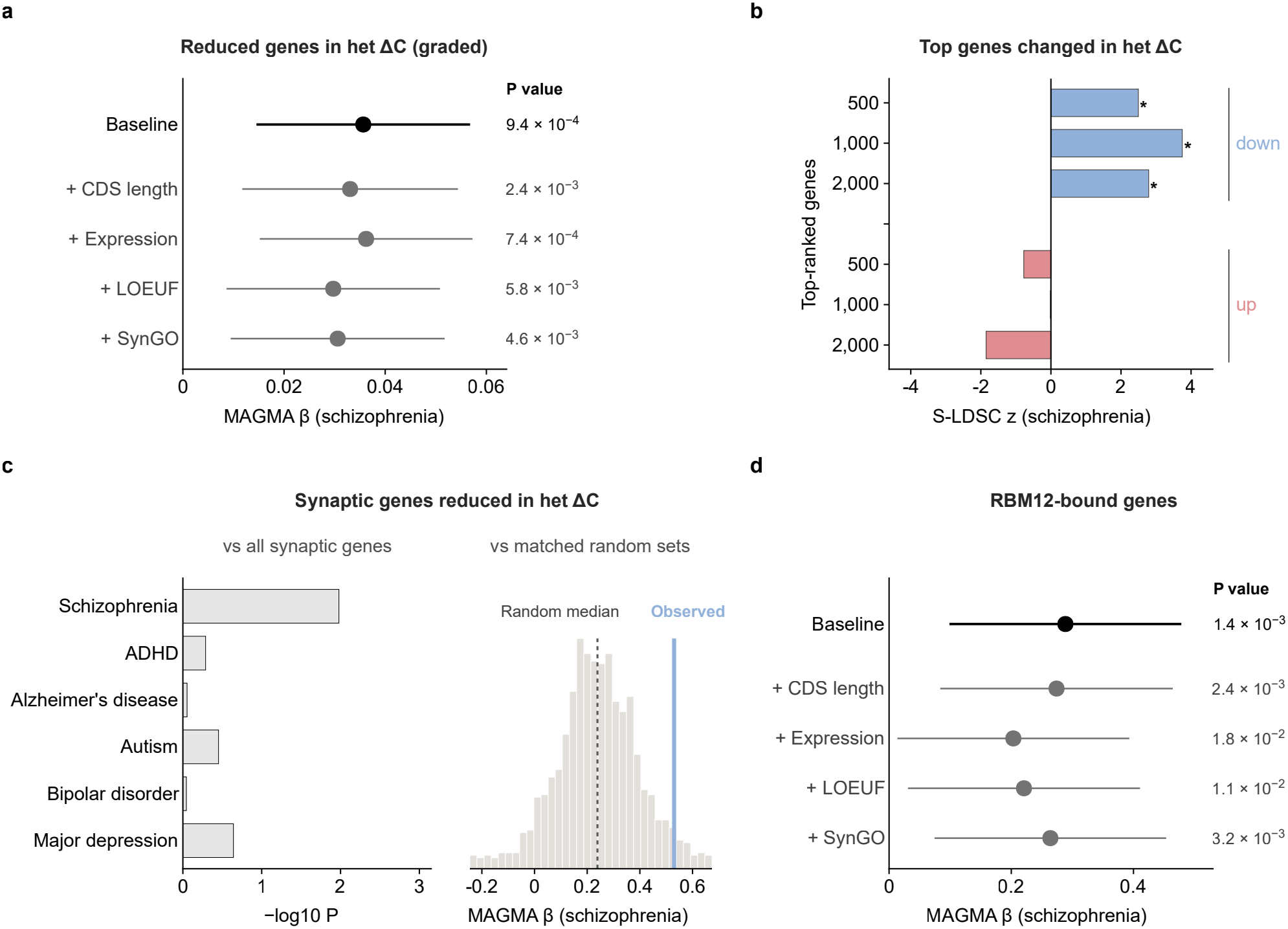
The molecular consequences of the *Rbm12* truncation converge with schizophrenia genetics. Schizophrenia common-variant association from the PGC3 GWAS was compared with the het ΔC expression response in P0 brain (WT, *n* = 6; het ΔC, *n* = 10; Fig. 3) (**a**–**c**) and with RBM12-bound genes (eCLIP; Fig. 2) (**d**). The two mouse gene sets were analyzed separately; no causal sequence from binding to expression change to risk is implied. **a**, MAGMA gene-property analysis of gene-level schizophrenia association against the het ΔC expression-change score (sign of the log₂ fold change × −log₁₀ *P*, negative for downregulation, truncated at the 1st and 99th percentiles; 13,146 genes; Methods). Points and bars, standardized β and 95% CI plotted with sign reversed so positive values indicate stronger association with downregulation (as-run β in Source Data); black, standard model; grey, the same model conditioned on coding-sequence length (+ CDS length), mean brain expression (+ Expression), loss-of-function constraint (+ LOEUF) or synaptic annotation (+ SynGO); two-sided *P* at right. **b**, Stratified LD-score regression of schizophrenia SNP heritability on the regions surrounding the 500, 1,000 and 2,000 most downregulated (blue) and most upregulated (red) genes, conditional on baseline annotations and a brain-expressed ortholog control annotation. Bars, regression coefficient *z*; *adjusted *P* < 0.05 across the six sets (one-sided coefficient test, Benjamini–Hochberg). Permutation and conditioning analyses are shown in Supplementary Fig. 10. **c**, Schizophrenia association of the SynGO-annotated genes downregulated in het ΔC, against two references. Left, association of these 74 genes with six traits from a MAGMA model that enters this set, all SynGO genes (*n* = 1,266) and brain expression as competing predictors (12,730 genes for schizophrenia; 12,683–12,729 for the other traits). Bars, −log₁₀ *P* (one-sided). Schizophrenia *P* = 0.010, *q* = 0.063 (Benjamini–Hochberg across the six traits); within-litter permutation *P* = 0.037; other traits, *P* = 0.23–0.90. Right, MAGMA β for schizophrenia of the same genes (blue line; 75 genes analyzed in this model, which does not require an expression value) compared with 1,000 random subsets of the other SynGO genes matched in size and in mouse brain expression decile (grey histogram; 78 genes drawn per subset, 69–78 analyzed); dashed line, median of the random subsets. Standard MAGMA model, all genes as background; empirical *P* = 0.022. **d**, MAGMA competitive gene-set analysis of RBM12-bound genes against the PGC3 GWAS (169 genes in a 13,146-gene universe). Points, β as returned by MAGMA; bars, 95% CI; black, standard model; grey, conditioned on the covariates in **a**; one-sided *P* at right. Source data are provided as a Source Data file.

Because synaptic genes are broadly implicated in schizophrenia risk, we next asked whether synaptic genes downregulated in het ΔC brain showed stronger schizophrenia association than synaptic genes in general. In a joint MAGMA model accounting for all SynGO genes and brain expression, the SynGO-annotated genes downregulated in het ΔC (74 of 78 human orthologs evaluable) showed excess schizophrenia association beyond synaptic genes in general (*P* = 0.010; within-litter permutation *P* = 0.037; six-trait *q* = 0.063; Fig. 6c), whereas no enrichment was detected for ADHD, Alzheimer’s disease, autism, bipolar disorder or major depression (*P* = 0.23–0.90). Consistently, these downregulated synaptic genes (75 genes analyzed) showed stronger schizophrenia association than randomly drawn sets of other synaptic genes of the same size and brain expression level (empirical *P* = 0.022; Fig. 6c). Thus, the synaptic genes downregulated in het ΔC brain tend to show stronger schizophrenia common-variant association than comparable synaptic genes.

Finally, we asked whether genes encoding RBM12-bound transcripts identified by eCLIP (Fig. 2) were also associated with schizophrenia common-variant risk. The 169 bound genes with brain-expressed human orthologs were enriched for gene-level schizophrenia association (MAGMA competitive test, β = 0.29, *P* = 1.4 × 10⁻³; Fig. 6d), and this enrichment persisted after separate adjustment for coding-sequence length, mean brain expression, loss-of-function constraint or synaptic annotation (*P* = 2.4 × 10⁻³ to 1.8 × 10⁻²).

Together, these findings show that both het ΔC-downregulated genes and RBM12-bound transcripts converge with the common-variant genetic architecture of schizophrenia, linking a familial psychosis-associated mutation to broader disease-associated molecular pathways.

## Discussion

Building on a familial *RBM12* truncation that segregates with psychosis,^22^ we modeled the heterozygous patient genotype at the endogenous mouse *Rbm12* locus and defined its consequences for RNA regulation, neuronal structure and behavior in vivo. In neonatal brain, RBM12 bound synaptic transcripts preferentially at 5′UTRs and splice-proximal exonic regions, where fewer reproducible peaks were detected for the truncated protein, and het ΔC mice already displayed altered RNA processing and downregulation of a synaptic gene program converging with schizophrenia polygenic risk at birth. By contrast, dendritic and spine deficits emerged in young adulthood, and selective behavioral abnormalities appeared under social and pharmacological challenge despite largely preserved baseline behavior. Together, these findings reveal how a single familial psychosis allele links nuclear RNA regulation to an early, schizophrenia-aligned synaptic vulnerability that precedes adult neuronal and behavioral dysfunction.

Our findings establish that the C-terminal region lost in the familial truncation is essential for RBM12 function in the brain in vivo. Despite a modest increase in *Rbm12* mRNA, total RBM12 protein remained comparable to WT in het ΔC brain, with full-length and truncated proteins stably co-expressed. Nevertheless, homozygous truncation severely compromises postnatal viability, and RBM12-ΔC fails to restore structural LTP in RBM12-depleted neurons. These results extend earlier observations in cultured human cells, where familial RBM12 truncations failed to restore G-protein-coupled receptor (GPCR)/cAMP signaling.^52^ Notably, whereas complete RBM12 loss or homozygous truncation is largely lethal at birth, het ΔC mice retain normal gross brain architecture and most baseline behaviors. Even a gene indispensable for postnatal survival can therefore establish a selective, latent vulnerability at heterozygous dosage without global neurodevelopmental failure. To our knowledge, our eCLIP data provide the first in vivo profile of endogenous RBM12 binding in the brain, mapping binding peaks preferentially to 5′UTRs and splice-proximal exonic regions of synaptic transcripts. Although RBM12 also binds preferentially at 5′UTRs in primary human erythroblasts,^32^ the bound genes differ between cell types, indicating cell-type-specific target regulation. The reduced representation of 5′UTR and splice-proximal peaks in homo ΔC suggests that the C-terminal region contributes to RNA recognition or recruitment to RNA-processing complexes, consistent with reports that RBM12 localizes to nuclear speckles and interacts with the spliceosomal U5 snRNP in human cells,^33^ although whether the truncation disrupts these interactions remains to be determined.

Because the truncated protein is expressed in the brain, the heterozygous phenotypes could in principle reflect reduced normal RBM12 function, additional effects of the truncated protein or both. Nevertheless, several lines of evidence support partial loss of RBM12 function as the predominant mechanism. Compared with homo KO, homo ΔC showed milder developmental lethality and more moderate transcriptomic and splicing changes, both homo ΔC and het ΔC shifted in the same direction as complete RBM12 loss, and both the failure of RBM12-ΔC to rescue structural LTP and the delayed dendritic and spine deficits in het ΔC aligned with RBM12 knockdown. Additional gain-of-function or dominant-negative effects of the truncated protein on specific functions cannot, however, be fully excluded. Our experimental strategy of pairing the familial truncation allele with a matched null allele at the same locus proved particularly informative in this study. This design distinguishes partial, domain-specific loss of function from complete gene ablation while providing a homozygous reference frame to detect subtle, directionally concordant molecular changes at heterozygous dosage.

In het ΔC neonatal brain, RBM12 perturbation produced a modest yet highly selective downregulation of synaptic genes, including glutamate receptor subunits (*Grin1*, *Grin3a* and *Grid1*) and components of the synaptic vesicle-release machinery (*Vamp2*, *Stx1b*, *Stxbp1*), and disrupted pre-mRNA processing across distinct mechanisms, as validated for intron retention in *Glcci1* and alternative exon usage in *Gna13* and *Rasgrf1*. These findings align with neuronal splicing programs that specify synaptic properties^53^ and are misregulated in neurodevelopmental disorders.^54,55^ Although our RNA-binding and splicing analyses do not establish direct RBM12 regulation of each identified event, large-scale eCLIP and depletion studies show that many RBP-dependent transcriptomic and splicing changes occur without detectable binding at the affected locus, reflecting extensive indirect regulation.^56^ Nevertheless, the RBM12-binding profile connects independently to disease genetics. Furthermore, although bulk whole-brain profiling does not resolve cell-type specificity, RBM12 depletion in individual cortical neurons was sufficient to alter dendritic and spine morphology, supporting a cell-autonomous neuronal requirement for RBM12.

The convergence of both het ΔC-downregulated genes and RBM12-bound transcripts with schizophrenia common-variant genetics links an exceptionally rare familial mutation to the polygenic architecture of sporadic disease. Both associations persisted after adjustment for general synaptic annotation (SynGO), and within synaptic genes, het ΔC-downregulated synaptic genes tended to show stronger schizophrenia association than size- and expression-matched synaptic subsets. This suggests preferential convergence onto this RBM12-dependent neonatal synaptic RNA program rather than generic synaptic enrichment, without corresponding enrichment across five other neuropsychiatric and neurodegenerative disorders. Human genetic studies have implicated both synaptic proteins and nuclear regulators of gene expression in schizophrenia,^10,12^ alongside widespread transcript isoform dysregulation in postmortem brain.^25^ Our findings provide insight into how such nuclear RNA-regulatory mechanisms connect to the shared synaptic pathways long hypothesized to underlie schizophrenia risk.^57^ Recent functional studies of schizophrenia risk genes have linked the chromatin regulator SETD1A^58^ and heterozygous loss of the splicing factor *Srrm2*^59^ to synaptic networks. Our study extends this line of work to RBM12, an underappreciated nuclear RNA-binding protein whose endogenous familial truncation perturbs a schizophrenia-aligned neonatal synaptic RNA program already at birth.

Despite this early molecular perturbation, overt structural and behavioral deficits in het ΔC mice were observed later in life. In cortical neurons, spine dimensions shifted from a transient increase at 3 weeks to reduced length and volume alongside decreased dendritic complexity by 12 weeks. Dendritic spine pathology is among the most consistent structural findings in the prefrontal cortex of individuals with schizophrenia,^60,61^ and altered spine structure is a shared consequence of psychiatric risk genes in mice.^62–64^ This stage- and context-dependent trajectory conceptually parallels the clinical onset of psychosis in late adolescence or early adulthood^5^ and its association with stressful life events.^65^ Whereas earlier work linked delayed adult deficits to prenatal DISC1 knockdown in mice^66^ or inferred fetal chromatin signatures retrospectively from adult human postmortem cortex,^67^ our model demonstrates that an endogenous familial psychosis allele at heterozygous dosage establishes a schizophrenia-aligned synaptic RNA perturbation at birth that precedes adult structural and behavioral phenotypes.

Consistent with the subclinical psychiatric and neuropsychological traits reported in unaffected *RBM12* truncation carriers,^22^ biological effects of the allele can manifest even in the absence of overt psychosis. Clinically, unlike syndromic neurodevelopmental or neurodegenerative disorders marked by severe baseline impairment and prominent brain pathology, schizophrenia and related psychoses lack gross neuropathology and leave most fundamental behavioral and motor capacities intact, suggesting that genetic risk acts through circumscribed, and potentially subtle, biological perturbations rather than severe global brain dysfunction. In line with dimensional frameworks in psychiatry,^68^ the selective shifts in social interaction, dominance and sensitivity to NMDA-receptor blockade in het ΔC mice are better viewed as behavioral dimensions shared across psychotic disorders than as features of a single diagnostic category. The preservation of broad baseline behaviors alongside selective challenge-induced phenotypes may relate to the incomplete penetrance observed in human carriers, who do not necessarily develop psychosis. Complementing case–control genetic studies that primarily link loci or genes to clinical diagnosis, patient-matched het ΔC mice provide a pedigree-anchored in vivo model to investigate the biological vulnerability conferred by a specific psychosis allele beyond diagnostic status.

NMDA-receptor signaling provides a plausible link between the neonatal molecular phenotype and adult behavioral hypersensitivity to MK-801. At birth, het ΔC brain showed downregulation of the obligatory NMDA-receptor subunit gene *Grin1* alongside *Grin3a*, together with shifted isoform usage in *Rasgrf1*, which couples NMDA receptors to downstream ERK signaling.^44,45^ Consistent with a developmental origin for NMDA-receptor hypofunction, reduced *Grin1* expression produces schizophrenia-related behaviors in mice,^69^ and ablating NMDA receptors in cortical interneurons during early postnatal life, but not after adolescence, triggers delayed adult behavioral deficits.^70^

Several caveats warrant consideration. Although our findings prioritize early synaptic RNA dysregulation as a candidate upstream vulnerability, it remains to be determined whether these neonatal RNA changes directly drive the later neuronal and behavioral phenotypes and how cell-type-specific mechanisms operate in the adult brain. Nevertheless, our knockdown and rescue experiments establish cell-autonomous neuronal requirements for RBM12 in dendritic and spine morphology and for its C-terminus in structural plasticity, and the het ΔC model provides a tractable in vivo platform to resolve these outstanding questions.

Together, our findings link altered RBM12–RNA binding, neonatal synaptic RNA dysregulation converging with schizophrenia polygenic risk, age-dependent neuronal structural deficits and context-dependent adult behavioral phenotypes. We propose that this pedigree-anchored, patient-matched het ΔC model captures a genetically defined vulnerability state in which early molecular disruption coexists with preservation of many baseline functions, paralleling a key clinical feature of human schizophrenia and related psychoses. More broadly, this model provides experimental access to the biological consequences of a psychosis risk allele beyond the presence or absence of overt psychiatric illness.

## Methods

### DNA constructs

The β-actin (*Actb*)-targeting sgRNA construct was generated as described previously.^47^ The following plasmids were purchased from Addgene: pCAG-PBase (#40972), LiOn-CAG∞RFP (#154019), pB-CAGGS-dCas9-KRAB (#110822) and pB-CAGGS-dCas9-KRAB-MeCP2 (#110824). pCAG-mEGFP was generated by subcloning mEGFP (Addgene #18696) into a pCAG vector. A custom single-stranded oligodeoxynucleotide (ssODN) donor for HA knock-in by homology-directed repair (HDR) was purchased from Integrated DNA Technologies. For CRISPR interference (CRISPRi)-mediated *Rbm12* knockdown, sgRNAs targeting *Rbm12* for dSpCas9 or dSaCas9 were selected using CRISPick (Broad Institute; sequences in Supplementary Table 1), and annealed oligonucleotides were ligated into a U6-sgRNA expression vector (pUC57-U6-sgRNA(*Rbm12*)) or a dSaCas9 sgRNA scaffold derived from pX602 (Addgene #61593). To generate PB-CAG-dSaCas9-KRAB-U6-sgRNA(*Rbm12*), PCR-amplified fragments of dSaCas9-KRAB (derived from Addgene #106219) and U6-sgRNA(*Rbm12*) were inserted into the piggyBac backbone (Addgene #110824). For RBM12 rescue experiments, the full-length mouse *Rbm12* coding sequence was synthesized (GENEWIZ) and cloned into a pCAGGS-based expression vector carrying an N-terminal 3×HA tag (pCAG-3HA-Rbm12); the C-terminally truncated rescue construct (pCAG-3HA-Rbm12-ΔC) was generated from the full-length construct.

### Mice

All animal care and experiments were conducted in accordance with the Singapore Animals and Birds Act, Animals and Birds (Care and Use of Animals for Scientific Purposes) Rules 2004 and approved by the SingHealth Institutional Animal Care and Use Committee (protocol nos. 2019/SHS/1474, 2022/SHS/1744 and 2023/SHS/1791). Mice were bred and maintained in the Duke-NUS animal facility. Mice used for behavioral testing were housed at the Joint Usage/Research Center for Genes, Brain and Behavior, Center for Medical Science, Fujita Health University (see Behavioral analysis). All mice were housed under a 12-h light/dark cycle with food and water ad libitum. The day on which the vaginal plug was detected was designated as embryonic day 0 (E0). The first 24 h after birth was referred to as postnatal day 0 (P0). Dorsal skin lesions were recorded during routine colony health monitoring of het ΔC and WT mice housed in the Duke-NUS vivarium. Mice were group-housed by sex after weaning (typically 2–5 mice per cage) or singly housed when required for breeding, and adult mice aged 3 months to 2 years were visually inspected for the presence of dorsal skin lesions.

H11^Cas^^9^ mice on a C57BL/6J background and ICR (Swiss Webster) mice were acquired from The Jackson Laboratory or Taconic Biosciences. To generate *Rbm12* KO (*Rbm12*^−/−^) mice (CARD ID: 3149, Center for Animal Resources and Development, Kumamoto University), we induced CRISPR–Cas9-mediated deletion of the exon-3 coding sequence in fertilized C57BL/6N eggs by electroporation using two flanking guide RNAs (Supplementary Table 1), and transferred the embryos into the uteri of pseudopregnant ICR females. *Rbm12* knock-in (*Rbm12*^G857X/+^) mice were generated by Cyagen Biosciences. Briefly, Cas9 mRNA, *in vitro*-transcribed sgRNAs and a donor oligonucleotide (Supplementary Table 1) introducing the G857X (GGA to TGA) point mutation together with a silent mutation (CCT to CCA) to prevent recutting were co-injected into fertilized C57BL/6N eggs, which were transferred into surrogate mothers. Both lines were maintained by heterozygous intercrosses.

For *in utero* electroporation at E14 (for both dendritic arborization and endogenous HA-β-actin dendritic spine knock-in), mosaic RBM12 knockdown experiments used embryos from H11^Cas^^9^ males mated with ICR females, whereas het ΔC versus WT comparisons used embryos from *Rbm12*^G857X/+^ males mated with ICR females. Organotypic hippocampal slice cultures were prepared from P5–P6 pups obtained from ICR/C57BL/6N breeding pairs (for CRISPRi knockdown and rescue) or C57BL/6N females mated with *Rbm12*^G857X/+^ males (for het ΔC versus WT experiments).

### Behavioral analysis

Behavioral testing was carried out at the Joint Usage/Research Center for Genes, Brain and Behavior in the Center for Medical Science at Fujita Health University, accredited by the Ministry of Education, Culture, Sports, Science and Technology (MEXT) of Japan, and was approved by the Institutional Animal Care and Use Committee of Fujita Health University (protocol nos. AP24027, APU25106 and APU25106-MD1). Het ΔC mice (*Rbm12*^G857X/+^) and WT littermates were group-housed four per cage, two of each genotype and all of the same sex, in plastic cages with paper chips for bedding, under a 12-h light/dark cycle (lights on at 7:00) at 23 ± 2 °C with food and water ad libitum. Sixteen mice of each genotype and sex were tested (64 in total). Mice were subjected to a battery of behavioral tests in the following order (mean age at the start of each test in parentheses): general health and neurological screen (16.4 weeks), light/dark transition (17.8 weeks), open field (19.6 weeks), elevated plus maze (21.7 weeks), hot plate (23.2 weeks), social interaction (23.8 weeks), rotarod (24.9 weeks), three-chamber social approach (25.9 weeks), acoustic startle response/prepulse inhibition (28.0 weeks), Porsolt forced swim (30.0 weeks), T-maze forced alternation (32.9 weeks), open field with MK-801 (51.1 weeks), Barnes maze (59.6 weeks), tail suspension (69.2 weeks), contextual and cued fear conditioning (70.4 weeks), and home cage social interaction (77.4 weeks), as previously described.^71,72^ After each test, the floors and walls of the apparatus were cleaned with hypochlorous acid water and 70% ethanol to prevent bias from olfactory cues. Tests were performed between 9:00 and 17:00. The open field tests, which provide the data in Fig. 1j–l, are described below; detailed procedures for the other tests (Supplementary Figs. 2–4; additional MK-801 measures in Supplementary Fig. 5) are given in Supplementary Methods.

#### Open field test

Locomotor activity was measured in an open field with the VersaMax activity monitoring system (Accuscan Instruments). The arena was acrylic with transparent walls and a white floor (40 × 40 × 30 cm), and the center area, defined as 20 × 20 cm, was illuminated at 100 lx. Each mouse was placed in a corner and allowed to explore freely for 120 min. Distance traveled, vertical activity (rearing, counted as photobeam interruptions), time spent in the center area and stereotypic counts (beam-break counts for stereotyped behaviors) were calculated for each 5-min block.

#### Open field test with MK-801

Sensitivity to NMDA-receptor blockade was assessed in the same open field apparatus. Each mouse was placed in the arena and recorded for 60 min, (+)-MK-801 hydrogen maleate (0.2 mg kg⁻¹; M107, Sigma-Aldrich) or saline (Otsuka Normal Saline, Otsuka Pharmaceutical) was then administered intraperitoneally, and recording continued for a further 130 min (120 min of post-injection observation and 10 min of spare recording). The 120 min after injection (blocks 13–36) were analyzed; the final 10 min of recording were not. MK-801- and saline-treated mice were run in parallel in the same session, with eight mice per genotype, sex and treatment (one mouse of each genotype per treatment in each home cage). Distance traveled, vertical activity, time spent in the center area and stereotypic counts were calculated for each 5-min block as in the drug-free open field test. Genotype × drug × time repeated-measures ANOVAs were performed on the post-injection blocks for both sexes combined (with sex as a factor) and for each sex separately. Simple effects of genotype within each drug group were tested by genotype × time repeated-measures ANOVA, with Bonferroni correction for the two drug groups.

#### Tube test

Social dominance was assessed with the tube test.^73^ Male mice (7–10 months old) were group-housed with littermates of the same genotype (2–4 mice per cage) and tested against unfamiliar mice of the other genotype from different cages. A transparent acrylic tube (30 cm long, 3.5 cm inner diameter) was fixed to the bench. During habituation (3 d), the tube was placed in each home cage for 1–2 min per day. During training (2 d), each mouse walked through the tube 10 times per day, 5 times from each end. For testing (1 d), two mice were introduced into opposite ends of the tube and released simultaneously once both were fully inside the tube to face each other. A trial ended when one mouse was pushed out of the tube or retreated voluntarily, and the mouse that remained was scored as the winner. If neither mouse retreated within 2 min, the trial was scored as a draw. After each trial, mice were returned to their home cage and rested for at least 2 min before the next trial. The tube was cleaned with 70% ethanol between trials. Social dominance was quantified for each mouse as the number of wins across decided trials (excluding draws), and genotypes were compared at the mouse level using a two-sided exact Mann–Whitney *U* test (*n* = 8 mice per genotype).

### Western blot

For protein extraction, mouse brains were dissected in ice-cold HBSS (Gibco, Thermo Fisher Scientific), homogenized in ten volumes of RIPA buffer (50 mM Tris, pH 8.0, 150 mM NaCl, 1.0% Triton X-100, 0.5% sodium deoxycholate, 0.1% SDS) containing protease inhibitor cocktail (03969-21, Axil Scientific), agitated at 4 °C for 15 min, and sonicated for 2 min (50% amplitude, 10 s on/off cycles). Lysates were centrifuged at 17,000*g* for 10 min at 4 °C, and solubilized proteins were quantified by BCA assay and denatured in Laemmli sample buffer (4% SDS, 10% 2-mercaptoethanol, 20% glycerol, 0.004% bromophenol blue, 0.125 M Tris-HCl) containing 200 mM DTT. Protein (20 µg) was separated at 120 V on 4–20% precast polyacrylamide gels (Mini-PROTEAN TGX, #4568094, Bio-Rad), transferred to PVDF membranes (Immun-Blot, #1620177, Bio-Rad) and blocked in 5% skim milk (Bio Basic) in TBST (1st BASE). Membranes were incubated overnight at 4 °C with primary antibodies against RBM12 (HPA043621, Prestige Antibodies, Sigma-Aldrich; 1:1,000) and GAPDH (MAB374, Sigma-Aldrich; 1:1,000) in blocking buffer. After three washes in TBST, membranes were incubated with HRP-conjugated secondary antibodies (anti-rabbit NA934-1ML or anti-mouse NA931-1ML, 1:5,000, Sigma-Aldrich) in blocking buffer for 1 h at room temperature, followed by three washes in TBST. Chemiluminescence was detected using ECL Western Blotting Substrate (Thermo Scientific) on an ImageQuant LAS 4000 (GE Healthcare) and quantified in Image Lab software (Bio-Rad).

### Cell lines

Neuro-2a cells (ATCC) were maintained in high-glucose Dulbecco’s modified Eagle medium (DMEM, Gibco) supplemented with 10% heat-inactivated fetal bovine serum (FBS, Gibco), 1% penicillin–streptomycin (HyClone) and 2 mM L-glutamine (Gibco) at 37 °C in a humidified atmosphere with 5% CO_2_. Cells were passaged every 2–3 days at 70–80% confluency using 0.5 mM EDTA (Sigma-Aldrich). For CRISPRi validation, Neuro-2a cells were transfected with dSpCas9-KRAB or dSaCas9-KRAB and *Rbm12*-targeting sgRNA constructs using Lipofectamine 2000 (Invitrogen) according to the manufacturer’s instructions.

### Immunofluorescence

For adult brain tissue preparation, mice under deep pentobarbital anesthesia were transcardially perfused with 4% paraformaldehyde in 0.1 M phosphate buffer (4% PFA/PB, pH 7.4), and brains were post-fixed in 4% PFA/PB overnight at 4 °C. P0 brains were drop-fixed in 4% PFA/PB overnight at 4 °C. After rinsing in PBS, coronal sections (50 or 100 µm for adult brains; 200 µm for P0 brains) were cut using a vibratome (VT1200, Leica). Neuro-2a cells on coverslips were fixed in 4% PFA in PBS for 15 min at room temperature. For immunostaining, sections or cells were permeabilized and blocked in blocking buffer (0.3% Triton X-100, 5% normal goat serum, 2% BSA in PBS) and incubated overnight at 4 °C with primary antibodies: rabbit anti-RBM12 (HPA043621, Prestige Antibodies, Sigma-Aldrich), rabbit anti-RFP (600-401-379, Rockland), rabbit anti-HA (3724S, 1:1,000, Cell Signaling Technology), mouse anti-HA (901501, 1:1,000, BioLegend), rabbit anti-Cux1 (11733-1-AP, 1:1,000, Proteintech), chicken anti-GFP (AB16901, 1:1,000, Millipore) and guinea pig anti-NeuN (ABN90P, 1:1,000, Millipore). After washing in PBS, Alexa Fluor-conjugated secondary antibodies (1:2,000, Invitrogen) were applied, followed by PBS washes and mounting with Fluoromount-G containing DAPI (Invitrogen). Images were acquired using confocal laser-scanning microscopes (LSM710, Zeiss; TCS SP8, Leica) or a spinning-disk confocal microscope (IXplore SpinSR, Olympus), and processed in Zen 2012 (Zeiss) and Fiji/ImageJ (https://imagej.net/software/fiji/).

### Cortical layer thickness and neuronal density quantification

Confocal images of the somatosensory cortex were segmented into cortical layers based on the distribution and density of Cux1 (layers II–IV) and NeuN labeling in Fiji/ImageJ. For P0 brains, the thickness of layer I, layers II–VI and the intermediate/ventricular zone (IZ/VZ) was measured in Fiji/ImageJ. For adult (P28) brains, the area of each cortical layer (layers I– V) was measured in Fiji/ImageJ, NeuN^+^ neurons were counted using Cellpose,^74^ and neuronal density was calculated by dividing the number of NeuN^+^ neurons by the layer area.

### Dendritic arborization and spine morphological analysis

Confocal z-stack images of layer II/III pyramidal neurons in the somatosensory cortex were reconstructed in 3D using Imaris (Oxford Instruments). In mosaic knockdown brains, RBM12-depleted neurons and neighboring non-depleted control neurons within the same specimen were identified by RBM12 immunostaining (with GFP co-expression marking transfected cells). For dendritic arborization analysis, RFP^+^ layer II/III pyramidal neurons were traced using the Filament Tracer function, and 3D Sholl analysis was performed by counting dendritic intersections with concentric spheres centered on the soma at 5-µm increments up to 200 µm using the Filament Sholl Analysis XTension. Sholl curves were analyzed with linear mixed-effects models in R (nlme v3.1.170) with neuron as a random intercept and a first-order autoregressive (AR(1)) correlation structure across radii (≥ 5 neurons per group; *F*-tests). Total dendritic intersections were compared by two-sided unpaired *t*-tests with Welch’s correction. For spine morphological analysis, endogenous HA-β-actin-labeled spines on HA^+^ layer II/III pyramidal neurons were reconstructed with Filament Tracer, and dendritic spine skeletal length and volume were quantified automatically in Imaris.

### Organotypic hippocampal slice cultures and transfection

Organotypic hippocampal slice cultures were prepared as described previously.^75,76^ Briefly, 400-µm coronal hippocampal slices were cut using a McIlwain tissue chopper, placed on hydrophilic PTFE membranes (Millipore) and maintained in culture medium containing MEM (Gibco), 25% horse serum (Gibco), 25% HBSS with Ca^2+^ and Mg^2+^ (24020117, Gibco), 2 mM GlutaMAX and 6 mg ml⁻¹ D-glucose at 37 °C in a 5% CO_2_ humidified incubator. Culture medium was exchanged every other day. At 7–9 days *in vitro* (DIV), slices were biolistically transfected using 1.6-µm gold particles coated with plasmid DNA (30–50 µg total DNA onto 8–11 mg gold particles) and imaged at DIV14–17. For RBM12 knockdown, neurons were co-transfected with pCAG-mEGFP, pB-CAGGS-dCas9-KRAB-MeCP2 and pUC57-U6-sgRNA(*Rbm12*); for rescue experiments, full-length RBM12 (pCAG-3HA-Rbm12) or truncated RBM12-ΔC (pCAG-3HA-Rbm12-ΔC) was co-transfected with these knockdown constructs (10 µg of each plasmid); WT and het ΔC slices were transfected with pCAG-mEGFP alone. Transfected CA1 pyramidal neurons were selected for imaging.

### Two-photon glutamate uncaging

Two-photon fluorescence imaging and glutamate uncaging were performed on a custom-built two-photon microscope as previously described.^48,77^ Imaging was performed using a Ti:sapphire laser (InSight X3 Dual, Spectra-Physics) tuned to 920 nm (1.4–1.6 mW measured below the objective). Fluorescence emission was collected through a 60×, 1.0 NA objective (Olympus), split with a 565-nm dichroic mirror, passed through emission filters (ET520/60M-2P for green and ET620/60M-2p for red, Chroma), and detected with low-transit-time-spread photomultiplier tubes (H7422-40p, Hamamatsu). Structural plasticity of dendritic spines in organotypic slice cultures was induced using a second Ti:sapphire laser (MaiTai, Spectra-Physics) tuned to 720 nm (8 mW at the objective) to uncage 4-methoxy-7-nitroindolinyl-caged L-glutamate (MNI-caged glutamate, HelloBio) ∼0.5 µm from the target spine using a 30-pulse, 0.5-Hz train. Experiments were performed at ∼28 °C (monitored by a TC-344B heater controller, Warner Instruments) in perfused Mg^2+^-free artificial cerebrospinal fluid (ACSF) containing (in mM): 127 NaCl, 2.5 KCl, 25 NaHCO_3_, 1.25 NaH_2_PO_4_, 4 CaCl_2_, 25 glucose, 0.001 tetrodotoxin (HelloBio) and 2 MNI-caged L-glutamate, bubbled with 95% O_2_ / 5% CO_2_. Secondary apical dendritic branches of CA1 pyramidal neurons at DIV14–17 were imaged for a 5-min baseline before uncaging and monitored continuously for 30 min after stimulation.

### Structural LTP analysis

Time-lapse images were processed in FLIMage. Baseline intensity was calculated as the mean of six frames acquired over 5 min before uncaging. Regions of interest (ROIs) were manually drawn around the stimulated spine, an adjacent unstimulated spine and their parent dendritic shaft, and background-subtracted integrated fluorescence intensities were extracted. Spine volume change (ΔVolume%) was calculated as (Intensity*_t_* − Intensity_Baseline_)/Intensity_Baseline_ at each time point *t*. The sustained phase was defined as the mean of the last three frames (26.8–30.8 min after uncaging onset in knockdown and rescue experiments; 24–30 min in the heterozygous experiment), and the transient phase was defined as the mean of five frames immediately after uncaging (∼1.3–1.9 min) minus the sustained level.^78^

Statistical analysis followed Harward et al.^77^. Normality of sustained-phase spine volume changes was assessed using the Shapiro–Wilk test. Because non-transformed sustained responses were not normally distributed, values were log-transformed (ln(*V*/*V*_0_)), after which all datasets conformed to normality. Stimulated spines were compared between conditions (knockdown, rescue and heterozygous experiments) using two-sided unpaired *t*-tests, and stimulated versus adjacent spines within each condition were compared using two-sided paired *t*-tests; homoscedasticity was assessed by an *F*-test, and Welch’s correction was applied when variances were unequal. All comparisons were confirmed on the original non-transformed data using two-sided Wilcoxon rank-sum (unpaired) or Wilcoxon signed-rank (paired) tests. Transient-phase responses, some of which were below −100%, were compared on non-transformed values using the same parametric and non-parametric tests. Data are presented as mean ± s.e.m. of non-transformed values, with *n* reported as spines/neurons, and analyses were performed in GraphPad Prism.

### *In utero* electroporation

*In utero* electroporation was performed at E14 as previously described.^47,79^ Pregnant mice were anesthetized with 2% isoflurane, and carprofen (5 mg kg⁻¹) was administered subcutaneously for analgesia. Following a midline abdominal incision, the uterine horns were externalized and kept moist with warm sterile saline. Plasmid DNA mixed with Fast Green (Sigma-Aldrich) was injected (1–2 µl) into the lateral ventricle of each embryo using a glass capillary micropipette. For mosaic RBM12 knockdown, the DNA mixture contained LiOn-CAG∞RFP, pCAG-PBase, pCAG-mEGFP and the *Rbm12* CRISPRi knockdown constructs (for dendritic arborization), or the β-actin-targeting sgRNA construct, the HA-tag HDR ssODN, pCAG-mEGFP, pCAG-PBase and PB-CAG-dSaCas9-KRAB-U6-sgRNA(*Rbm12*) (for endogenous HA-β-actin dendritic spine labeling in H11^Cas^^9^-expressing embryos). For het ΔC versus WT comparisons, the DNA mixture contained pCAG-mEGFP, pCAG-PBase, LiOn-CAG∞RFP, the β-actin-targeting Cas9/sgRNA construct and the HA-tag HDR ssODN. Electric pulses (40 V, 40 ms, four pulses at 960-ms intervals) were delivered with forceps-shaped electrodes (CUY650P3, Nepa Gene) connected to an ECM 830 electroporator (BTX). The uterine horns were then returned to the abdominal cavity, the abdominal wall and skin were sutured in layers, and dams were allowed to recover on a heating pad before returning to standard housing.

### Genomic PCR and DNA sequencing

Genomic DNA was extracted from excised tail tips using the HotSHOT method (https://jacks-lab.mit.edu/protocols/dna_isolation_hot_shot_method.html). PCR amplification was performed with primers listed in Supplementary Table 2 using Ex Taq DNA polymerase (Takara Bio) on a C1000 Touch Thermal Cycler (Bio-Rad). For genotyping the *Rbm12*^G857X/+^ line, PCR products were digested with DdeI (New England Biolabs). Products were resolved on 2% agarose gels stained with SYBR Safe DNA Gel Stain (Invitrogen). For sequence verification, PCR products were purified using the QIAquick Gel Extraction Kit (Qiagen) and analyzed by Sanger sequencing.

### RNA isolation, quantitative PCR, and semi-quantitative PCR

Total RNA was extracted from whole mouse brain (and from Neuro-2a cells for CRISPRi validation) using the RNeasy Plus Kit (Qiagen). Complementary DNA (cDNA) was synthesized using ReverTra Ace qPCR RT Master Mix (Toyobo). Quantitative PCR (qPCR) reactions were run in technical triplicates using primers listed in Supplementary Table 2 and qPCRBIO SyGreen Mix (PCR Biosystems) on a CFX96 Real-Time PCR Detection System (Bio-Rad). Relative expression was calculated by the 2^−ΔΔCt^ method normalized to tubulin alpha-1A (*Tuba1a*) in CFX Maestro software (Bio-Rad). Semi-quantitative RT-PCR (semi-qPCR) reactions were run with primers listed in Supplementary Table 2 using Ex Taq DNA polymerase (Takara Bio) on a C1000 Touch Thermal Cycler (Bio-Rad). Gel images were acquired on an iBright FL1500 Imaging System (Thermo Fisher Scientific) and quantified in Image Lab (Bio-Rad), normalizing the *Glcci1* intron amplicon to *Tuba1a* and quantifying *Gna13* alternative splicing as the isoform 2 to isoform 1 band-intensity ratio.

### eCLIP

eCLIP was performed on whole brains from P0 WT (*n* = 2) and homo ΔC (*n* = 2) mice, each with a size-matched input library, and on one WT brain with a non-immune IgG as a negative control. Frozen brains were ground, UV-crosslinked (254 nm, 400 mJ cm⁻²), lysed and partially digested with RNase I (Invitrogen), and RBM12–RNA complexes were immunoprecipitated with a rabbit anti-RBM12 antibody (A301-198A, Bethyl, directed against residues 625–675 of human RBM12, upstream of the C-terminal truncation; 10 µg of antibody per 1 ml of lysate) coupled to Protein G Dynabeads (Invitrogen); this antibody had been selected for immunoprecipitation by western blotting of RBM12 immunoprecipitates from mouse brain lysate. Subsequent library preparation and sequencing were performed by Eclipse Bioinnovations (San Diego, CA) according to the eCLIP protocol^38^: RNA fragments were ligated to a barcoded 3′ RNA adapter, complexes were resolved by SDS–PAGE and transferred to nitrocellulose, the region from the molecular weight of the target protein to 75 kDa above it was excised from both the immunoprecipitate and the input lane, RNA was eluted with proteinase K and reverse-transcribed, and cDNA was ligated to a 3′ DNA adapter carrying a 10-nt unique molecular identifier (UMI) before PCR amplification and size selection. A size-matched input library was prepared from each lysate. Libraries were sequenced on an Illumina NextSeq 2000 (single-end 72-nt reads, stranded).

Primary read processing, alignment to the mouse genome (mm10; STAR v2.7.7a) and peak calling (CLIPper) were performed by Eclipse Bioinnovations using their standard eCLIP pipeline based on the ENCODE eCLIP workflow,^38^ including UMI extraction, adapter trimming, repetitive-element removal and PCR deduplication. Clusters were normalized against the paired size-matched input, and reproducible peaks were defined by IDR ≤ 0.01 between the two animals of each genotype together with log₂ fold enrichment ≥ 3 and *P* ≤ 0.001 (Fisher’s exact or Yates’ χ² test), yielding 433 peaks in WT and 316 in homo ΔC (Supplementary Data 1). Transcript-region annotations (GENCODE, mm10) and length-normalized metagene and metaintron profiles were provided by Eclipse Bioinnovations.^56^ For splice-site distances, reproducible peaks were lifted over to mm39 and distances from peak midpoints to the nearest internal splice site of a multi-exon GENCODE vM33 transcript were computed (≤ 200 nt classed as splice-proximal). Genome-browser tracks show strand-specific coverage in reads per million (IGV 2.19.8).

For the reproducibility analyses (Supplementary Fig. 6), replicating peaks between the two RBM12 immunoprecipitations, and between each RBM12 immunoprecipitation and the IgG immunoprecipitation, were counted with the ENCODE merge_peaks pipeline at IDR ≤ 0.01 before enrichment filtering,^38^ including a read-depth-matched comparison in which the second replicate was down-sampled to the IgG library depth. Gene-region enrichment was calculated for the CDS, 3′UTR and introns of each protein-coding gene with ≥ 10 reads in every input library as library-size-normalized log₂ enrichment of each immunoprecipitation relative to its paired size-matched input, and squared Pearson correlations (*R*²) were computed between libraries. The size-matched input served as the normalization control throughout, and the IgG library served as an auxiliary negative control. Full library statistics and pairwise correlation values are provided in Supplementary Data 1.

### Bulk RNA-sequencing

#### Samples and sequencing

Two cohorts of P0 whole brains were sequenced. The homozygous cohort comprised WT (*n* = 3), homo KO (*n* = 3) and homo ΔC (*n* = 3) animals. The heterozygous cohort comprised WT (*n* = 6) and het ΔC (*n* = 10) littermates from three litters, with sex balanced across genotypes and litters. Total RNA was extracted from whole brain with the RNeasy Plus Kit (Qiagen) and its quality checked with the RNA Nano 6000 kit on a 2100 Bioanalyzer (Agilent Technologies). Libraries were prepared from 1 µg of total RNA with the TruSeq Stranded Total RNA kit (Illumina), checked with the DNA 1000 kit (Agilent Technologies) and sequenced on a NovaSeq X Plus (Illumina) with 150-bp paired-end reads by Novogene, yielding approximately 120–180 million read pairs per sample after trimming (per-sample sequencing and alignment quality metrics are provided in Supplementary Data 2).

#### Quantification

Reads were trimmed with Trimmomatic v0.39^80^ and quantified against the GENCODE vM33 transcriptome with Salmon v1.10.3^81^ in selective-alignment mode with GC-content and sequence bias correction and 100 bootstrap replicates. Transcript estimates were imported with tximport^82^ with effective-length offsets for gene-level analysis. Analyses were run in R v4.4.3 with tximport v1.34.0, DESeq2 v1.46.0, edgeR v4.4.2, limma v3.62.2, DRIMSeq v1.34.0 and stageR v1.28.0. Across all differential gene, transcript expression and transcript usage analyses, a predefined set of 16 sex-marker genes (*Ddx3y*, *Eif2s3y*, *Uty*, *Kdm5d*, *Uba1y*, *Zfy1*, *Zfy2*, *Usp9y*, *Sry*, *Gm29650*, *Xist*, *Tsix*, *Eif2s3x*, *Kdm6a*, *Kdm5c* and *Ddx3x*) was excluded from the reported results.

#### Differential gene expression

Lowly expressed genes were filtered using edgeR’s filterByExpr^83^ prior to DESeq2, and differential expression was tested with DESeq2^84^ using the Wald test and Benjamini–Hochberg-adjusted *P* < 0.05, without log-fold-change shrinkage. In the homozygous cohort, all three genotypes were fitted in a single model (∼ genotype), contrasting homo KO and homo ΔC against the shared WT controls. In the heterozygous cohort, litter was included as a covariate (∼ litter + genotype). In a sensitivity analysis including sex as an additional covariate (*n* = 15, excluding one animal whose sex could not be assigned), genotype effect estimates were unchanged (Spearman ρ = 0.95, 93% sign agreement).

#### Differential transcript expression

Transcript-level counts were adjusted for read-to-transcript ambiguity with catchSalmon (edgeR),^85^ which estimates transcript-level overdispersion from the Salmon bootstrap replicates and scales counts accordingly. Adjusted counts were filtered with filterByExpr, normalized by trimmed mean of M-values and analyzed with limma-voom^86^ and empirical-Bayes moderation (∼ genotype in the homozygous cohort; ∼ litter + genotype in the heterozygous cohort), with Benjamini–Hochberg-adjusted *P* < 0.05.

#### Differential transcript usage

Transcript abundances were imported as scaled TPM and analyzed with DRIMSeq^87^ (∼ genotype in the homozygous cohort; ∼ litter + genotype in the heterozygous cohort) after filtering for genes with ≥ 10 counts in every sample and transcripts with ≥ 10 counts and an isoform fraction ≥ 0.1 in at least as many samples as the smaller group, followed by stage-wise testing with stageR^88^ at an overall false-discovery rate of 5% (gene-level screening, transcript-level confirmation). Change in isoform fraction (ΔIF) is reported for each confirmed transcript. Sex-chromosome genes were additionally excluded from the homozygous DTU lists in Supplementary Data 2.

#### Direction concordance (Fig. 3c, d, f)

For features significantly altered in one comparison, the fraction changing in the same direction in another comparison was evaluated against 2,000 matched background draws: for each significant feature, one non-significant feature was drawn with replacement from the same expression decile (gene level, log₂(mean normalized count + 1); transcript level, average log-expression; transcript usage, mean WT isoform fraction), yielding one-sided empirical *P* = (*b* + 1)/(2,000 + 1), where *b* is the number of draws with a concordant fraction at least as large as observed.

#### Rank–rank hypergeometric overlap (Supplementary Fig. 7c, d)

Threshold-free concordance between homo KO and het ΔC transcriptional profiles was assessed using stratified rank–rank hypergeometric overlap (RRHO2 v1.0).^89,90^ Genes evaluable in both cohorts (*n* = 21,230 after excluding the 16 sex-marker genes and genes with undefined *P* values) were ranked by signed −log₁₀ *P* (sign of log₂ fold change × −log₁₀ unadjusted DESeq2 Wald *P*, computed from the Wald statistic for genes with *P* below floating-point precision). Analyses were run in the stratified four-direction layout with the default step size (⌈√*N*⌉ = 146 genes), a 10% boundary strip and local unadjusted hypergeometric tests. For the synaptic subset, the same scores were re-ranked within the 1,495 SynGO-annotated genes (2024 release) present in the common universe (step size 39). To avoid the *N* + 1 population-size convention in RRHO2, grid-cell hypergeometric *P* values were recomputed with the exact population size *N*; color denotes −log₁₀ unadjusted *P* on independent scales per panel.

### Gene Ontology and SynGO enrichment

Over-representation of Gene Ontology (GO) terms was tested with the PANTHER Overrepresentation Test (released 2024-08-07; GO Ontology database released 2026-04-28)^91^ using Fisher’s exact test with false-discovery-rate (FDR) correction. The reference list was the set of genes tested in the corresponding RNA-seq dataset: the 21,915 genes tested in the P0 homozygous-cohort RNA-seq for RBM12-bound genes (Fig. 2d), and the 21,543 genes tested in the P0 het ΔC RNA-seq for genes downregulated in het ΔC (Fig. 3g). RBM12-bound genes were the 205 genes with a reproducible WT eCLIP peak, of which 198 were tested after splitting multi-gene annotations and removing genes absent from the reference list. GO cellular-component (Fig. 2d) or biological-process (Fig. 3g) terms with 10–1,000 annotated genes and FDR < 0.05 were considered, and the ten most significant terms are shown, ordered by gene ratio (the fraction of input genes annotated to the term). Synaptic annotation of RBM12-bound genes (Fig. 2e) used the SynGO cellular-component ontology (version 1.3) with the same gene list and a brain-expressed background; terms with FDR < 0.01 and at least three annotated genes were considered enriched.

#### Gene set enrichment analysis (Fig. 3h)

Genes tested in the het ΔC comparison (21,543 after omitting sex-marker genes) were ranked by the DESeq2 Wald statistic, and the predefined set of SynGO synaptic genes (SynGO 2024 biological-process and cellular-component annotations mapped to mouse through one-to-one MGI orthologs; 1,496 genes) was tested with fgsea v1.32.2.^92^ The *P* value was adjusted by the Benjamini–Hochberg procedure over the 82 sets tested together (79 SynGO terms with at least 10 evaluable genes and the three umbrella sets).

#### Synaptic gene-class logistic regression (Fig. 3i)

Synaptic-membrane genes were defined independently of the het ΔC results as SynGO (2024 release) cellular-component terms descending from GO:0097060 (synaptic membrane) in GO.db or containing “membrane” in the term name (24 terms, 525 genes; presynaptic membrane, 225; postsynaptic membrane, 299); the remaining SynGO BP ∪ CC genes (971) formed the non-membrane set. For each set, downregulation in het ΔC brains (adjusted *P* < 0.05, log₂ fold change < 0; 319 of 21,543 evaluable genes) was modeled by binomial logistic regression on set membership adjusted for log₁₀ mean normalized counts, log₁₀ genomic span and log₂ annotated transcript number; Fig. 3i shows the adjusted odds ratio with Wald 95% confidence intervals against all evaluable genes or, for the membrane-versus-non-membrane contrast, against non-membrane SynGO genes. Empirical *P* values (asterisks) were obtained from 400 within-litter genotype permutations with DESeq2 refitting, selecting the 319 genes with the most negative Wald statistic per permutation (one-sided empirical *P*; all four enriched genome-background classes remained significant after Benjamini–Hochberg adjustment, *q* ≤ 0.032).

### Splicing analysis

Local splicing variations (LSVs) were quantified with MAJIQ v2.5.11^39^ from the P0 whole-brain RNA-seq data of both cohorts (25 samples), which were aligned with one pipeline for this purpose: reads were adapter-trimmed with Trimmomatic v0.39^80^ and aligned in a single pass with STAR v2.7.11b^93^ to the GRCm39 primary assembly with the GENCODE vM34 basic annotation; alignment quality was checked with RSeQC v5.0.5 (gene-body coverage, transcript integrity number and read distribution). A single MAJIQ build was made from all 25 alignments with the GENCODE vM34 basic annotation (reverse strandness), and the change in percent spliced-in (ΔΨ) between each mutant group and the WT littermates of the same cohort (homo KO and homo ΔC versus WT in the homozygous cohort; het ΔC versus WT in the heterozygous cohort) was estimated with the deltapsi module and summarized with voila. An LSV was called changed when the posterior probability of a change in Ψ of at least 0.10, P(|ΔΨ| ≥ 0.10), was 0.90 or higher for the junction with the largest expected |ΔΨ| in the LSV (voila, threshold 0.10); that junction is the one reported. Direction concordance of the LSVs defined in homo KO was assessed in the other two comparisons and compared with 2,000 random sets of LSVs that did not meet the criterion in homo KO, drawn without replacement within strata of gene expression (quintiles of log₁₀ mean normalized count) and WT Ψ (0–0.1, 0.1–0.5, 0.5–0.9 and 0.9–1) so as to preserve the stratum composition of the KO-defined set; one-sided *P* = (*b* + 1)/(*m* + 1).

#### Allele-specific read counts at the ΔC mutation

Allele-specific read counts at the ΔC mutation (chr2:155,937,702, GRCm39) and the adjacent silent knock-in marker (chr2:155,937,712) were obtained from the STAR alignments with samtools mpileup (v1.24; base and mapping quality ≥ 20). Because both sites lie on the same reads, counts were combined per animal, and the mutant fraction was compared with 0.5 and with the value expected if only the mutant transcript had been stabilized (0.645) by two-sided one-sample *t*-tests. Per-animal counts are provided in the Source Data.

### Human genetic association analyses

#### Gene sets and mouse statistics

Mouse genes were mapped to human Entrez identifiers using one-to-one Mouse Genome Informatics (MGI) orthologs, excluding sex-chromosome genes. For gene-property analysis (Fig. 6a), each gene received a het ΔC expression-change score (sign of log₂ fold change × −log₁₀ *P* from DESeq2, where negative values indicate downregulation, truncated at the 1st and 99th percentiles; 13,146 orthologs with mouse brain expression). For S-LDSC (Fig. 6b), the top 500, 1,000 and 2,000 downregulated and upregulated genes were selected by DESeq2 Wald statistic among 13,359 testable orthologs. Synaptic genes were defined from SynGO 2024 biological-process and cellular-component annotations (Ensembl release 116 one-to-one mouse orthologs)^94^; the Fig. 6c synaptic gene set comprised the 80 SynGO genes downregulated in het ΔC (adjusted *P* < 0.05; 78 human orthologs). RBM12-bound genes (Fig. 6d) were genes with a reproducible WT eCLIP peak (169 orthologs in the 13,146-gene brain-expressed universe).

#### MAGMA

Gene-level associations were computed with MAGMA v1.10^49^ using the SNP-wise mean model, the 1000 Genomes European reference panel and NCBI build 37.3 gene boundaries (35 kb upstream, 10 kb downstream). Schizophrenia statistics were from the PGC3 European meta-analysis.^10^ In gene-property analysis (Fig. 6a), this score was entered as a continuous covariate, alone or conditioned on coding-sequence length, mean brain expression, gnomAD LOEUF or SynGO membership (1,336 genes in the 13,146-gene universe). Standardized β and 95% confidence intervals are plotted with their sign reversed so that positive values indicate a stronger association between schizophrenia risk and downregulation (as-run β values are provided in the Source Data), together with two-sided *P*. The joint competitive model (Fig. 6c, left) followed Ling et al.^95^, conditioning on the same SynGO reference set (1,266 of 12,730 genes; 1,263 for ADHD) and mouse brain expression (one-sided test; 74 analyzed genes) across six uniformly processed GWAS: schizophrenia,^10^ attention-deficit/hyperactivity disorder,^96^ autism,^97^ bipolar disorder (European ancestry, excluding 23andMe),^98^ major depression (European ancestry, excluding 23andMe)^99^ and Alzheimer’s disease,^100^ with Benjamini–Hochberg *q* values across the six traits. For Fig. 6c (right), the observed set (78 genes) and 1,000 expression-decile-matched random subsets of remaining SynGO genes were evaluated together under the standard competitive model per trait, with empirical *P* = (1 + number of subsets with β ≥ observed β)/1,001. Competitive analysis of RBM12-bound genes (Fig. 6d; one-sided *P*) was run in the same 13,146-gene universe, to which the bound set is necessarily confined, under the standard model and conditioned on each of the four covariates in Fig. 6a.

#### Stratified LD-score regression

S-LDSC (ldsc v1.0.1)^50^ was run with baselineLD v2.2 and 1000 Genomes Phase 3 European LD scores. Each gene set was mapped to gene body ± 100 kb and fitted jointly with baseline annotations and a control annotation of all brain-expressed testable orthologs, reporting one-sided coefficient *z* and Benjamini–Hochberg *q* across the six up- and downregulated sets. For the within-litter null (Supplementary Fig. 10), genotype labels were permuted within litters 200 times, DESeq2 was refitted, the top 500, 1,000 or 2,000 downregulated genes were reselected, and S-LDSC was re-run; empirical *P* = (1 + number of permutations with *z* ≥ observed)/201. Conditioning annotations added singly or jointly were: GO synapse genes (GO:0045202 and descendants); excitatory-neuron-specific (union of top 10% CA1 and somatosensory pyramidal neuron genes) and inhibitory-neuron-specific (top 10% interneuron genes) sets from Skene et al.^101^ (level 1); and GTEx v8 brain-elevated genes,^102^ restricted to genes tested in het ΔC. Analyses were also run on the larger European schizophrenia meta-analysis of Bigdeli et al.^51^.

#### Within-litter permutation

For Fig. 6c (left), genotype labels were permuted within litters (400 of the 1,344 possible assignments, excluding the observed assignment) and DESeq2 (∼ litter + genotype) was refitted for each permutation. To hold set size constant, the 80 SynGO genes with the most negative Wald statistic (identical to the FDR-defined set in the observed data) were selected per permutation and evaluated with the observed set in the same joint MAGMA model, yielding empirical *P* = (1 + number of permutations with β ≥ observed β)/401.

### Statistics and reproducibility

All statistical tests, sample sizes (*n*), definitions of *n* and dispersion measures are stated in the figure legends, and exact *P* values are reported in the figures, Results or Source Data. Unless otherwise noted, statistical tests were two-sided. Wet-laboratory comparisons were performed in GraphPad Prism (version 10) or R using one-way ANOVA with Dunnett’s post-hoc test, unpaired *t*-tests with Welch’s correction, linear models, one-sample *t*-tests, log-rank (Mantel–Cox) tests or exact Mann–Whitney *U* tests as specified in the figure legends. Statistical methods for structural LTP, behavioral testing, RNA-seq, splicing and human genetic analyses are detailed in their respective Methods subsections. Significance is denoted as \**P* < 0.05; \*\**P* < 0.01; \*\*\**P* < 0.001; ns, not significant.

No statistical method was used to predetermine sample size; sample sizes were chosen based on standards in the field. No animals or data points were excluded from primary analyses, except for one het ΔC male that fell from the elevated plus maze. All molecular, morphological and physiological results were replicated across the numbers of independent animals, cultures or transfections stated in the figure legends. Animals were allocated to groups by genotype; in behavioral testing, testing order was balanced across genotypes and MK-801 or saline treatment was balanced within home cages. Behavioral testing and scoring were performed blinded to genotype, and dendritic and spine morphological analyses were conducted using automated Imaris reconstruction with uniform analysis parameters across groups.

## Generative AI and large language models

Large language models (Claude, Anthropic; Gemini, Google) were used to assist with English language editing during manuscript preparation. After using these tools, the authors reviewed and edited the text and take full responsibility for the content of the manuscript.

## Data availability

The eCLIP and RNA-seq datasets generated in this study are being deposited in the Gene Expression Omnibus (GEO); accession numbers, supplementary data tables and source data will be made publicly available upon peer-reviewed publication. Publicly available reference datasets used in this study are cited in the Methods.

## Code availability

Custom analysis scripts will be made publicly available upon peer-reviewed publication.

## Acknowledgements

We thank the Duke-NUS Genome Biology Facility for RNA quality control and library preparation; the SingHealth Duke-NUS Advanced Bioimaging Centre for microscopy data acquisition and analysis support; the CARD Mouse Bank at the Institute of Resource Development and Analysis, Kumamoto University, for in vitro fertilization and embryo transfer to rederive *Rbm12*^G857X^ mice for behavioral testing; the Wellcome Sanger Institute for the gift of the piggyBac transposon vector plasmids (pPB-CAG.EBNXN and pCMV-hyPBase); W. S. S. Yu (Centre for Computational Biology, Duke-NUS Medical School) for the initial RNA-seq and splicing (MAJIQ) analyses of the P0 brain cohorts; G. Barbiera (Genevia Technologies) for reviewing the RNA-seq methods and analysis code; L. Yan and L. Cheung for helping with the two-photon imaging and uncaging setup; J. Tamanini from Insight Editing London for editorial assistance with the preparation of this manuscript; and members of the J.N. laboratory for discussion. Behavioral analyses were conducted at the Joint Usage/Research Center for Genes, Brain and Behavior accredited by MEXT, Fujita Health University. The schematic illustration in Fig. 3a was created in BioRender (https://BioRender.com).

## Author contributions

J.N. conceived and supervised the study. R.E. and J.N. designed the experiments. M.A. and K.A. generated the *Rbm12* knockout mouse line. R.E. performed most of the experiments.

H.S. and T.M. performed and analyzed the behavioral test battery. H.J. and R.E. performed and analyzed structural plasticity experiments. R.E., W.X.L. and H.-W.T. performed the eCLIP experiments. W.-C.L. assisted with immunostaining and RT–qPCR. R.E., W.-C.L. and Z.J.L. prepared the RNA-seq samples. R.E. and J.N. analyzed the remaining data. R.E. and J.N. wrote the manuscript with input from all authors.

## Additional information

**Supplementary information** The online version contains supplementary material.

**Correspondence** and requests for materials should be addressed to Jun Nishiyama.

