## Supplementary Information for "Modeling a familial psychosis-associated RBM12 truncation reveals neonatal synaptic RNA dysregulation converging with schizophrenia polygenic risk"

*Correspondence: jun.nishiyama@duke-nus.edu.sg


---

#### Contents


- Supplementary Figures 1–10 (each figure immediately precedes its legend)
- Descriptions of Additional Supplementary Files (Supplementary Data 1–4 and Supplementary Tables 1–2)
- Supplementary Methods (Behavioral test battery)
- Supplementary References

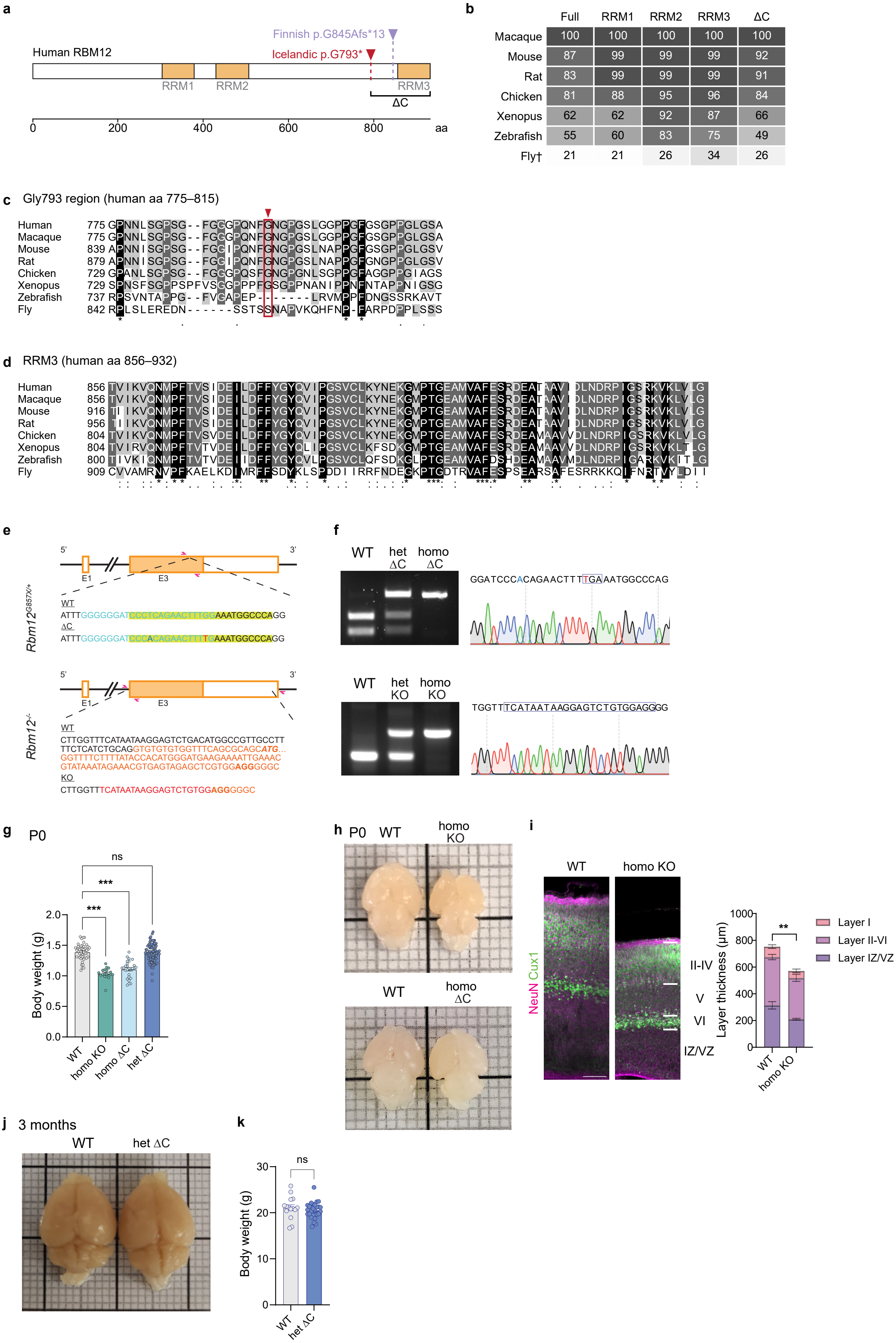


| | Full | RRM1 | RRM2 | RRM3 | ΔC |
| --- | --- | --- | --- | --- | --- |
| Macaque | 100 | 100 | 100 | 100 | 100 |
| Mouse | 87 | 99 | 99 | 99 | 92 |
| Rat | 83 | 99 | 99 | 99 | 91 |
| Chicken | 81 | 88 | 95 | 96 | 84 |
| Xenopus | 62 | 62 | 92 | 87 | 66 |
| Zebrafish | 55 | 60 | 83 | 75 | 49 |
| Fly† | 21 | 21 | 26 | 34 | 26 |

### Supplementary

**Supplementary Fig. 1. Conservation of RBM12, generation of the mouse alleles and gross developmental phenotypes.** **a**, Domain structure of human RBM12 (NP_001185767.1; RRM1, amino acids 304–379; RRM2, 430–507; RRM3, 856–932; UniProt Q9NTZ6). Triangles, the familial variants c.2377G>T, p.Gly793* (Icelandic family; red) and c.2532delT, p.(Gly845Alafs*13) (Finnish family; violet). The bracket marks the region lost in ΔC (amino acids 793–932). The mouse ΔC allele carries the homologous nonsense mutation *Rbm12* c.2569G>T, p.Gly857* (ENSMUST00000059647; Gly857 aligns with human Gly793, **c**), introduced together with a silent c.2559T>A (p.Pro853=) change that prevents re-cutting. **b**, Amino-acid identity (%) with human RBM12 over the full length (global pairwise alignment, BLOSUM62, gap open 10, extend 0.5), each RRM and the ΔC region (amino acids 793–932; computed on the multiple alignment) for macaque (*Macaca mulatta*, UniProt Q8SQ27), mouse (*Mus musculus*, Q8R4X3), rat (*Rattus norvegicus*, ENSRNOP00000110369), chicken (*Gallus gallus*, ENSGALP00010035723), *Xenopus tropicalis* (ENSXETP00000106849), zebrafish (*Danio rerio*, ENSDARP00000136782) and fly (*Drosophila melanogaster* CG7879, Q9W0D6). †CG7879 is the RBM12/RBM12B co-ortholog (DIOPT v9.1, 9 of 13 methods; reciprocal best BLASTP hit); invertebrate values are given only where the aligned coverage was at least 70%, a BLASTP high-scoring segment supported the region and MAFFT and Clustal Omega agreed within 5 points. **c**, **d**, Multiple alignment (MAFFT L-INS-i) around Gly793 (human amino acids 775–815; **c**) and of RRM3 (human amino acids 856–932; **d**). Numbers, position of the first residue shown. Shading, residues identical to the most common residue of the column in 100% (black), at least 80% (dark grey) or at least 60% (light grey) of the sequences; bottom line, Clustal symbols (*, identical; :, strongly similar; ., weakly similar). Red triangle and box, human Gly793, which is conserved in all tetrapods; the residue opposite Gly793 in zebrafish and fly depends on the aligner. **e**, Design of the *Rbm12* alleles: the ΔC knock-in (top; sgRNA target in exon 3 and the donor sequence introducing c.2569G>T together with the silent c.2559T>A change) and the knockout (bottom; sgRNA targets flanking the exon-3 coding sequence and the sequence of the deleted allele). **f**, Validation of the alleles. Top, genotyping of the ΔC allele by PCR and DdeI digestion (the DdeI-resistant band marks the mutant allele) and Sanger sequencing of the mutated site (boxed). Bottom, genotyping of the KO allele by PCR and Sanger sequencing of the deletion junction (boxed). **g**, P0 body weight of WT ($n = 45$), homo KO ($n = 18$), homo ΔC ($n = 27$) and het ΔC ($n = 94$) pups; one-way ANOVA with Dunnett’s test against WT (homo KO, $P = 6.9 \times 10^{-14}$; homo ΔC, $P = 8.8 \times 10^{-14}$; het ΔC, $P = 0.77$). **h**, Fixed P0 brains (top, WT and homo KO; bottom, WT and homo ΔC; grid, 1 mm). **i**, Coronal sections of WT and homo KO P0 cortex labeled for Cux1 (green) and NeuN (magenta), with layers II–IV, V and VI and the intermediate and ventricular zones (IZ/VZ) indicated (left; scale bar, 100 μm), and thickness of layer I, layers II–VI and the IZ/VZ (right; $n = 3$ mice per genotype; two-sided unpaired *t*-tests with Welch’s correction: total cortical thickness, $**P = 0.0041$; layer I, $P = 0.27$; layers II–VI, $P = 0.19$; IZ/VZ, $P = 0.061$). **j**, Fixed adult brains of 3-month-old WT and het ΔC mice (grid, 1 mm). **k**, Body weight of male WT and het ΔC mice at 6 weeks (WT, $n = 15$; het ΔC, $n = 28$; two-sided unpaired *t*-test with Welch’s correction, $P = 0.42$). Bars in **g**, **i** and **k** represent mean ± s.e.m. $**P < 0.01$; $***P < 0.001$; ns, not significant.

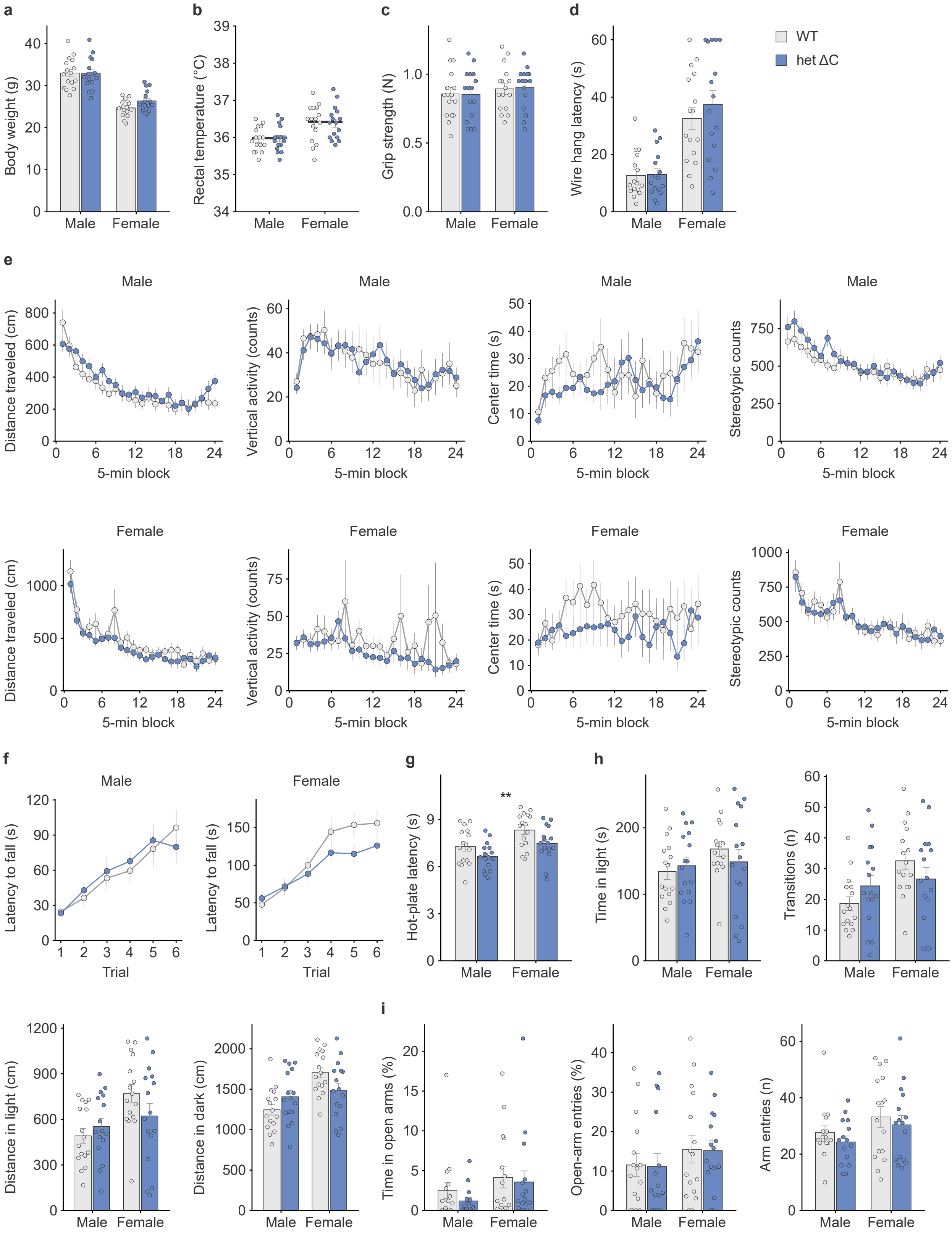

WT
het ΔC
a
Body weight (g)
0 10 20 30 40
Male Female
b
Rectal temperature (°C)
34 35 36 37 38 39
Male Female
c
Grip strength (N)
0.0 0.5 1.0
Male Female
d
Wire hang latency (s)
0 20 40 60
Male Female
e
Male
Distance traveled (cm)
0 200 400 600 800
0 6 12 18 24
5-min block
Male
Vertical activity (counts)
0 20 40 60
0 6 12 18 24
5-min block
Male
Center time (s)
0 10 20 30 40 50
0 6 12 18 24
5-min block
Male
Stereotypic counts
0 250 500 750
0 6 12 18 24
5-min block
Female
Distance traveled (cm)
0 500 1000
0 6 12 18 24
5-min block
Female
Vertical activity (counts)
0 25 50 75
0 6 12 18 24
5-min block
Female
Center time (s)
0 10 20 30 40 50
0 6 12 18 24
5-min block
Female
Stereotypic counts
0 250 500 750 1000
0 6 12 18 24
5-min block
f
Male
Latency to fall (s)
0 30 60 90 120
1 2 3 4 5 6
Trial
Female
Latency to fall (s)
0 50 100 150
1 2 3 4 5 6
Trial
g
Hot-plate latency (s)
0 3 6 9
**
Male Female
h
Time in light (s)
0 100 200
Male Female
Transitions (n)
0 10 20 30 40 50 60
Male Female
Distance in light (cm)
0 300 600 900 1200
Male Female
Distance in dark (cm)
0 500 1000 1500 2000
Male Female
i
Time in open arms (%)
0 5 10 15 20
Male Female
Open-arm entries (%)
0 10 20 30 40
Male Female
Arm entries (n)
0 20 40 60
Male Female

**Supplementary Fig. 2. General health, motor function, exploration and anxiety-related behavior of het ΔC mice.** Het ΔC mice and WT littermates ($n = 16$ per genotype and sex) were tested in the order and at the ages given in Methods. Bars, mean ± s.e.m. with individual mice; time courses, mean ± s.e.m. Statistics: two-way ANOVA (genotype × sex) or repeated-measures ANOVA (genotype × sex × time); the genotype terms are given here and the full tables in Supplementary Data 4. **a–d**, General health and neurological screen: body weight (**a**), rectal temperature (**b**; lines, mean), grip strength (**c**) and wire-hang latency (**d**). Genotype $P = 0.31$, 0.95, 0.94 and 0.45. **e**, Open field (120 min in 5-min blocks): distance traveled, vertical activity, center time and stereotypic counts in males (upper) and females (lower). Genotype $P = 0.75$, 0.52, 0.33 and 0.81; genotype × time $P = 0.066$, 0.78, 0.57 and 0.57. **f**, Rotarod: latency to fall over six trials on two days. Genotype $P = 0.39$; genotype × trial $P = 0.20$. **g**, Hot-plate latency. Asterisks, genotype main effect, $P = 0.0072$ (shorter in het ΔC of both sexes; genotype × sex $P = 0.68$). **h**, Light/dark transition test: time in the light compartment, number of transitions, and distance traveled in the light and in the dark compartment. Genotype $P = 0.70$, 0.98, 0.50 and 0.69. **i**, Elevated plus maze: time in the open arms, open-arm entries and total arm entries (one het ΔC male that fell from the maze was excluded; $n = 63$). Genotype $P = 0.42$, 0.90 and 0.31.

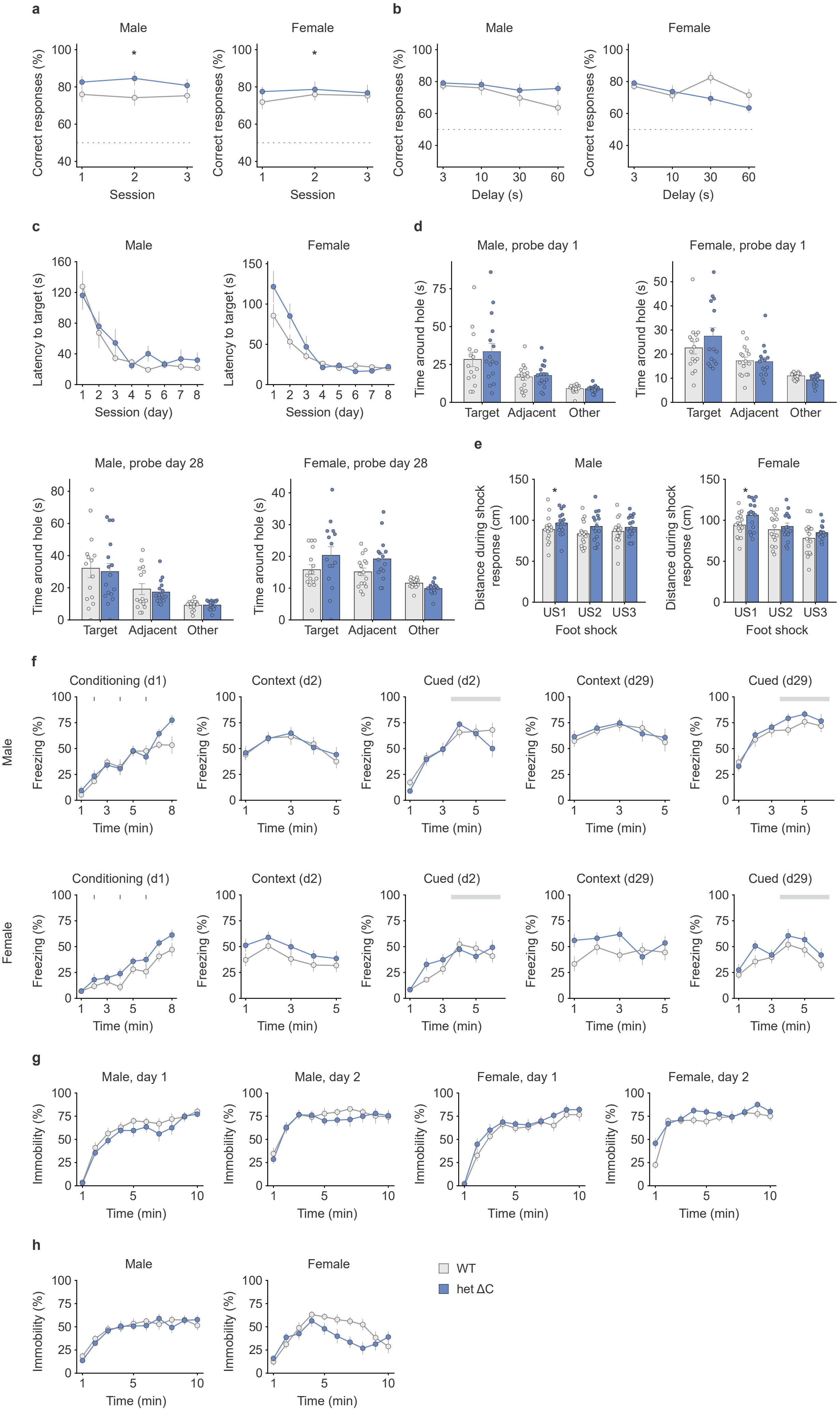

a
Male
Correct responses (%)
100
80
60
40
*
1 2 3
Session
Female
Correct responses (%)
100
80
60
40
*
1 2 3
Session
b
Male
Correct responses (%)
100
80
60
40
3 10 30 60
Delay (s)
Female
Correct responses (%)
100
80
60
40
3 10 30 60
Delay (s)
c
Male
Latency to target (s)
160
120
80
40
0
1 2 3 4 5 6 7 8
Session (day)
Female
Latency to target (s)
150
100
50
0
1 2 3 4 5 6 7 8
Session (day)
d
Male, probe day 1
Time around hole (s)
75
50
25
0
Target Adjacent Other
Female, probe day 1
Time around hole (s)
50
40
30
20
10
0
Target Adjacent Other
Male, probe day 28
Time around hole (s)
80
60
40
20
0
Target Adjacent Other
Female, probe day 28
Time around hole (s)
40
30
20
10
0
Target Adjacent Other
e
Male
Distance during shock response (cm)
150
100
50
0
*
US1 US2 US3
Foot shock
Female
Distance during shock response (cm)
150
100
50
0
*
US1 US2 US3
Foot shock
f
Male
Conditioning (d1)
Freezing (%)
100
75
50
25
0
1 3 5 8
Time (min)
Context (d2)
Freezing (%)
100
75
50
25
0
1 3 5
Time (min)
Cued (d2)
Freezing (%)
100
75
50
25
0
1 3 5
Time (min)
Context (d29)
Freezing (%)
100
75
50
25
0
1 3 5
Time (min)
Cued (d29)
Freezing (%)
100
75
50
25
0
1 3 5
Time (min)
Female
Conditioning (d1)
Freezing (%)
100
75
50
25
0
1 3 5 8
Time (min)
Context (d2)
Freezing (%)
100
75
50
25
0
1 3 5
Time (min)
Cued (d2)
Freezing (%)
100
75
50
25
0
1 3 5
Time (min)
Context (d29)
Freezing (%)
100
75
50
25
0
1 3 5
Time (min)
Cued (d29)
Freezing (%)
100
75
50
25
0
1 3 5
Time (min)
g
Male, day 1
Immobility (%)
100
75
50
25
0
1 5 10
Time (min)
Male, day 2
Immobility (%)
100
75
50
25
0
1 5 10
Time (min)
Female, day 1
Immobility (%)
100
75
50
25
0
1 5 10
Time (min)
Female, day 2
Immobility (%)
100
75
50
25
0
1 5 10
Time (min)
h
Male
Immobility (%)
100
75
50
25
0
1 5 10
Time (min)
Female
Immobility (%)
100
75
50
25
0
1 5 10
Time (min)
WT
het ΔC

**Supplementary Fig. 3. Working memory, spatial memory, fear memory and immobility of het ΔC mice.** Same animals as Supplementary Fig. 2 ($n = 16$ per genotype and sex unless stated). Points and bars, mean ± s.e.m.; circles, individual mice. Statistics as in Supplementary Fig. 2. **a**, T-maze forced alternation: correct responses per session (three normal sessions; 3-s delay) in males and females. Asterisks, genotype main effect, $P = 0.029$ (higher in het ΔC of both sexes; genotype × sex $P = 0.39$). **b**, Correct responses with delays of 3–60 s. Genotype $P = 0.83$; genotype × sex $P = 0.045$ (no significant simple effect); genotype × sex × delay $P = 0.050$. **c**, Barnes maze training: latency to reach the target hole per daily session (two trials per day over eight days). Genotype $P = 0.15$; genotype × session $P = 0.57$. **d**, Barnes maze probe tests 1 day and 28 days after training: time around the target hole, the two adjacent holes and the other holes ($n = 15–16$ per group). All four groups spent more time at the target than at the other holes (paired $t$-tests: day 1, $P \leq 0.0019$; day 28, $P \leq 0.029$); genotype effect on time at the target, $P = 0.24$ (day 1) and 0.77 (day 28). **e**, Distance traveled during the response to each foot shock on the conditioning day (2–5.75 s after shock onset). Asterisks, genotype main effect, $P = 0.015$ (first shock); $P = 0.14$ and 0.13 for the second and third shocks. **f**, Fear conditioning: freezing in 1-min bins during conditioning (ticks, foot shocks), in the context tests on days 2 and 29, and in the cued tests on days 2 and 29 (grey bar, tone), in males (upper) and females (lower). Genotype $P$: conditioning 0.061 (genotype × time $P = 0.039$); context day 2, 0.20; cued day 2 (tone), 0.59; context day 29, 0.21; cued day 29 (tone), 0.085. **g**, Porsolt forced swim: immobility per minute on day 1 and day 2. Genotype $P = 0.95$ and 0.61. **h**, Tail suspension: immobility per minute. Genotype $P = 0.14$; genotype × time $P = 0.013$; genotype × sex × time $P = 0.063$.

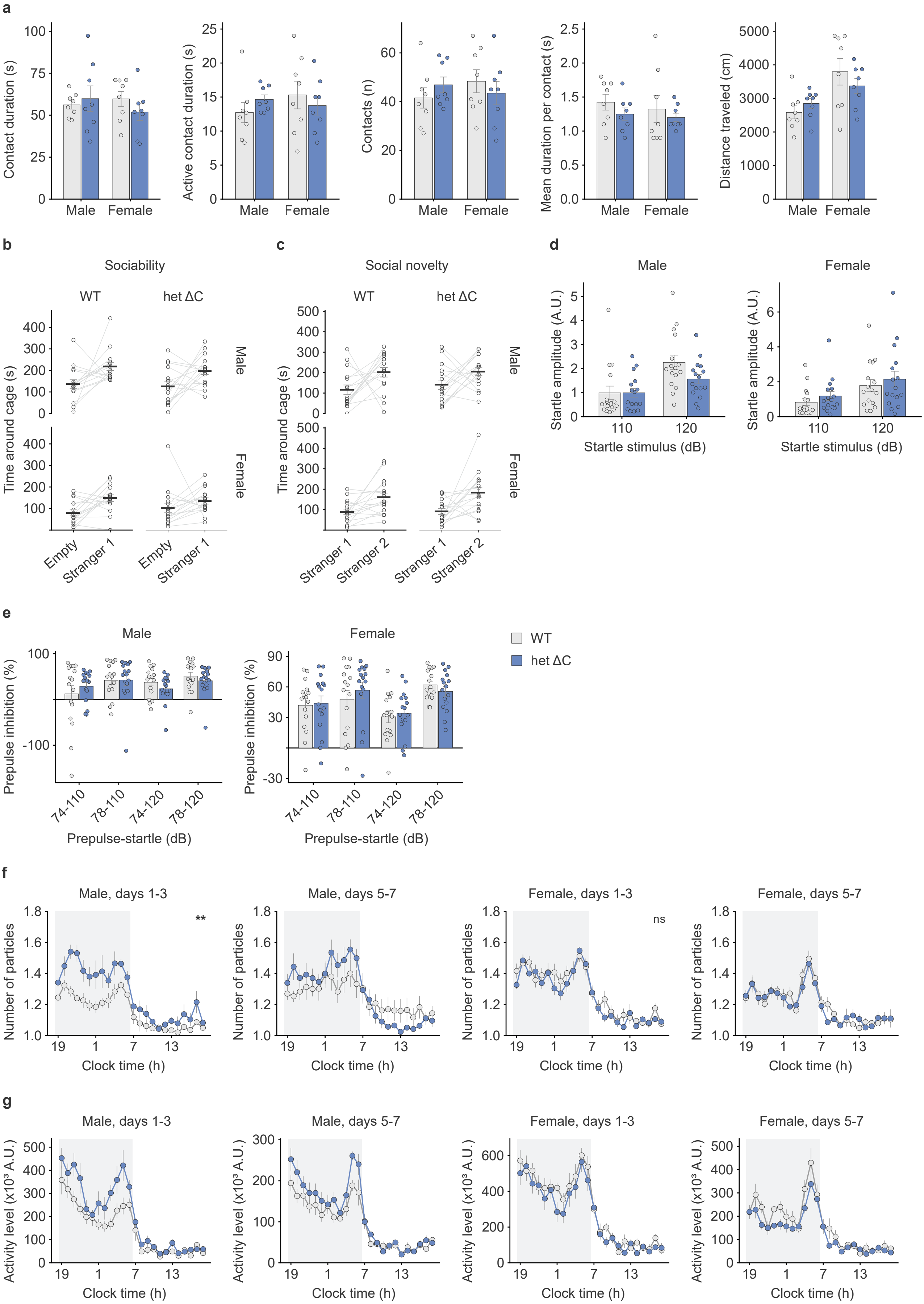

a
Contact duration (s)
100
75
50
25
0
Male
Female
Active contact duration (s)
25
20
15
10
5
0
Male
Female
Contacts (n)
60
40
20
0
Male
Female
Mean duration per contact (s)
2.5
2.0
1.5
1.0
0.5
0.0
Male
Female
Distance traveled (cm)
5000
4000
3000
2000
1000
0
Male
Female
b
Sociability
WT
het ΔC
Time around cage (s)
400
300
200
100
0
Male
400
300
200
100
Female
Empty
Stranger 1
Empty
Stranger 1
c
Social novelty
WT
het ΔC
Time around cage (s)
500
400
300
200
100
0
Male
500
400
300
200
100
Female
Stranger 1
Stranger 2
Stranger 1
Stranger 2
d
Male
Startle amplitude (A.U.)
5
4
3
2
1
0
110
120
Startle stimulus (dB)
Female
Startle amplitude (A.U.)
6
4
2
0
110
120
Startle stimulus (dB)
e
Male
Prepulse inhibition (%)
100
-100
74-110
78-110
74-120
78-120
Prepulse-startle (dB)
Female
Prepulse inhibition (%)
90
60
30
-30
74-110
78-110
74-120
78-120
Prepulse-startle (dB)
WT
het ΔC
f
Male, days 1-3
Number of particles
1.8
1.6
1.4
1.2
1.0
**
19
1
7
13
Clock time (h)
Male, days 5-7
Number of particles
1.8
1.6
1.4
1.2
1.0
19
1
7
13
Clock time (h)
Female, days 1-3
Number of particles
1.8
1.6
1.4
1.2
1.0
ns
19
1
7
13
Clock time (h)
Female, days 5-7
Number of particles
1.8
1.6
1.4
1.2
1.0
19
1
7
13
Clock time (h)
g
Male, days 1-3
Activity level (x10³ A.U.)
500
400
300
200
100
0
19
1
7
13
Clock time (h)
Male, days 5-7
Activity level (x10³ A.U.)
300
200
100
0
19
1
7
13
Clock time (h)
Female, days 1-3
Activity level (x10³ A.U.)
600
400
200
0
19
1
7
13
Clock time (h)
Female, days 5-7
Activity level (x10³ A.U.)
500
400
300
200
100
0
19
1
7
13
Clock time (h)

**Supplementary Fig. 4. Social behavior, sensorimotor gating and home-cage social interaction of het ΔC mice.** Same animals as Supplementary Fig. 2. Bars, mean ± s.e.m.; circles, individual mice or pairs. Statistics as in Supplementary Fig. 2 unless stated. **a**, Social interaction test in a novel environment, pairs of unfamiliar mice of the same genotype and sex ($n = 8$ pairs per genotype and sex; the pair is the unit): contact duration, active-contact duration, number of contacts, mean duration per contact and distance traveled. Genotype $P$ = 0.69, 0.89, 0.95, 0.25 and 0.76. **b**, **c**, Three-chamber test: time around the cage holding stranger 1 versus the empty cage (**b**, sociability) and around stranger 2 versus stranger 1 (**c**, social novelty); lines connect individual mice ($n = 16$ per genotype and sex), bars, mean. Paired $t$-tests within each group: sociability, WT males $P = 0.028$, het ΔC males $P = 0.036$, WT females $P = 0.0070$, het ΔC females $P = 0.28$; social novelty, WT males $P = 0.057$, het ΔC males $P = 0.094$, WT females $P = 0.012$, het ΔC females $P = 0.016$. Genotype had no effect on the preference ratios (sociability $P = 0.90$; novelty $P = 0.78$). **d**, Acoustic startle amplitude at 110 and 120 dB. Genotype $P$ = 0.45 and 0.62. **e**, Prepulse inhibition for 74- and 78-dB prepulses before 110- and 120-dB startle stimuli. Genotype $P$ = 0.40, 0.62, 0.42 and 0.20. **f**, **g**, Home-cage social interaction of pairs of the same genotype and sex housed together for seven days ($n = 8$ WT and 7 het ΔC male pairs, 8 WT and 8 het ΔC female pairs): mean number of detected particles per hour (**f**; 1, the two mice in contact; 2, apart) and activity level (**g**), averaged over days 1–3 and days 5–7 and plotted by clock time (grey, dark phase, 19:00–07:00). Repeated-measures ANOVA (genotype × sex × time of day), particles on days 1–3: genotype × sex $P = 0.010$, genotype × time $P = 0.022$, genotype × sex × time $P = 0.0053$; sex-specific follow-up ANOVA, genotype: males $P = 0.0077$ (**; het ΔC male pairs spent less time in contact, mainly in the dark phase), females $P = 0.50$ (ns). Days 5–7: genotype × sex $P = 0.63$, genotype × sex × time $P = 0.0005$. Activity, days 1–3: genotype × sex $P = 0.090$, genotype × sex × time $P = 0.0077$; days 5–7: genotype × sex $P = 0.043$, genotype × sex × time $P = 0.0042$. The full seven-day records are provided in the Source Data.

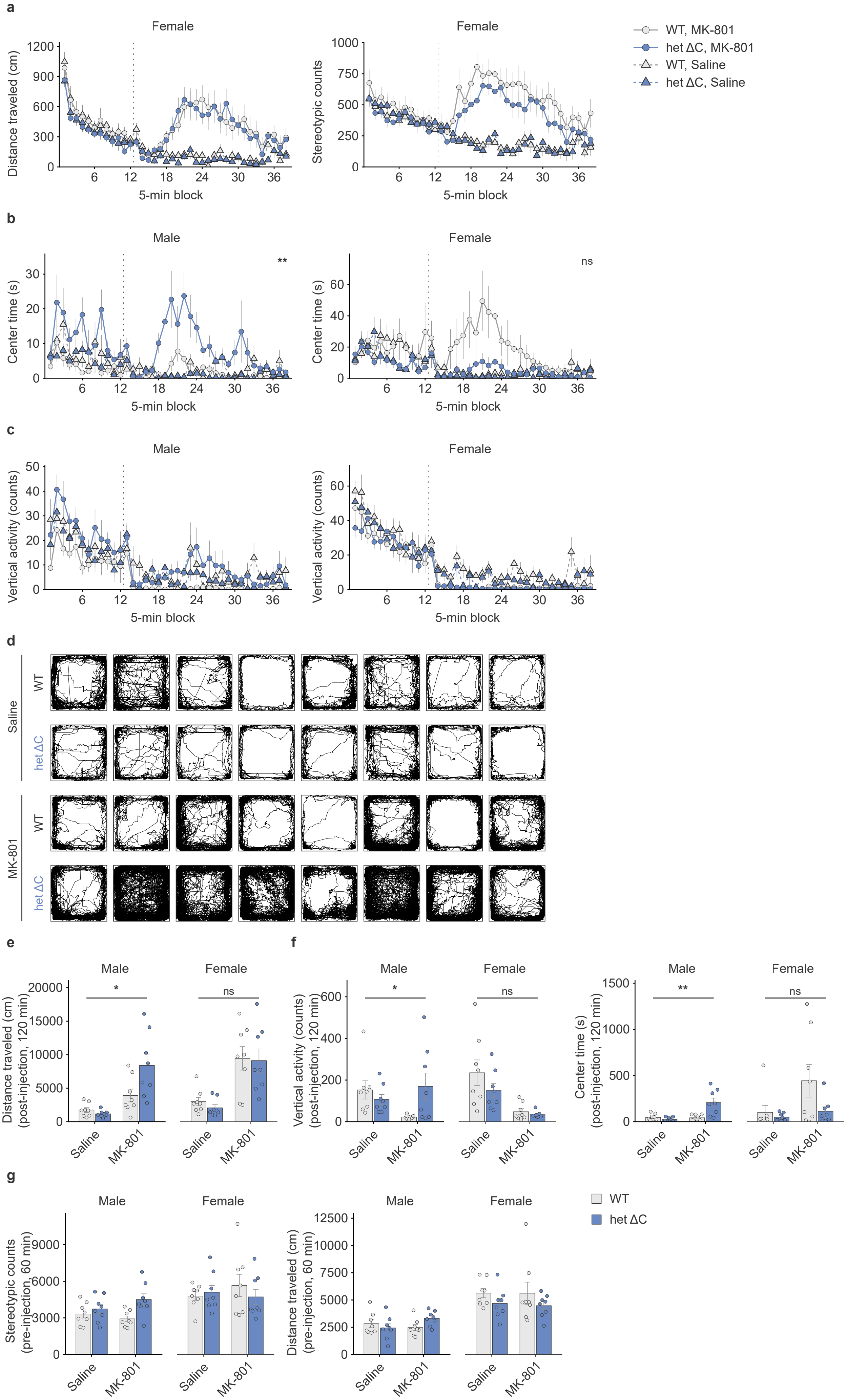

a
Female
Distance traveled (cm)
1200
900
600
300
0
6 12 18 24 30 36
5-min block
Female
Stereotypic counts
1000
750
500
250
0
6 12 18 24 30 36
5-min block
WT, MK-801
het ΔC, MK-801
WT, Saline
het ΔC, Saline
b
Male
**
Center time (s)
30
20
10
0
6 12 18 24 30 36
5-min block
Female
ns
Center time (s)
60
40
20
0
6 12 18 24 30 36
5-min block
c
Male
Vertical activity (counts)
50
40
30
20
10
0
6 12 18 24 30 36
5-min block
Female
Vertical activity (counts)
60
40
20
0
6 12 18 24 30 36
5-min block
d
Saline
WT
het ΔC
MK-801
WT
het ΔC
e
Distance traveled (cm)
(post-injection, 120 min)
20000
15000
10000
5000
0
Male
*
Saline
MK-801
Female
ns
Saline
MK-801
f
Vertical activity (counts)
(post-injection, 120 min)
600
400
200
0
Male
*
Saline
MK-801
Female
ns
Saline
MK-801
Center time (s)
(post-injection, 120 min)
1500
1000
500
0
Male
**
Saline
MK-801
Female
ns
Saline
MK-801
g
Stereotypic counts
(pre-injection, 60 min)
9000
6000
3000
0
Male
Saline
MK-801
Female
Saline
MK-801
Distance traveled (cm)
(pre-injection, 60 min)
12500
10000
7500
5000
2500
0
Male
Saline
MK-801
Female
Saline
MK-801
WT
het ΔC

**Supplementary Fig. 5. MK-801 open-field session: female time courses, center time, vertical activity, paths and pre-injection baseline.** Related to Fig. 1j–l. Male and female WT and het ΔC mice received a single i.p. injection of saline or MK-801 (0.2 mg $kg^{-1}$) 60 min after the start of the open-field session (dotted line); $n = 8$ mice per genotype, sex and treatment. Time courses are shown in 5-min blocks over 190 min; totals were quantified over the 120 min after injection (60–180 min, blocks 13–36). Points and bars, mean ± s.e.m.; circles in **e–g**, individual mice. **a**, Distance traveled (left) and stereotypic counts (right) in females (the male time courses are in Fig. 1j). **b**, Time spent in the center of the arena in males (left) and females (right). Four-way repeated-measures ANOVA, genotype × sex × drug $P = 0.028$; Bonferroni-adjusted simple effect of genotype in MK-801-treated males, $P = 0.011$. Marks, genotype × drug interaction of the sex-specific repeated-measures ANOVA (genotype × drug × time) over the post-injection blocks: males, $P = 0.0014$ (**); females, $P = 0.17$ (ns). **c**, Vertical activity (rearing) in males (left) and females (right). **d**, Open-field paths of all eight male mice per group during the 120 min after injection (arena, 40 × 40 cm). **e**, Total distance traveled after injection per mouse, in males and females. Marks as in **b**: males, $P = 0.017$ (*); females, $P = 0.82$ (ns). **f**, Total vertical activity (left; males, $P = 0.024$ (*); females, $P = 0.33$ (ns)) and total center time (right; males, $P = 0.0014$ (**); females, $P = 0.17$ (ns)) after injection, marks as in **b**. **g**, Pre-injection baseline (first 60 min, blocks 1–12): total stereotypic counts (left) and distance traveled (right) per mouse; the groups did not differ by genotype before injection (three-way ANOVA, genotype × sex × drug: stereotypic counts, genotype $P = 0.36$, genotype × drug $P = 0.95$; distance traveled, genotype $P = 0.25$, genotype × drug $P = 0.47$). Statistics: four-way repeated-measures ANOVA (genotype × sex × drug × time) over the post-injection blocks, sex-specific genotype × drug × time ANOVAs for the marks, and Bonferroni-adjusted simple effects (full ANOVA tables in Supplementary Data 4); *$P < 0.05$; **$P < 0.01$; ns, not significant. Source data are provided as a Source Data file.

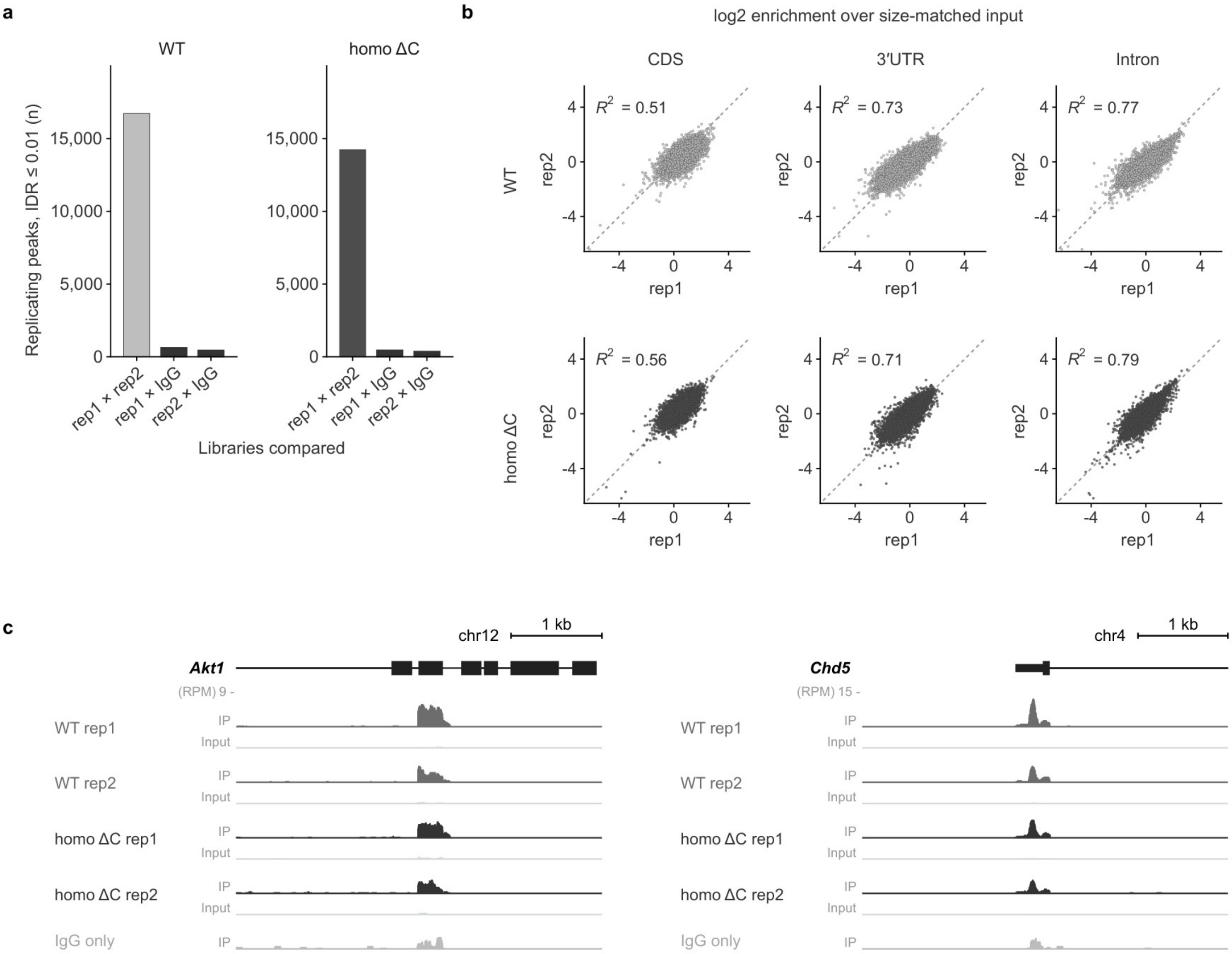

a
WT
homo ΔC
Replicating peaks, IDR ≤ 0.01 (n)
15,000
10,000
5,000
0
rep1 × rep2
rep1 × IgG
rep2 × IgG
15,000
10,000
5,000
0
rep1 × rep2
rep1 × IgG
rep2 × IgG
Libraries compared
b
log2 enrichment over size-matched input
CDS
3′UTR
Intron
WT
$R^2$ = 0.51
$R^2$ = 0.73
$R^2$ = 0.77
homo ΔC
$R^2$ = 0.56
$R^2$ = 0.71
$R^2$ = 0.79
rep1
rep2
-4
0
4
c
chr12
1 kb
*Akt1*
(RPM) 9 -
WT rep1
IP
Input
WT rep2
IP
Input
homo ΔC rep1
IP
Input
homo ΔC rep2
IP
Input
IgG only
IP
chr4
1 kb
*Chd5*
(RPM) 15 -
WT rep1
IP
Input
WT rep2
IP
Input
homo ΔC rep1
IP
Input
homo ΔC rep2
IP
Input
IgG only
IP

**Supplementary Fig. 6. Reproducibility and specificity of RBM12 eCLIP, and additional RBM12 binding sites.** **a**, Number of replicating peaks (IDR $\leq 0.01$, before enrichment filtering) between the two RBM12 immunoprecipitations (rep1 × rep2) and between each RBM12 immunoprecipitation and the IgG immunoprecipitation (rep1 × IgG, rep2 × IgG) in WT (16,729 versus 626 and 448) and homo ΔC (14,230 versus 456 and 370), all processed with the same pipeline (Methods). Of the replicating peaks, 433 (WT) and 316 (homo ΔC) passed the enrichment filter and constitute the reproducible peaks in Fig. 2. **b**, Enrichment over size-matched input (log2) in animal 1 versus animal 2 for WT (top) and homo ΔC (bottom), calculated per gene for the CDS, 3′UTR and introns of protein-coding genes (Methods). $R^2$, squared Pearson correlation; dashed line, identity. Genes, $n$ = 10,785 (CDS), 9,134 (3′UTR) and 11,699 (introns). Values for all library pairs are given in Supplementary Data 1. **c**, Genome-browser tracks at *Akt1* and *Chd5*, as in Fig. 2c.

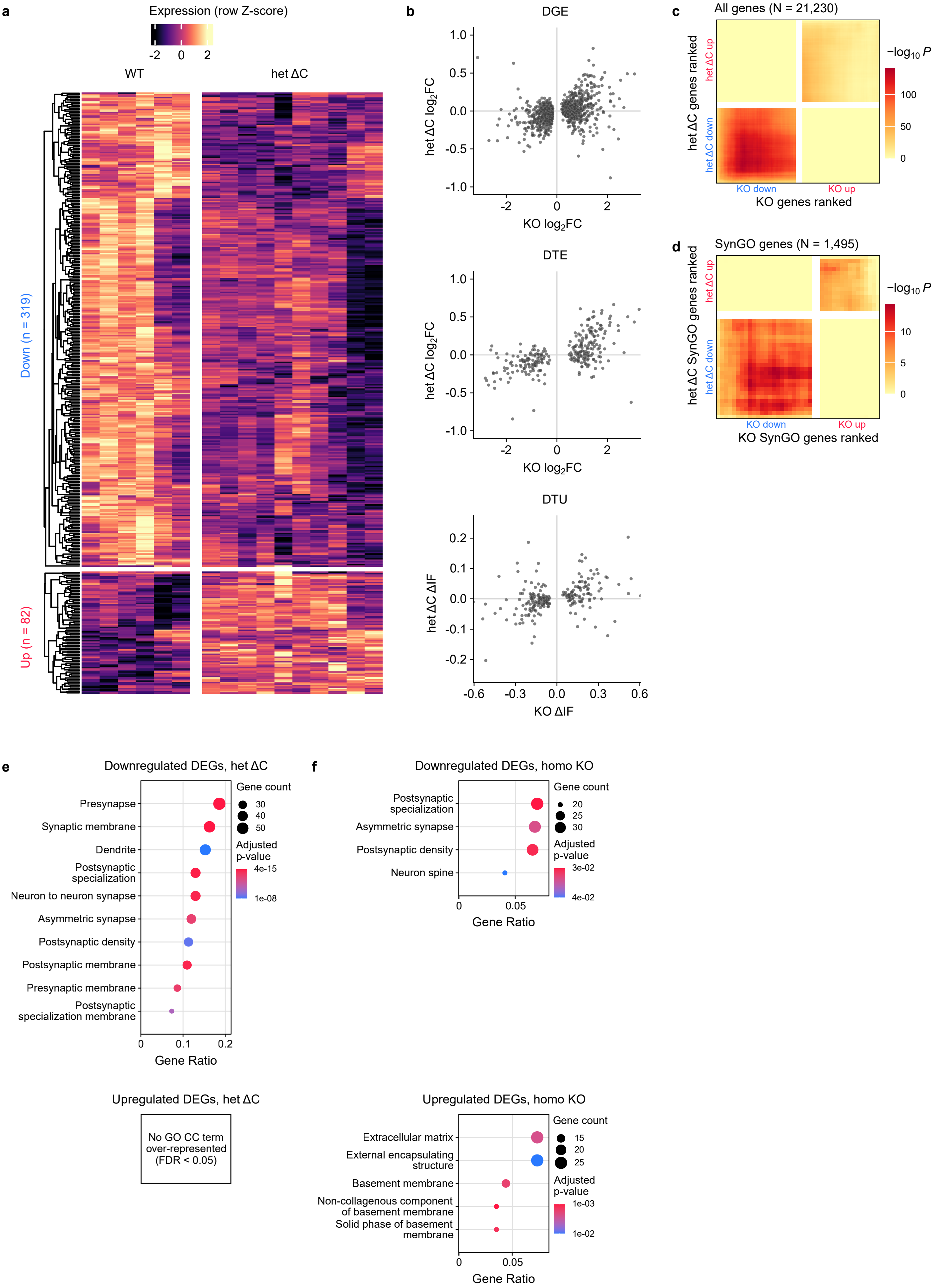

a
Expression (row Z-score)
-2 0 2
WT
het ΔC
Down (n = 319)
Up (n = 82)
b
DGE
het ΔC $\log_2$FC
1.0
0.5
0.0
-0.5
-1.0
-2 0 2
KO $\log_2$FC
DTE
het ΔC $\log_2$FC
1.0
0.5
0.0
-0.5
-1.0
-2 0 2
KO $\log_2$FC
DTU
het ΔC ΔIF
0.2
0.1
0.0
-0.1
-0.2
-0.6 -0.3 0.0 0.3 0.6
KO ΔIF
c
All genes (N = 21,230)
het ΔC genes ranked
het ΔC up
het ΔC down
KO down
KO up
KO genes ranked
$-\log_{10} P$
100
50
0
d
SynGO genes (N = 1,495)
het ΔC SynGO genes ranked
het ΔC up
het ΔC down
KO down
KO up
KO SynGO genes ranked
$-\log_{10} P$
10
5
0
e
Downregulated DEGs, het ΔC
Presynapse
Synaptic membrane
Dendrite
Postsynaptic specialization
Neuron to neuron synapse
Asymmetric synapse
Postsynaptic density
Postsynaptic membrane
Presynaptic membrane
Postsynaptic specialization membrane
0 0.1 0.2
Gene Ratio
Gene count
30
40
50
Adjusted p-value
4e-15
1e-08
Upregulated DEGs, het ΔC
No GO CC term over-represented (FDR < 0.05)
f
Downregulated DEGs, homo KO
Postsynaptic specialization
Asymmetric synapse
Postsynaptic density
Neuron spine
0 0.05
Gene Ratio
Gene count
20
25
30
Adjusted p-value
3e-02
4e-02
Upregulated DEGs, homo KO
Extracellular matrix
External encapsulating structure
Basement membrane
Non-collagenous component of basement membrane
Solid phase of basement membrane
0 0.05
Gene Ratio
Gene count
15
20
25
Adjusted p-value
1e-03
1e-02

**Supplementary Fig. 7. Transcriptome changes in het ΔC neonatal brain and their relation to the homozygous knockout.** **a**, Expression (row Z-score of variance-stabilized counts) of the 401 genes differentially expressed in het ΔC versus WT (319 downregulated, 82 upregulated; columns, individual animals, WT $n = 6$ and het ΔC $n = 10$), clustered within each direction. **b**, Effect in het ΔC plotted against the effect in homo KO for the features significantly changed in homo KO: gene expression ($\log_2$ fold change; 1,031 genes), transcript expression (281 transcripts) and transcript usage (ΔIF; 232 transcripts). The direction concordance of these features is quantified in Fig. 3f. **c**, **d**, Rank–rank hypergeometric overlap (RRHO2, stratified four-direction layout) of the het ΔC and homo KO gene lists ranked by signed $-\log_{10} P$ (sign of $\log_2$ fold change × $-\log_{10}$ unadjusted $P$) for all expressed genes evaluable in both cohorts (**c**; 21,230 genes; step size 146) and for SynGO-annotated genes (**d**; 1,495 genes; step size 39); color, $-\log_{10}$ of the local, unadjusted one-sided hypergeometric $P$ (exact population size $N$). Overlap is concentrated in the down–down quadrant. **e**, **f**, Gene Ontology cellular-component terms over-represented among the downregulated (upper) and upregulated (lower) genes of het ΔC (**e**) and homo KO (**f**), tested as in Fig. 3g (PANTHER over-representation test against the expressed genes of the corresponding dataset, Fisher’s exact test with FDR; terms with 10–1,000 genes; up to the ten most significant terms ordered by gene ratio). Dot size, number of genes; color, FDR-adjusted $P$. No cellular-component term was over-represented among the upregulated genes of het ΔC.

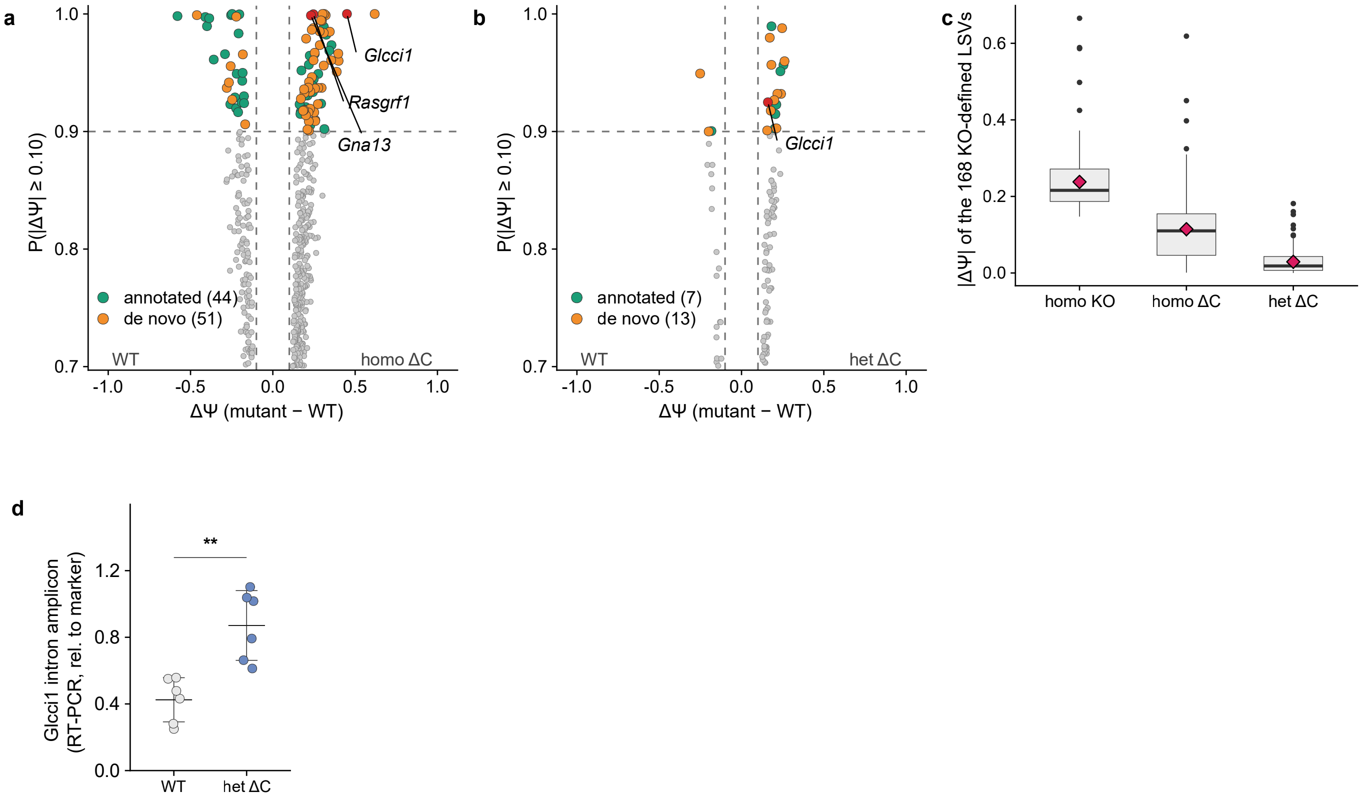

a
P(|ΔΨ| ≥ 0.10)
1.0
0.9
0.8
0.7
Glcci1
Rasgrf1
Gna13
annotated (44)
de novo (51)
WT
homo ΔC
-1.0
-0.5
0.0
0.5
1.0
ΔΨ (mutant − WT)
b
P(|ΔΨ| ≥ 0.10)
1.0
0.9
0.8
0.7
Glcci1
annotated (7)
de novo (13)
WT
het ΔC
-1.0
-0.5
0.0
0.5
1.0
ΔΨ (mutant − WT)
c
|ΔΨ| of the 168 KO-defined LSVs
0.6
0.4
0.2
0.0
homo KO
homo ΔC
het ΔC
d
Glcci1 intron amplicon
(RT-PCR, rel. to marker)
1.2
0.8
0.4
0.0
**
WT
het ΔC

**Supplementary Fig. 8. Local splicing variations in homo ΔC and het ΔC, and validation of *Glcci1* intron retention.** **a**, **b**, Posterior probability of a change in $\Psi$ of at least 0.10 against the expected $\Delta\Psi$ (mutant − WT) for every local splicing variation (LSV) quantified by MAJIQ in homo ΔC (**a**; 95 LSVs) and het ΔC (**b**; 20 LSVs) versus WT, as in Fig. 4a for homo KO. Colored points, LSVs meeting the detection criterion ($P(|\Delta\Psi| \geq 0.10) \geq 0.90$; dashed lines): green, annotated junctions; orange, unannotated (de novo) junctions; red, the validated events (*Glcci1*, *Gna13* and *Rasgrf1* in **a**; *Glcci1* in **b**, counted within their respective categories); numbers in parentheses, LSVs in each class. *Glcci1*, *Rasgrf1* and *Gna13* are labeled. **c**, $|\Delta\Psi|$ of the 168 homo KO-defined LSVs quantified in all three comparisons, in homo KO, homo ΔC and het ΔC (boxes, median and quartiles; diamonds, mean; medians 0.22, 0.11 and 0.02). Paired Wilcoxon tests: homo KO versus homo ΔC, $P = 9.7 \times 10^{-27}$; homo KO versus het ΔC, $P = 2.6 \times 10^{-29}$; homo ΔC versus het ΔC, $P = 1.3 \times 10^{-23}$. **d**, RT-PCR of the *Glcci1* intron amplicon alone in het ΔC and WT neonatal brain, relative to the 400-bp marker band (WT $n = 6$, het ΔC $n = 6$; lines, mean ± s.d.; two-sided unpaired *t*-test with Welch’s correction, $P = 0.0020$).

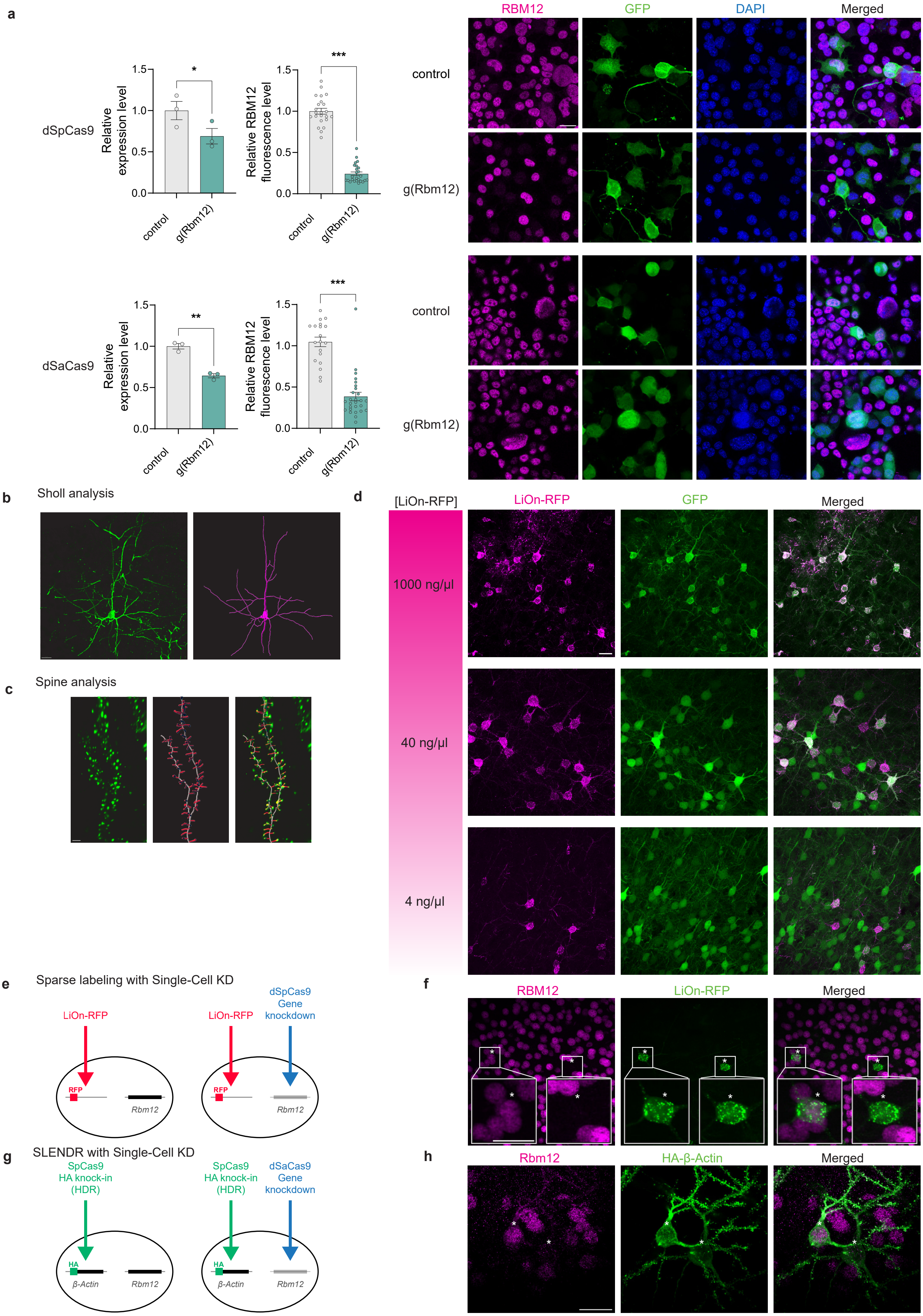

a
dSpCas9
Relative expression level
1.5
1.0
0.5
0.0
*
control
g(Rbm12)
Relative RBM12 fluorescence level
1.5
1.0
0.5
0.0
***
control
g(Rbm12)
dSaCas9
Relative expression level
1.5
1.0
0.5
0.0
**
control
g(Rbm12)
Relative RBM12 fluorescence level
1.5
1.0
0.5
0.0
***
control
g(Rbm12)
RBM12
GFP
DAPI
Merged
control
g(Rbm12)
control
g(Rbm12)
b
Sholl analysis
c
Spine analysis
d
[LiOn-RFP]
1000 ng/µl
40 ng/µl
4 ng/µl
LiOn-RFP
GFP
Merged
e
Sparse labeling with Single-Cell KD
LiOn-RFP
RFP
Rbm12
LiOn-RFP
dSpCas9 Gene knockdown
RFP
Rbm12
f
RBM12
LiOn-RFP
Merged
g
SLENDR with Single-Cell KD
SpCas9 HA knock-in (HDR)
HA
β-Actin
Rbm12
SpCas9 HA knock-in (HDR)
dSaCas9 Gene knockdown
HA
β-Actin
Rbm12
h
Rbm12
HA-β-Actin
Merged

**Supplementary Fig. 9. Validation of the sparse-labeling and CRISPRi tools used for the morphological analyses.** **a**, RBM12 knockdown by CRISPRi in N2a cells after transfection of dSpCas9-KRAB (upper) or dSaCas9-KRAB (lower) with the *Rbm12* sgRNA (g(Rbm12)) or a non-targeting *LacZ* sgRNA control (control). Left, *Rbm12* mRNA relative to the non-targeting control, measured by qPCR ($n = 3$; bars, mean ± s.e.m.; dSpCas9-KRAB, two-sided paired *t*-test, $P = 0.022$; dSaCas9-KRAB, two-sided unpaired *t*-test with Welch’s correction, $P = 0.0014$). Middle and right, RBM12 immunofluorescence per cell (middle) and representative confocal images (right; RBM12, GFP, DAPI and merged; scale bar, 20 µm) 3 d after transfection (dSpCas9-KRAB, $n = 19$ control and 27 knockdown cells; dSaCas9-KRAB, $n = 23$ and 25; two-sided unpaired *t*-test with Welch’s correction, $P < 0.0001$). **b**, Example of the three-dimensional Sholl analysis: a labeled layer II/III pyramidal neuron (left) and its traced dendritic arbor (right). Scale bar, 20 µm. **c**, Example of the spine analysis: HA-tagged endogenous β-actin in a dendritic segment (left), the reconstructed spines (middle) and merged (right). Scale bar, 2 µm. **d**, Titration of the LiOn-RFP labeling plasmid (1,000, 40 and 4 ng µl$^{-1}$) co-electroporated with a GFP plasmid in utero: LiOn-RFP (magenta), GFP (green) and merged images of the somatosensory cortex at P21–28; lower plasmid concentrations give sparser stable labeling. Scale bars, 20 µm. **e**, Schematic of transposon-based sparse neuronal labeling (LiOn-RFP) combined with single-cell CRISPRi-mediated RBM12 knockdown by in utero electroporation. **f**, RBM12 immunostaining (magenta) in LiOn-RFP-labeled neurons (green) after CRISPRi-mediated knockdown; asterisks, labeled neurons lacking RBM12 signal among non-depleted neighbors. Scale bar, 20 µm. **g**, Schematic of CRISPR-mediated HA knock-in of endogenous β-actin (SLENDR) combined with single-cell CRISPRi-mediated RBM12 knockdown by in utero electroporation. **h**, RBM12 (magenta) and HA-β-actin (green) immunostaining of a labeled neuron; asterisks, RBM12-depleted cells. Scale bar, 20 µm.

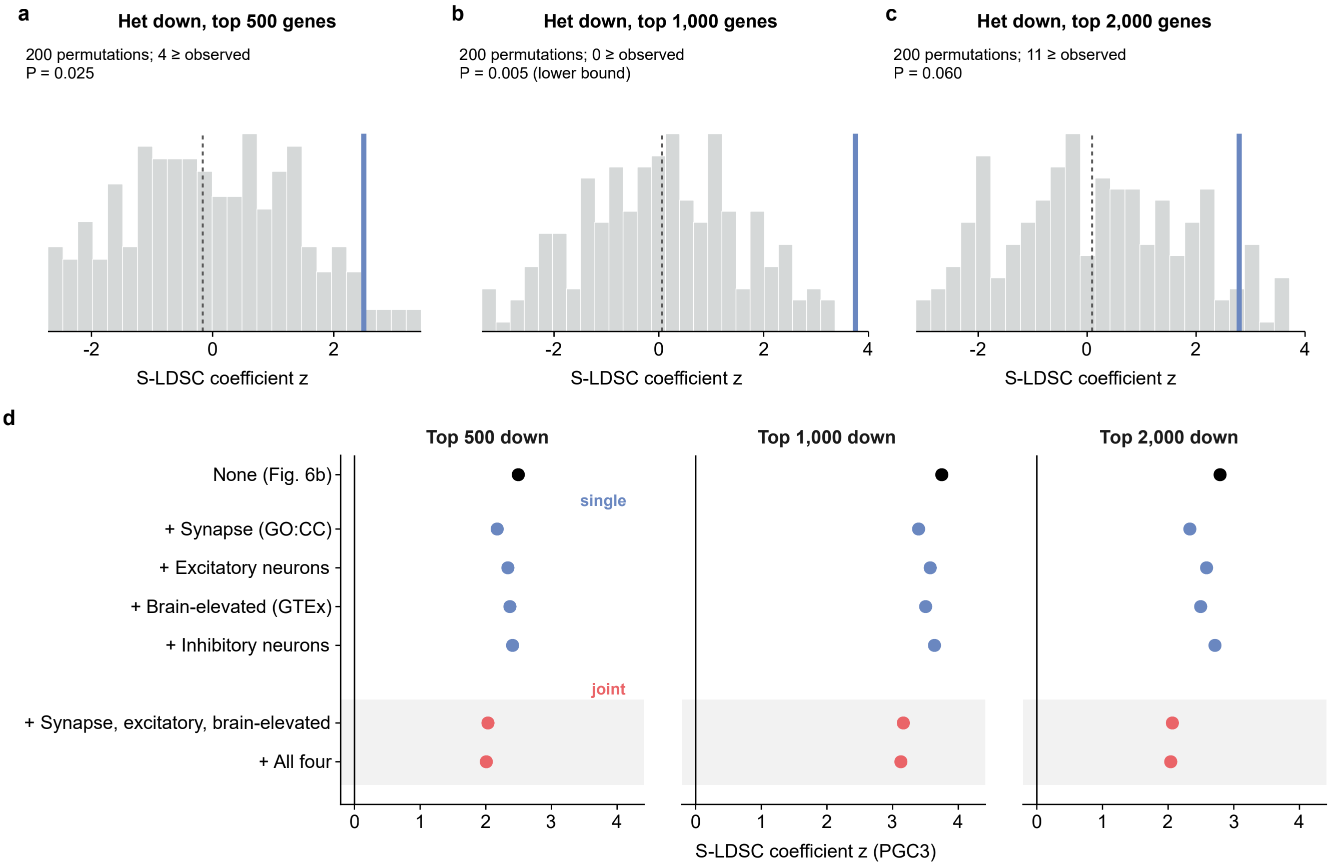

a
Het down, top 500 genes
200 permutations; 4 ≥ observed
P = 0.025
-2 0 2
S-LDSC coefficient z
b
Het down, top 1,000 genes
200 permutations; 0 ≥ observed
P = 0.005 (lower bound)
-2 0 2 4
S-LDSC coefficient z
c
Het down, top 2,000 genes
200 permutations; 11 ≥ observed
P = 0.060
-2 0 2 4
S-LDSC coefficient z
d
Top 500 down
Top 1,000 down
Top 2,000 down
None (Fig. 6b)
single
+ Synapse (GO:CC)
+ Excitatory neurons
+ Brain-elevated (GTEx)
+ Inhibitory neurons
joint
+ Synapse, excitatory, brain-elevated
+ All four
0 1 2 3 4
0 1 2 3 4
0 1 2 3 4
S-LDSC coefficient z (PGC3)

**Supplementary Fig. 10. Robustness of the S-LDSC enrichment for genes downregulated in het ΔC. a–c**, Coefficient $z$ for the 500 (**a**), 1,000 (**b**) and 2,000 (**c**) most downregulated genes (blue line) compared with 200 gene sets of the same size rebuilt after permuting genotype labels within litters and refitting the differential-expression model (grey histogram; dashed line, median). Number of permutations with $z \geq$ observed: 4, 0 and 11; empirical $P$ = 0.025, 0.005 (lower bound for 200 permutations) and 0.060. **d**, Coefficient $z$ for the same three sets with additional annotations of synaptic genes (Gene Ontology synapse), excitatory-neuron-specific genes, GTEx brain-elevated genes and inhibitory-neuron-specific genes, entered singly (blue) or jointly (red; three annotations, or all four). Black, model of Fig. 6b. Model and annotations as in Fig. 6b (Methods).

### Supplementary Data and Supplementary Tables

**Supplementary Data 1. RBM12 eCLIP in P0 brain.** Reproducible peaks and bound genes of WT and homo ΔC, intervals with differential enrichment between genotypes, sequencing and mapping statistics of all libraries, and source data for Fig. 2b, g and Supplementary Fig. 6a, b (sheet descriptions in the first sheet).

**Supplementary Data 2. RNA-seq quality control, differential gene expression, transcript expression and transcript usage in P0 brain.** Per-sample sequencing and alignment quality-control metrics for all 25 P0 brain libraries (Sample QC tab), significant differentially expressed genes (DESeq2, adjusted $P < 0.05$; homo KO, $n = 1,040$; homo ΔC, $n = 611$; het ΔC, $n = 401$), differentially expressed transcripts (catchSalmon + limma-voom, adjusted $P < 0.05$; homo KO, $n = 299$; homo ΔC, $n = 124$; het ΔC, $n = 69$), differential transcript usage events (DRIMSeq + stageR, overall FDR $< 0.05$; homo KO, 285 transcripts in 174 genes; homo ΔC, 174 transcripts in 111 genes; het ΔC, 101 transcripts in 66 genes) and the 46 genes with shared transcript-usage changes in homo KO and homo ΔC.

**Supplementary Data 3. Differential local splicing variations (MAJIQ) in P0 brain.** Local splicing variations meeting the detection criterion (posterior probability $P(|\Delta\Psi| \geq 0.10) \geq 0.90$; MAJIQ v2.5.11 joint build) in homo KO ($n = 179$ LSVs across 156 genes), homo ΔC ($n = 95$ LSVs across 81 genes) and het ΔC ($n = 20$ LSVs across 20 genes) versus WT littermates.

**Supplementary Data 4. Statistical summary of the behavioral test battery.** Complete two-way and repeated-measures ANOVA tables for all behavioral assays in Supplementary Figs. 2–4 and the MK-801 open-field session.

**Supplementary Table 1. CRISPR–Cas9 sgRNAs and donor oligonucleotides.** Guide RNAs and single-stranded oligodeoxynucleotides used for generating the *Rbm12* KO and ΔC mouse lines, HA-β-actin knock-in spine labeling and CRISPRi knockdown.

**Supplementary Table 2. PCR, RT-PCR and RT-qPCR primers.** Primer sequences used for mouse genotyping and gene-expression or splicing validation.

### Supplementary Methods

#### Behavioral tests

Procedures for the behavioral tests shown in Supplementary Figs. 2–4. Housing, the order and ages of the tests, the open field tests and the statistical analysis are described in the main Methods (Behavioral analysis).

*General health and neurological screen.* Physical characteristics, body weight and rectal temperature were recorded. Neuromuscular strength was assessed by the grip strength and wire hang tests. Forelimb grip strength was measured with a grip strength meter (O’Hara & Co.); mice were lifted by the tail to grasp a wire grid with their forelimbs and gently pulled back until they released it, and the peak force was recorded in newtons. In the wire hang test, mice were placed on a wire mesh (O’Hara & Co.) that was gently inverted, and the latency to fall was recorded with a 60-s cut-off.

*Light/dark transition test.* The test was performed as previously described.[1,2] The apparatus was a cage (21 × 42 × 25 cm) divided into two equal chambers by a partition with a door (O’Hara & Co.). One chamber had white walls and was brightly lit (390 lx), the other had black walls and was dark (2 lx); both had a white floor. Mice were placed in the dark chamber and allowed to move freely between the chambers for 10 min with the door open. Distance traveled, time spent in the light chamber, number of transitions and latency to first enter the light chamber were calculated automatically with the ImageLD software.

*Elevated plus maze test.* The test was performed as previously described.[3,4] The apparatus had two open arms (25 × 5 cm) and two closed arms of the same size with 15-cm-high transparent walls, joined by a central square (5 × 5 cm; O’Hara & Co.), with a white plastic floor elevated 55 cm above the floor; the open arms carried a 3-mm raised ledge to prevent falls, and arms of the same type faced each other. The central area was illuminated at 100 lx. Each mouse was placed in the central square facing a closed arm, and distance traveled, number of arm entries, percentage of entries into the open arms and percentage of time spent in the open arms were measured over 10 min with the ImageEP software.

*Hot plate test.* Pain sensitivity to a thermal stimulus was assessed by placing each mouse on a hot plate (55.0 ± 0.1 °C; Columbus Instruments) and recording the latency to a paw response, defined as a paw lick or a foot shake, with a 15-s cut-off.

*Social interaction test.* Social behavior in a novel environment was assessed by placing two mice of the same genotype and sex that had been housed in different cages (body-weight difference 1.6 ± 1.6 g, mean ± s.d.) together in a white plastic box (40 × 40 × 30 cm; 100 lx at the center of the floor) and allowing them to explore freely for 10 min. The number of contacts, total duration of contacts, total duration of active contacts (scored when two mice were in contact and one or both moved at a velocity of at least 10 cm $s^{-1}$), mean duration per contact and total distance traveled were measured automatically with the ImageSI software.

*Rotarod test.* Motor coordination and balance were assessed on a rotating drum 3 cm in diameter (Accelerating Rotarod; Ugo Basile) accelerating from 5 to 40 rpm over 300 s, with three trials per day on two consecutive days; the latency to fall was recorded.

*Three-chamber social approach test.* The apparatus was a rectangular three-chambered box with a lid carrying a video camera (O’Hara & Co.); each chamber was white plastic (20 × 40 × 47 cm) and the partitions were transparent acrylic with a small opening (5 × 3 cm). The test was performed as described.[5] In the habituation session, each mouse was placed in the central chamber with empty wire cages (9 cm diameter, 11 cm high, vertical bars 0.5 cm apart) in the corners of the side chambers and allowed to explore for 10 min. In the sociability session, an unfamiliar C57BL/6J male mouse that had had no prior contact with the test mice (stranger 1) was placed in one of the wire cages and the test mouse explored for 10 min. In the social novelty session, a second unfamiliar mouse (stranger 2) was placed in the previously empty cage and the test mouse explored for a further 10 min. Time spent around each cage and distance traveled were measured with the ImageCSI software.

*Acoustic startle response and prepulse inhibition test.* Startle response and prepulse inhibition were measured with a startle reflex measurement system (O’Hara & Co.) as described.[6] Mice were placed in a clear plastic cylinder and left undisturbed in a sound-attenuating chamber for 10 min. A startle stimulus of 110 or 120 dB white noise (40 ms) was then presented, and for prepulse trials a prepulse of 74 or 78 dB white noise (20 ms) was presented 100 ms before it. A session consisted of six trial types, two startle-only and four prepulse types (74–110, 78–110, 74–120 and 78–120 dB), presented in six blocks in pseudorandom order so that each type occurred once per block, with an average interval of 15 s (range 10–20 s) and 70-dB background white noise. The peak startle amplitude was recorded over 400 ms from the onset of the prepulse stimulus, and prepulse inhibition was calculated for each mouse as 100 × [1 − (amplitude in prepulse-plus-startle trials)/(amplitude in startle-only trials)].

*Porsolt forced swim test.* Depression-related behavior was assessed by placing mice in a clear plastic cylinder (20 cm high, 10 cm diameter; O’Hara & Co.) filled to a depth of 8 cm with water at approximately 21 °C for 10 min per day on two consecutive days, as previously described.[7] The percentage of immobility time was recorded automatically with the ImagePS software.

*T-maze forced alternation test.* Spatial working memory was assessed in a modified automatic T-maze (O’Hara & Co.) as described.[8] The apparatus was built of white plastic runways with 25-cm-high walls, partitioned into the stem of the T, a straight runway, the left and right arms and the connecting passageways from the arms to the stem. Mice underwent normal sessions for three days, with 10 trials per day and a 50-min cut-off per session. Each trial consisted of a forced-choice run followed by a free-choice run with a 60-s inter-trial interval: in the forced-choice run the mouse was directed into one arm and held there for 10 s, after which the passageway doors opened and it could return to the start compartment, and the free-choice run began 3 s after the mouse entered the start compartment. Following the three days of normal sessions, mice underwent five days of delay sessions, in which the delay before the free-choice run was set to 3, 10, 30, or 60 s (across the five days, up to 20 trials for the 3-s delay and 10 trials each for the 10-, 30-, and 60-s delays). Entry into the arm opposite the one visited in the forced-choice run was scored as a correct response, and the percentage of correct responses for each delay was calculated as 100 × (number of correct responses / number of trials). Data were acquired and analyzed automatically with the ImageTM software.

*Barnes maze test.* Spatial reference memory was assessed in a Barnes circular maze[9]: a white circular surface 1.0 m in diameter with 12 holes equally spaced around the perimeter (O’Hara & Co.), elevated 75 cm above the floor, with a black Plexiglas escape box (17 × 13 × 7 cm) under one hole (the target). In the acquisition session, two trials per day were given for eight days. Each mouse was placed in the center of the maze and allowed to explore; a mouse that had not entered the escape box within 5 min was gently guided to it, and remained in it for 30 s before returning to its holding cage. The target location was constant for a given mouse and randomized across mice, and the maze was rotated daily with the target held in the same spatial position relative to distal visual cues, to prevent bias from olfactory or proximal cues. Latency to first reach the target hole, number of errors, distance traveled to the target hole and number of omissions (a visit to the target hole without entry) were recorded automatically with the ImageBM software. Probe trials without the escape box were performed one day and 28 days after the last acquisition session, and the time spent around each hole was measured.

*Tail suspension test.* Depression-related behavior was assessed by suspending mice 30 cm above the floor in a visually isolated area with adhesive tape placed approximately 1 cm from the tip of the tail, as previously described[10]; immobility time was recorded for 10 min with the ImageTS software.

*Contextual and cued fear conditioning test.* Fear memory was assessed with an automated video analysis system as described.[11] Mice were placed in a conditioning chamber (26 × 34 × 29 cm) and allowed to explore freely for 2 min, after which an auditory cue (55-dB white noise) was presented for 30 s as the conditioned stimulus, with a mild footshock (0.3 mA, 2 s) during its last 2 s as the unconditioned stimulus; two further pairings were given at 120-s intervals. One day and 28 days after conditioning, a context test was performed in the conditioning chamber for 5 min, and a cued test in an altered context, a triangular box (35 × 35 × 40 cm) of opaque white plastic in a different sound-attenuated room, was performed more than 2 h later, with no cue during the first 3 min and the cue present during the last 3 min. Video images were recorded at one frame per second and freezing time and distance traveled were measured automatically with the ImageFZ software. Images were also recorded at four frames per second from 2 s before to 2 s after the 2-s footshock, and the distance traveled was taken as an index of footshock sensitivity.

*Home cage social interaction test.* Social behavior and activity under familiar conditions were monitored in a home cage for seven days. The monitoring system consisted of a home cage with paper chips as bedding and a cage top carrying an infrared video camera (interior dimensions 25 × 15 × 23.5 cm). Two mice of the same genotype and sex that had been housed in separate cages were housed together in the cage (31 pairs; body-weight difference 3.2 ± 3.1 g, mean ± s.d.). Video images acquired at one frame per second were analyzed with the ImageHA software by counting the number of particles (animals) detected in each frame, one particle indicating contact between the two mice and two particles indicating no contact, and activity was quantified as the number of pixels that changed between consecutive images. The mean number of animals and the total activity level were calculated for each 1-h bin over the week.

*Image analysis.* The image analysis software (ImageLD, ImageEP, ImageSI, ImageCSI, ImagePS, ImageTS, ImageTM, ImageBM, ImageFZ and ImageHA) is based on the public-domain ImageJ software and was modified by Tsuyoshi Miyakawa; ImageLD, ImageEP, ImageTM and ImageFZ can be downloaded from the Mouse Phenotype Database (http://www.mouse-phenotype.org/).
